# The whole-archive footprint of Arabidopsis latent virus 1

**DOI:** 10.64898/2026.12.20.775683

**Authors:** Humberto Debat, Nicolas Bejerman

## Abstract

Arabidopsis latent virus 1 (ArLV1), a bipartite comovirus described in 2023, was shown to be a common and largely symptomless inhabitant of Arabidopsis thaliana research collections. That first survey was necessarily limited to a curated set of transcriptomes. Here we ask how far the virus extends across all public sequence data by querying the assembled Sequence Read Archive with the k-mer search engine Logan, using the complete ArLV1 genome partitioned into overlapping blocks. Across the 2023 archive snapshot we detected the reference strain in 3,163 runs by a conservative both-segments criterion, recovering 32 of the 34 mapping-confirmed positives reported in the original study (94%), and all 34 when single-segment tiers are included. Detection corresponds to 2.60% of all public A. thaliana RNA-seq libraries (95% CI 2.50-2.70), and a single project supplies close to half of all positives, so every estimate is reported at the biosample and BioProject level. A second, ∼25%-divergent lineage (∼75% nucleotide identity) occupies an essentially disjoint set of libraries confined to bee-associated samples, illustrating that a single reference query saturates only the low-divergence clade structure. Detection shows no significant association with sequencing platform or read layout once BioProject clustering is accounted for; sequencing depth was not a term in that model, and differs only marginally between positives and negatives in unadjusted comparisons. Poly-A–selected libraries show a modestly lower detection rate than unspecified-cDNA or random-primed libraries, directionally consistent with viral genomic RNA competing poorly against host messenger RNA. The virus shows a coherent aerial-vegetative tropism, enriched in leaf, rosette and shoot-apex tissue during vegetative growth and effectively absent from flower, pollen and seed libraries, a distribution that may bear on its imperfect seed transmission. Its footprint tracks accession seed-stock lineages rather than host genotype, and by true collection origin infected accessions span the native Eurasian range, in contrast to a European bias introduced by submitter metadata. Finally, a confound-controlled differential-expression meta-analysis across nine independent studies finds no reproducible effect of ArLV1 on the host transcriptome under the conditions sampled. Transcriptomic quiescence is not biological inertness: the original description reported reduced chlorophyll content and improved drought tolerance, and a recent preprint reports that ArLV1 modulates the accumulation and disease severity of acute viruses in coinfection. ArLV1 is therefore common in Arabidopsis datasets, seed-borne, restricted to aerial vegetative tissue, and without a detectable effect on the host transcriptome. On this basis we suggest that viral status be screened once per seed stock and reported with deposited libraries, that archive-scale searches validate their call against confirmed material, collapse pseudoreplication, separate submitter from sample origin, and calibrate contamination against biologically impossible hosts before any host range is inferred.

## 1. Introduction

Most of the plant virosphere remains undescribed, and public sequence data have become the main substrate for exploring it. High-throughput sequencing has displaced symptom-led surveys as the dominant route to new plant viruses, and it has repeatedly shown described viruses to be more widespread, and the surrounding diversity larger, than the disease records that first defined them [1,2,3]. The archives generated by this work have themselves become a resource for discovery, because a virus deposited incidentally in one laboratory’s dataset can be recovered later by searching across all the others.

Disease is a poor guide to this diversity. Viruses are common in wild plant populations yet usually cause no symptoms, and the relationships they form with their hosts span antagonism, commensal persistence and mutualism [4,5]. Many plant viruses are accordingly persistent, often seed-borne passengers which produce no phenotype and are detected only when the host is sequenced. Surveys cued to symptoms miss such viruses, and their reads are readily overlooked even when present in data generated for an unrelated purpose.

Arabidopsis latent virus 1 (ArLV1) is one such virus. Verhoeven et al. [6] described it as a bipartite comovirus (Secoviridae) that is common, seed-transmitted and essentially symptomless across Arabidopsis thaliana research collections, detectable in curated transcriptomes but with only subtle physiological effects on the host, a reduction in chlorophyll content and improved drought tolerance, and no visible disease symptoms. A. thaliana is the most intensively sequenced plant, with hundreds of thousands of public RNA-seq libraries produced by hundreds of laboratories, which makes its archive an unusually complete record in which to ask how far such a virus extends and whether it has gone unnoticed in data gathered to answer other questions.

Addressing that at the scale of the whole archive calls for a search independent of the original study’s sampling. Assembly-based k-mer indexes of the entire Sequence Read Archive now make this practical: Serratus and Logan index petabases of public reads and return, for a given query, the libraries that contain it, without reference to host annotation or assay type [7,8]. The method carries specific interpretive hazards.

Detection depends on viral titre and on library chemistry, a reference query resolves only sequences above a definable identity floor, and search at this scale inherits contamination at the same scale, including index swapping between multiplexed libraries, so a sequence appearing against a metadata field does not by itself establish a host [9].

Comoviruses were long held to be dicot-restricted, but one has recently been recovered as abundant genomic RNA from maize, a monocot [10], so host-range priors for the genus are no longer settled. And a prevalent latent virus in the principal plant model carries a practical risk: should ArLV1 perturb the host transcriptome, an unrecorded infection in a share of functional-genomics datasets would distort their interpretation. We therefore (i) quantify the whole-archive footprint of the ArLV1 reference strain with an empirically validated positive-call criterion; (ii) characterise its host, tissue, developmental, geographic and technical distribution with explicit pseudoreplication control; (iii) test whether archive metadata can identify novel hosts, given the contamination floor; and (iv) determine whether the virus perturbs the host transcriptome.

## 2. Results

### 2.1 A block-based search of the whole archive and its detection-identity floor

Logan indexes the assembled unitigs of the public Sequence Read Archive and answers sequence queries by exact 31-mer containment, reporting for each library the fraction of query k-mers found (kmer_coverage) and a derived average nucleotide identity [8]. We confirmed on our own results that the reported identity is a deterministic transform of coverage, ANI = kmer_coverage^(1/31) (maximum absolute deviation 5×10^-5 across 17,060 block hits), so coverage is the single informative quantity and identity is redundant. Because a 31-mer matches only when all 31 positions are identical, the expected coverage at nucleotide identity p is approximately p^31; the default reporting threshold of 0.25 therefore corresponds to an effective detection-identity floor of 0.25^(1/31) = 95.63%. Detection additionally requires that the virus was assembled, i.e. present above a minimal abundance, making every hit a titre-gated event.

To cover the complete genome while respecting Logan’s query-length limit, we partitioned the ArLV1 reference (RNA1, MH899120.1, 5,953 nt; RNA2, MH899121.1, 3,600 nt) into six overlapping blocks (three per segment) and searched each independently. The six searches returned 2,204–3,363 libraries each, which consolidated to 3,719 distinct runs carrying at least one block hit. We graded these into a confidence ladder by segment coverage: 2,665 runs with two or more blocks on each segment (tier A1), 498 with at least one block on each segment (A2), 260 with the RNA2 coat block only, 65 with other RNA2-only support, and 231 with RNA1-only support. Coverage declined monotonically across the ladder (median coverage on the detected segment 0.93 in A1, ∼0.40 in A2, ∼0.30 in the single-segment tiers), the signature expected if the weaker tiers are low-titre true positives with fragmentary assembly rather than a distinct class of artefacts. We adopted the both-segments criterion (A1 + A2, n = 3,163) as the primary positive set, matching the full-genome logic of Verhoeven et al. [6] and directly comparable to it.

The criterion is concordant with the original study’s calls. All 34 accessions called ArLV1-positive by read mapping in the original study (their Table S1, which lists Sequence Read Archive datasets, not RT-qPCR-tested plant material) were recovered by our search, 32 of them at the strongest tier and the remaining two in the RNA1-only tier. This is a concordance check between two in-silico detection methods, k-mer containment and read mapping, applied to the same public libraries, rather than validation against orthogonally confirmed material; the recall figure is therefore an upper bound and is to that extent circular, since the comparator was itself defined by detecting the same reference genome in the same data. The both-segments criterion therefore recovered 32 of the 34 (94%) mapping-based calls, and the remaining two were recovered by the single-segment tiers. All 34 belong to a single BioProject (PRJNA319904, the 1001 Genomes collection), confirming that the diversity underpinning the original description resides within one resource and within one identity island (Section 2.2).

### 2.2 Two divergent lineages occupy essentially disjoint archives

A BLAST survey of the query indicated a second, ∼25%-divergent lineage (∼75% nucleotide identity) labelled ArLV1 (RefSeq NC_078590.1 and related isolates), well below the search’s 95.63% detection floor. Under the p^31 model a 75%-identical lineage yields expected coverage ∼1×10^-4, i.e. it is invisible to the reference query; the nearest non-ArLV1 neighbours (an Apis-associated comovirus at ∼85% and a Zymoseptoria comovirus at ∼75%) lie similarly below the floor, so the reference search is specific for ArLV1 while blind to divergent relatives. We tested this directly by cutting the divergent strain into orthologous blocks and repeating the search: it returned only 12 libraries, all full-genome, all from a single BioProject (PRJNA687318), and all annotated to bees (Apis mellifera and Andrena spp.), with zero overlap with the 3,719 reference-strain runs. The reference query thus saturates the low-divergence clade structure captured in the original description but does not, and cannot, report a genuinely divergent lineage, which instead requires its own query. Subsequent sections concern the reference strain.

### 2.3 Prevalence across the archive and its concentration

The Logan web index corresponds to the 2023 SRA snapshot, so the appropriate denominator is A. thaliana RNA-seq libraries public by that date, of which the European Nucleotide Archive lists 101,127. Restricting the primary positive set to A. thaliana RNA-seq gives 2,625 positive libraries, a whole-archive detection prevalence of 2.60% (95% Wilson confidence interval 2.50–2.70), distributed across 1,468 distinct biosamples (biosample-level prevalence 2.26%) and 105 of 3,435 BioProjects (Table 1). This is a detection-prevalence floor rather than an infection rate: detection is titre-gated, and the denominator is all public transcriptomes rather than the infection-enriched curated set of Verhoeven et al. [6], so the value is expectedly lower than their 8.45% and measures a different quantity.

**Table 1.** Detection and prevalence of ArLV1 across the public archive.

| Quantity | Value |
|---|---|
| *A. thaliana* RNA-seq libraries in the 2023 snapshot (denominator) | 101,127 |
| Runs with at least one block hit | 3,719 |
| Primary positives, both-segments criterion (A1 + A2) | 3,163 runs |
| Positive *A. thaliana* RNA-seq libraries | 2,625 (2.60%; 95% CI 2.50–2.70) |
| Distinct positive biosamples | 1,468 (2.26%) |
| Positive BioProjects | 105 of 3,435 |
| Concordance with original study’s mapping-based calls | 32 / 34 by the primary both-segments criterion (94%); 34 / 34 including single-segment tiers |
| Divergent lineage (~75% nucleotide identity) | 12 libraries, 1 BioProject (bee-associated), disjoint |

Detection is highly clumped. The positive libraries collapse to far fewer independent units, and a single project (PRJNA319904) contributes close to half of them (47% of A. thaliana RNA-seq positives; 40% of the full both-segments set), with the ten largest projects accounting for 69% (Figure 1). By release year, apparent prevalence is dominated by project composition rather than time: the peak in 2016 coincides with the 1001 Genomes release and does not represent an epidemiological trend. For these reasons all downstream estimates are computed at the biosample or BioProject level, or with BioProject modelled as a random effect.

**Figure 1.**
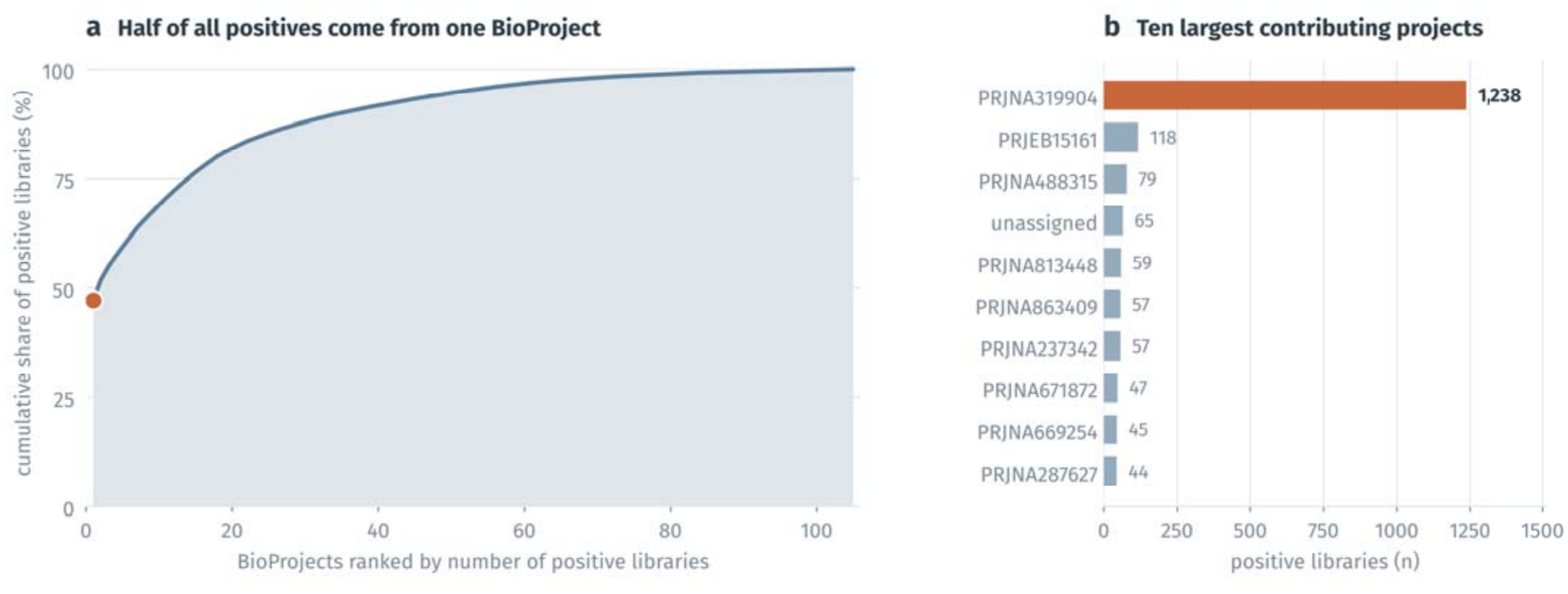
Whole-archive footprint of ArLV1 and its concentration. Cumulative share of all positive A. thaliana RNA-seq libraries across BioProjects ranked by number of positives. A single project (1001 Genomes, PRJNA319904) supplies close to half of all positives and the ten largest projects supply about 69%, motivating biosample- and BioProject-level analysis throughout.

### 2.4 Detection is titre-gated and largely independent of platform and chemistry

To identify what distinguishes positive from negative libraries we labelled the entire snapshot population (101,127 runs; 2,625 positive) and fitted a logistic model with BioProject-clustered robust standard errors (3,435 clusters) (Table 2). Sequencing platform and read layout showed no significant association with detection once clustering was applied; with only 105 of 3,435 clusters containing any positive, these are underpowered nulls rather than demonstrations of independence, and cluster-robust standard errors correct inference for within-project correlation without adjusting point estimates for between-project confounding. Sequencing depth was not included in this model. In unadjusted comparisons depth differs significantly between positives and negatives (Mann-Whitney p = 5.5 x 10^-6^ for read count and 6.0 x 10^-11^ for base count) but the effect is negligible in magnitude (rank-biserial 0.052 and 0.075; median 8.78 against 9.45 million reads) and is not adjusted for BioProject clustering. Release year carried a modest negative coefficient (odds ratio 0.79 per year, p = 0.0015), consistent with the composition effect noted above rather than a biological trend.

**Table 2.** Predictors of detection. BioProject-clustered logistic regression of library positivity across the full snapshot population (101,127 runs; 2,625 positive; 3,435 clusters).

| Term | Odds ratio | 95% CI | p |
|---|---|---|---|
| Chemistry: unspecified-cDNA vs poly-A | 2.22 | 0.79–6.25 | 0.13 |
| Chemistry: random-primed vs poly-A | 2.53 | 0.70–9.17 | 0.16 |
| Chemistry: rRNA depletion vs poly-A | 0.25 | 0.03–2.21 | 0.21 |
| Chemistry: targeted (PCR) vs poly-A | 0.11 | 0.01–1.01 | 0.051 |
| Chemistry: other/unspecified vs poly-A | 2.20 | 0.42–11.5 | 0.35 |
| Platform OTHER vs ILLUMINA | 1.18 | 0.34–4.04 | 0.80 |
| Layout SINGLE vs PAIRED | 1.26 | 0.51–3.14 | 0.62 |
| Release year (per year) | 0.79 | 0.68–0.91 | 0.0015 |

Library chemistry showed only a weak, non-robust association once the raw metadata were corrected. The SRA library-selection field splits a single preparation strategy across several codes, so we aggregated it by actual strategy before testing. On the aggregated coding, poly-A selection (oligo-dT and poly-A capture; 20,451 libraries, 21 projects) had the lowest marginal detection rate at 0.93% (0.36-fold baseline); unspecified-cDNA libraries, the workhorse category, 60,089 libraries across 60 projects, detected at 3.34% (1.29-fold), and random-primed libraries at 2.67% (1.03-fold) (Figure 2). In the BioProject-clustered multivariable model no chemistry contrast reached significance (random-primed versus poly-A odds ratio 2.53, 95% CI 0.70–9.17; unspecified-cDNA versus poly-A 2.22, 95% CI 0.79–6.25), and release year remained the only robust covariate (odds ratio 0.79 per year, p = 0.0015). The apparent random-primed advantage traced to one small subset: RANDOM PCR libraries (847 libraries, 5 projects) detected at 17.6%, but pooled with the larger RANDOM group (8,870 libraries, 12 projects, 1.3%) the effect disappeared. We therefore do not report a quantitative chemistry effect; the direction, poly-A capture recovering the polyadenylated viral RNA less readily than total or non-selective protocols, is consistent with viral RNA competing against the host messenger-RNA pool, but the archive data do not support a strong claim. Consistent with genuine, abundant infection rather than a capture artefact, the two genome segments were recovered symmetrically among full-genome positives (median RNA2:RNA1 maximum-coverage ratio 1.00), and the virus was detected across poly-A-selected, random-primed and total-RNA libraries alike.

**Figure 2.**
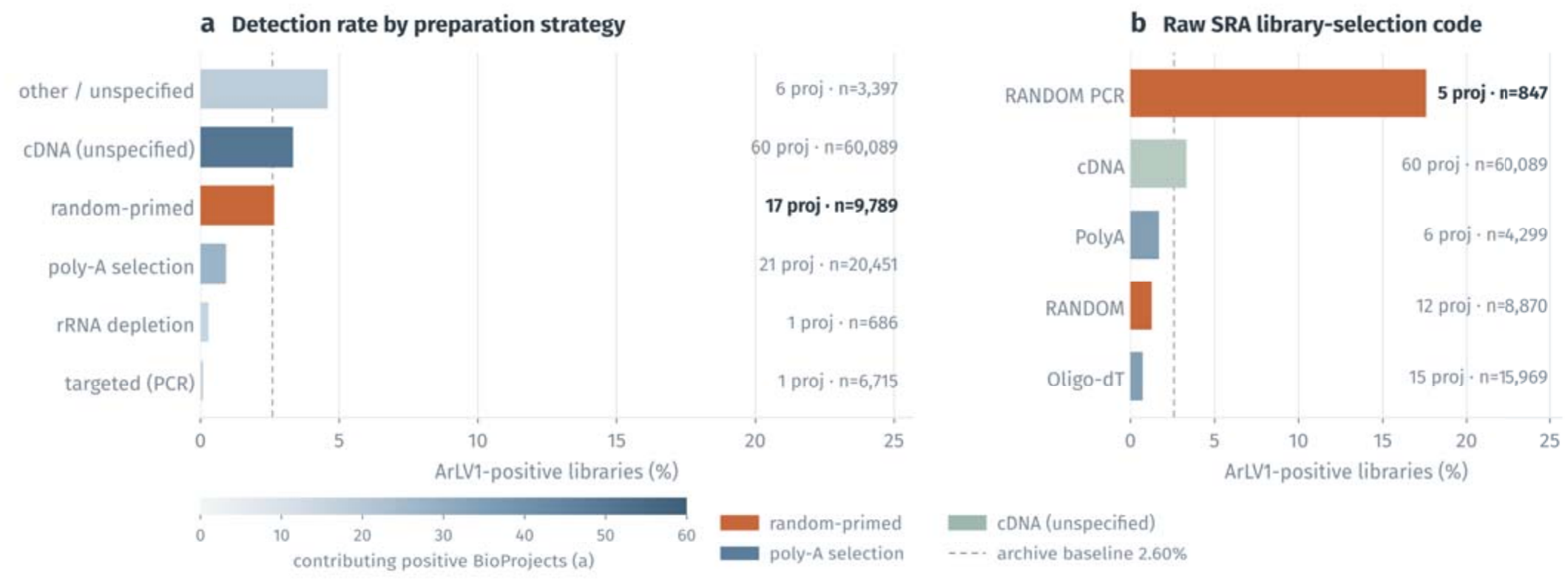
Library chemistry has only a weak, non-robust association with detection. (Left) ArLV1-positive rate by preparation strategy after aggregating the raw SRA library-selection codes; the dashed line is the 2.60% archive baseline and labels give the number of contributing positive BioProjects and the library count. Poly-A selection detects at the lowest rate (0.93%), but the most robust category is unspecified cDNA (60 projects). (Right) The raw codes within the random-primed and poly-A groups: the apparent random-primed advantage comes entirely from the small RANDOM PCR subset (847 libraries, 5 projects, 17.6%), which vanishes when pooled with the 12-project RANDOM group (1.3%). In the BioProject-clustered model no chemistry contrast is significant (Table 2).

### 2.5 Aerial-vegetative tissue and developmental distribution

Mapping detection onto controlled-vocabulary tissue and developmental-stage terms, at the biosample level and with per-term BioProject counts to expose single-project artefacts, revealed a coherent tropism (Figure 3; Figure S1). Detection was enriched in leaf and rosette tissue (4.16% positive, 1.84-fold over baseline, 38 BioProjects) and most strongly in shoot apex and meristem (7.04%, 3.1-fold, 6 projects), and it was depleted in root and seedling tissue. It was effectively absent from reproductive and storage tissue: seed and silique were strongly depleted (0.16-fold), and no positive library was recorded among 1,868 flower or inflorescence biosamples or 239 pollen biosamples. Developmentally, detection was enriched at the vegetative or rosette stage (5.6-fold, 12 projects) and depleted at seed, germination and flowering stages.

**Figure 3.**
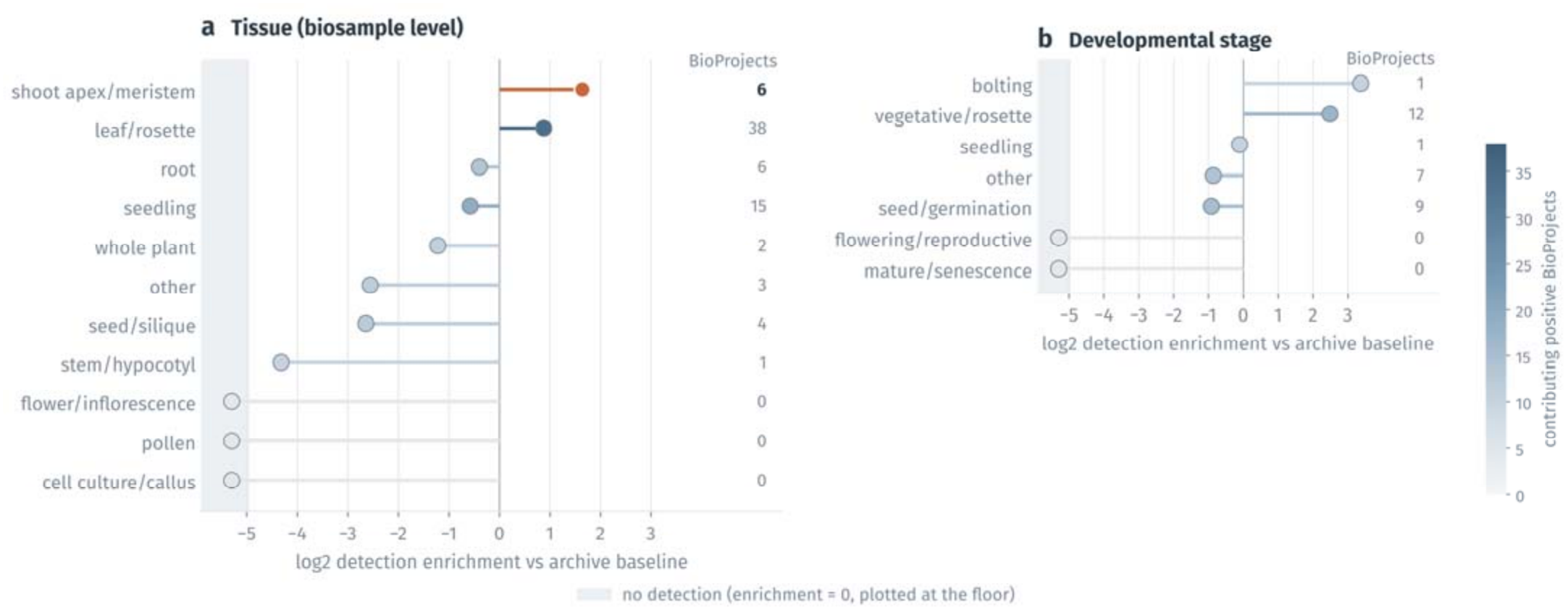
Aerial-vegetative tissue and developmental tropism. Log2 detection enrichment relative to baseline for controlled-vocabulary tissue (left) and developmental stage (right), at the biosample level; points are coloured by the number of contributing positive BioProjects and categories with no detection are marked at the floor. ArLV1 is enriched in leaf, rosette and shoot-apex tissue during vegetative growth and effectively absent from flower, pollen and seed.

Detection in a given tissue reflects both true tropism and library composition, but the multi-project robustness of the leaf, shoot-apex and vegetative signals, and the complete absence from reproductive tissue, are difficult to attribute to sampling alone. The near-absence from flower, pollen and seed is notable given that ArLV1 is seed-transmitted with only partial efficiency [6]: limited invasion of reproductive and gametic tissue offers a candidate explanation for that imperfect vertical transmission.

### 2.6 A seed-stock lineage marker rather than a genotype association

Because ArLV1 is seed-transmitted, its presence is expected to track the seed-stock lineage of an accession rather than the host genotype. The accession-level data support this (Figure 4). The reference accession Col-0 accounted for the most positive libraries (449) yet at a low rate (∼1.7%), indicating that most Col-0 stocks are uninfected while some laboratory stocks carry the virus. In contrast, several wild accessions were positive in a large majority of their libraries, for example lp2-6 (8 of 8), mr-0 (17 of 22), all1-3 (9 of 12) and pent-1 (10 of 15), irrespective of how many times they had been sequenced. The accessions all1-3, pent-1 and ep-0, which are the source stocks of the ArLV1_A isolate in Verhoeven et al. [6], were independently recovered here as high-positive-fraction accessions, validating the interpretation that the virus marks specific infected seed lineages.

**Figure 4.**
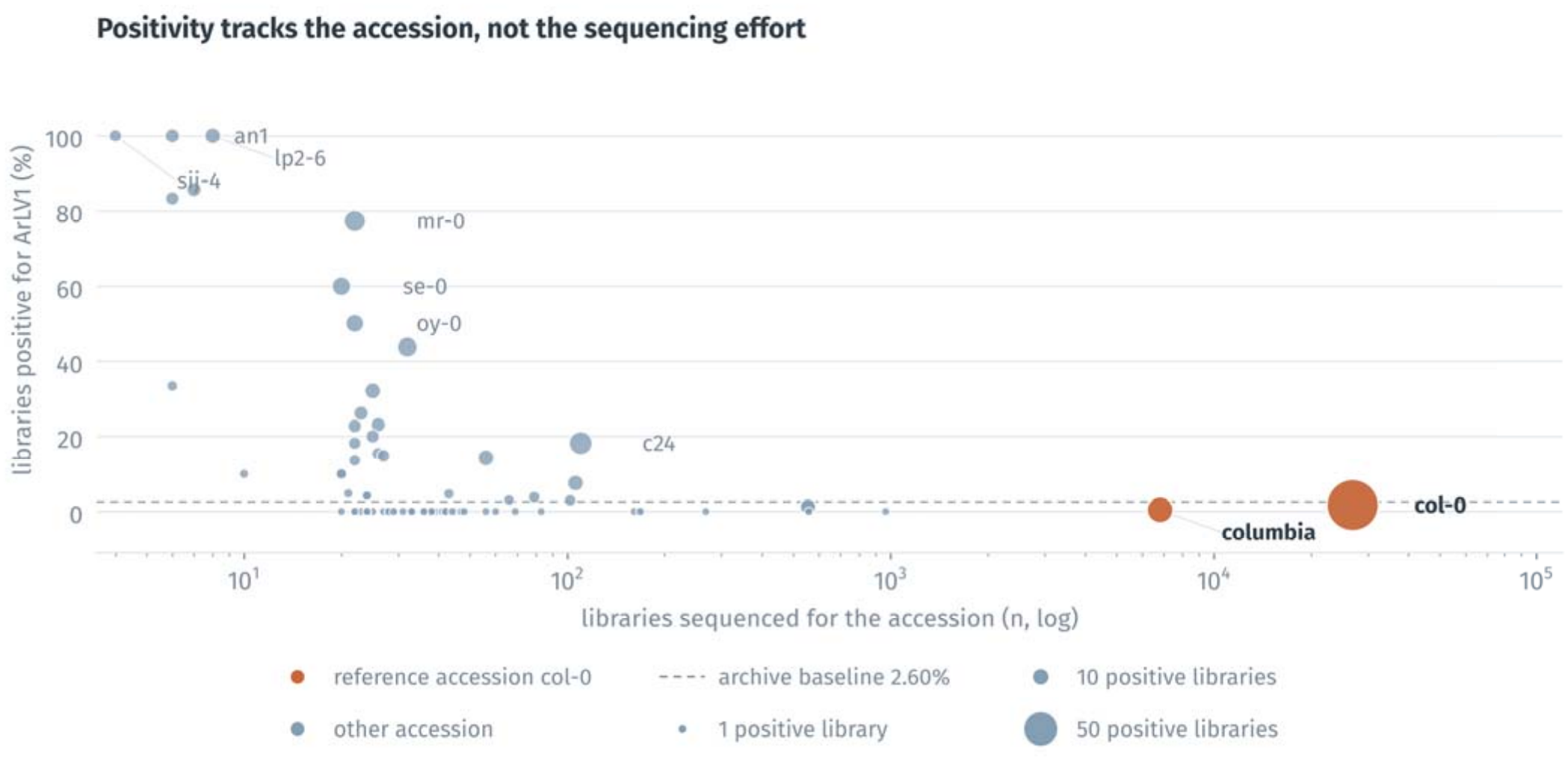
ArLV1 is a seed-stock lineage marker, not a genotype association. For each accession, percentage of its sequenced libraries positive versus the number of libraries sequenced (log scale); point size is the number of positive libraries. The reference accession Col-0 is ubiquitous but mostly clean, whereas several wild accessions are near-uniformly positive; the source stocks of the original ArLV1_A isolate (red) are recovered among them. The dotted line is the 2.60% archive baseline; Col-0 contributes 449 positives among 26,862 libraries (1.7%).

### 2.7 Biogeography depends on submitter or accession origin

Detection by country of record showed an apparent European concentration, robust across multiple projects in the Netherlands and Germany and high but single-project in Switzerland, Denmark, the United Kingdom and Czechia, with near-absence in the large United States, Chinese, Japanese and French datasets (Figure 5a). This pattern, however, conflates where a sample was sequenced with where the accession originates. Linking positive accessions to their wild collection sites through the 1001 Genomes coordinate table [11] gave a very different picture: the 52 wild accessions that could be mapped originate from 21 countries spanning the native Eurasian range, from Iberia and the British Isles through central and northern Europe to Russia and central Asia, with additional introductions (Figure 5b). The European bias of the submitter map is therefore largely a laboratory and submission artefact; by true origin, infected seed lineages are distributed across the species range. Precise biogeographic inference is nonetheless limited by sparse coordinates and by the submitter-versus-origin distinction, which the accession-linkage only partially resolves.

**Figure 5.**
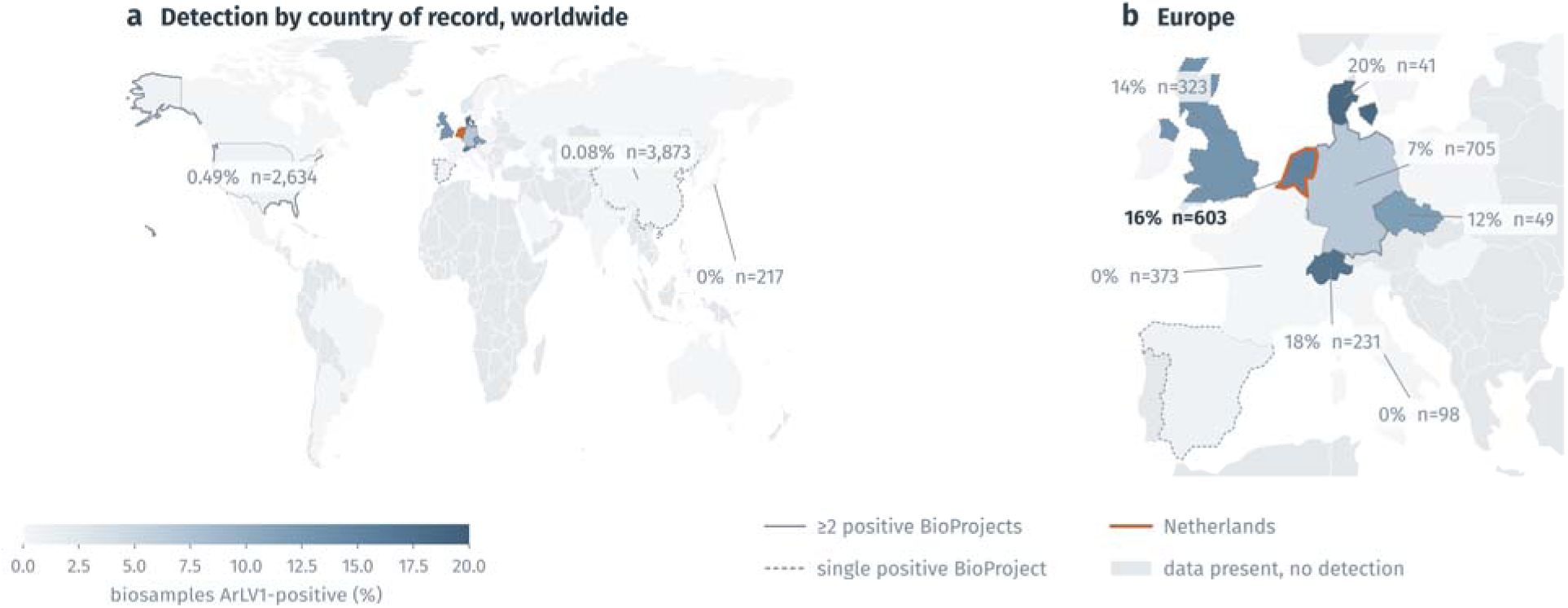
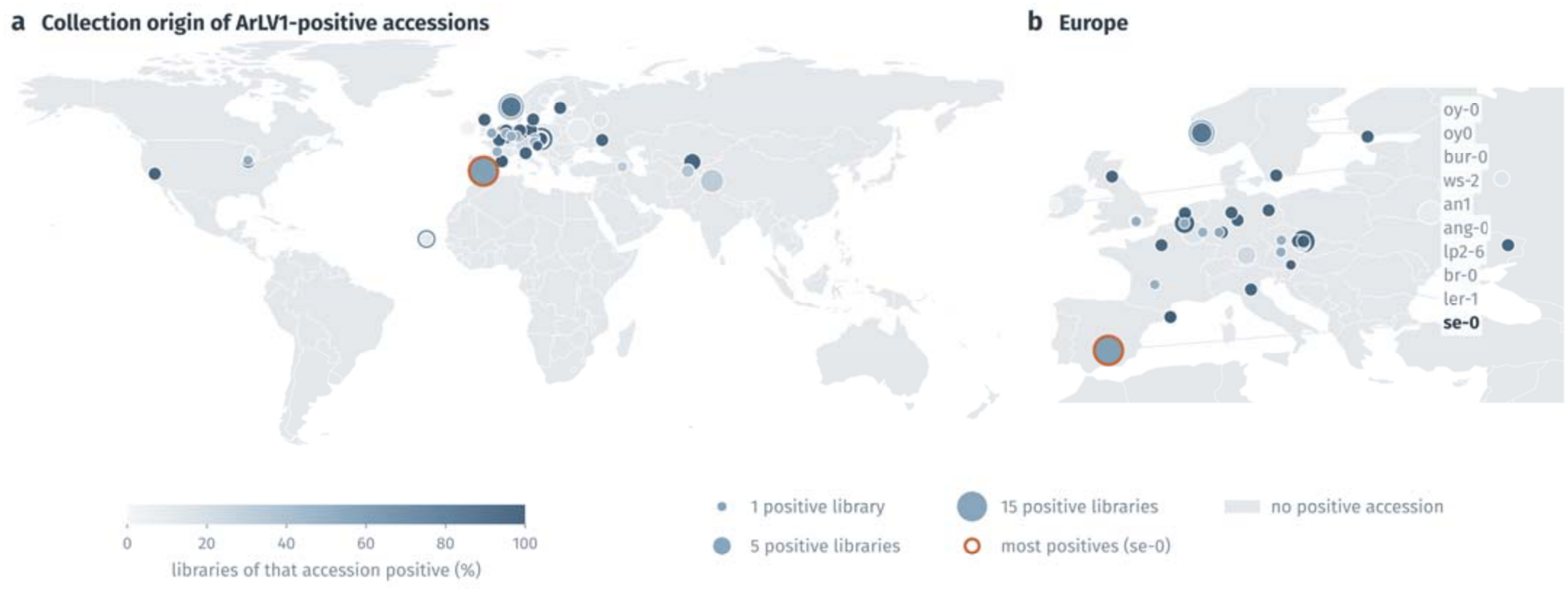
Biogeography depends on submitter versus accession origin. (a) Detection by country of record (submitter/sample country): an apparent European concentration, with solid outlines marking countries robust across two or more BioProjects and dashed outlines single-project countries. (b) The same positives mapped by the wild collection origin of their accessions (1001 Genomes coordinates): infected lineages span the native Eurasian range, showing the European bias in (a) to be a laboratory and submission artefact.

### 2.8 Host range cannot be inferred from metadata alone

Whole-archive search returns hits in many non-Arabidopsis libraries, raising the possibility of novel hosts, a claim that would be new to the literature and therefore requires stringent control. Comoviruses are plant-infecting, so hits in animals, bacteria and environmental samples are biologically not plausible and provide an internal contamination baseline. That baseline is substantial: among both-segments positives, 174 runs across 62 BioProjects fell in low probability hosts (including Escherichia coli, mouse, a primate and marine metagenomes), and their ArLV1 coverage was not low, reaching full genome in a substantial fraction. High coverage therefore does not establish a host, because full genomes appear in impossible libraries; and multi-project independence does not either, because the contamination process itself spans dozens of projects. The recent demonstration of a comovirus in maize [10] removes the dicot-only prior, so we reclassified monocot hits from impossible to low-prior candidates rather than excluding them; the contamination baseline was accordingly restricted to animals, bacteria and environmental samples, for which the host-biology prior remains firm. Among biologically plausible dicot candidates, Solanum lycopersicum ranked highest (multiple independent tomato-only projects without Arabidopsis co-sequencing), and the Solanaceae are defensible on prior grounds since Nicotiana benthamiana is an experimentally confirmed host; but even the tomato coverage lies within the contamination envelope, and the most phylogenetically plausible candidates (Arabis, Capsella, Eutrema) are confounded by co-sequencing with Arabidopsis in comparative projects. We therefore report a prioritised candidate list requiring read-level verification, and no confirmed novel host. A further structural point reinforces caution: a genuine host jump would likely involve a divergent virus lineage, which by the detection-floor argument (Section 2.2) would be invisible to the reference query, so the reference-identical hits scattered across unrelated facilities are most consistent with contamination.

### 2.9 Viral titre can be bounded but not measured

Logan provides no read-depth or abundance field for the query; the location-coverage columns encode geolocation metadata, not viral depth. The only virus-specific quantity, kmer_coverage, is a breadth measure that saturates once the genome assembles fully, so it cannot reproduce the read-fraction titre range (0.01–90%) reported by mapping in Verhoeven et al. [6]. Within these limits, 61% of positive libraries recovered a near-complete genome (breadth >=0.8) and 15% were fragmentary, and breadth was similar across tissues (median 0.83–1.00), consistent with systemic infection reaching assemblable titre wherever sampled (Figure 6). Quantitative titre and its correlates require read-level analysis.

**Figure 6.**
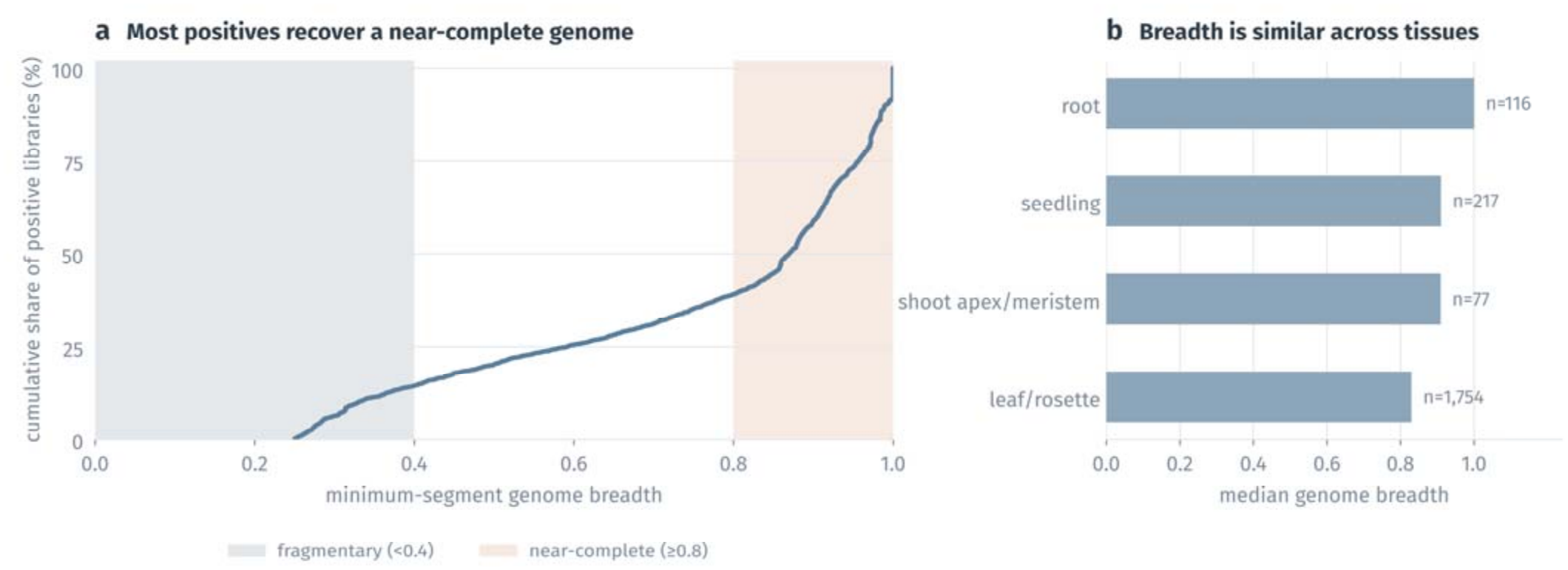
Viral titre can be bounded but not measured. Cumulative distribution of genome-recovery breadth among positive libraries (left) and median breadth by tissue (right). Breadth is a saturating proxy for titre; 61% of positives recover a near-complete genome and breadth is similar across tissues, consistent with systemic infection. 61% of positive libraries recover a near-complete genome (breadth >= 0.8) and 15% are fragmentary (< 0.4).

### 2.10 ArLV1 does not reproducibly alter the host transcriptome

Finally we asked whether the virus, though phenotypically latent, perturbs host gene expression, using the transcriptomes that generated the positive libraries. Because viral status is confounded with accession across the archive, we restricted analysis to within-genotype contrasts inside individual BioProjects, obtaining precomputed gene-level counts from DEE2 [12] and fitting DESeq2 models [13,14] with genotype and condition as blocking factors. Confound-aware design selection dropped projects in which viral status tracked genotype or treatment structure, and a per-study quality filter excluded one project in which 80% of the transcriptome was differentially expressed, a global batch split rather than a virus effect. In a fully matched pilot (two genotypes, two conditions, nine positive and nine negative libraries) no gene was significant for viral status, while the same samples yielded 5,669 genes for the genotype contrast, confirming that the design has power to detect a transcriptome-wide effect of comparable size (Figure S2).

Extending to a random-effects meta-analysis across nine confound-controlled studies (22,411 genes tested in at least five studies) yielded only two genes at a meta false-discovery rate below 0.05 (Figure 7). One (ATCG00065) is chloroplast-encoded and direction-inconsistent across studies; the other (AT2G46110, KPHMT1) is a small, concordant decrease (∼0.23 log2 fold change) but encodes a chloroplast-localised pantothenate-biosynthesis enzyme with no mechanistic link to virus infection. That both surviving genes are chloroplast-associated may indicate residual organellar-abundance variation rather than an antiviral programme, so neither constitutes a credible virus-response gene. Across many laboratories and conditions, therefore, ArLV1 presence leaves no reproducible transcriptomic footprint. This molecular latency complements the absence of visible disease symptoms reported by Verhoeven et al. [6], who nonetheless recorded reduced chlorophyll content and improved drought tolerance. It reframes the virus’s practical significance as a silent, prevalent confounder of functional-genomics data rather than an overt effector. The design tests presence under the conditions sampled and would not capture a strictly condition-specific effect, which remains open.

**Figure 7.**
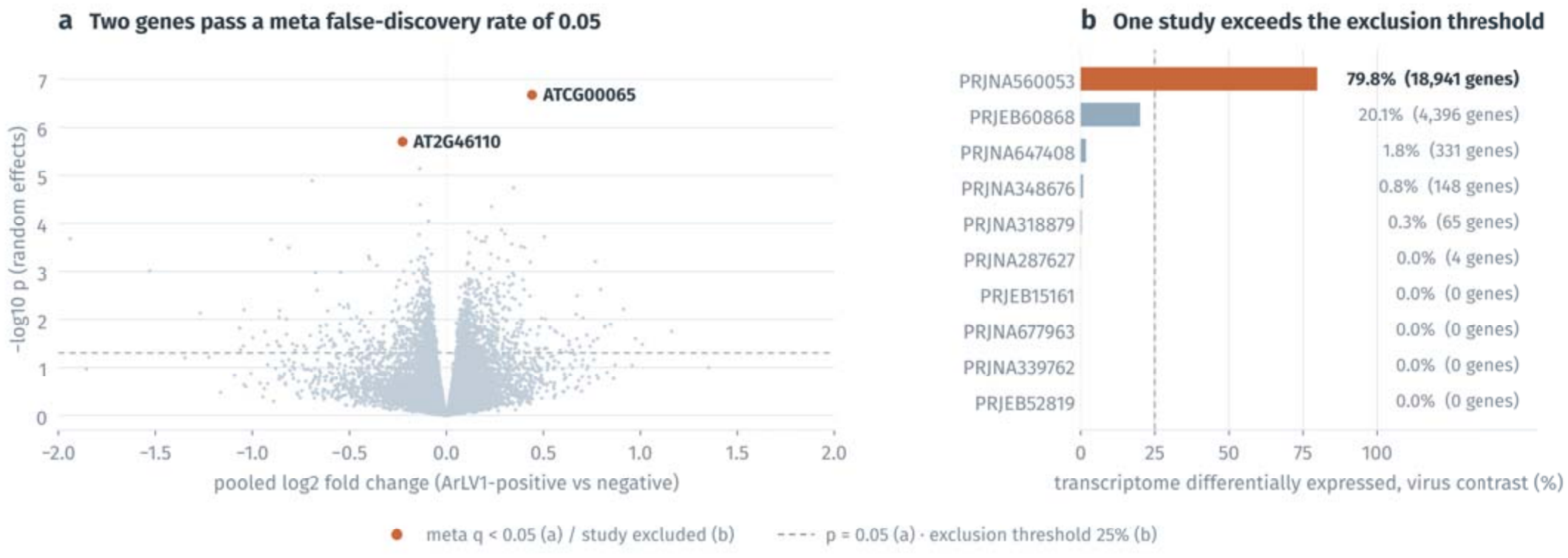
ArLV1 does not reproducibly alter the host transcriptome. Left, random-effects meta-analysis of the virus contrast across nine confound-controlled studies; only two genes reach a meta false-discovery rate below 0.05, both chloroplast-associated. Right, per-study quality control: one project in which most of the transcriptome is differentially expressed is excluded as a global batch confound. The dashed line is the 25% exclusion threshold and the excluded project is PRJNA560053, at 79.8%.

## 3. Discussion

### 3.1 A widespread but silent passenger of Arabidopsis data

Querying the assembled public archive places ArLV1 in 2.60% of A. thaliana RNA-seq libraries and in about one biosample in forty-four, across more than a hundred independent projects. Set against a whole-transcriptome differential-expression meta-analysis that finds no reproducible host response, this defines ArLV1 as a genuinely latent, seed-borne passenger: common in Arabidopsis data yet quiet enough, at the transcriptome and in visible symptoms, to have gone unreported through the decade of public sequencing that preceded its description [6]. That hundreds of groups sequenced infected plants without noticing is consistent with latency, and the differential-expression analysis here supports it. The practical consequence is that an undeclared and phenotypically silent virus is an uncontrolled variable in a non-trivial fraction of Arabidopsis functional-genomics datasets, where a perturbed transcriptome would most distort interpretation.

### 3.2 The limits of archive-scale detection

Our estimates are detection-prevalence floors, not infection rates. Logan detection is titre-gated, because a virus must reach assemblable abundance to be indexed, and it carries a weak dependence on library chemistry: poly-A selection recovers the polyadenylated viral RNA somewhat less readily than total or non-selective protocols. Where latent-virus recovery is the goal, total-RNA or non-selective protocols are a reasonable preference, but the archive data do not support a strong quantitative claim. The k-mer search also imposes a sharp identity floor of 95.63%, so a single reference query resolves only the low-divergence clade structure and is blind to divergent relatives; the disjoint, bee-associated ∼75% lineage makes this concrete and warns against reading a reference-strain census as a species-level one. These constraints generalise to global archive mining beyond ArLV1.

### 3.3 Pseudoreplication, provenance, and the limits of metadata

Detection is dominated by a few large collections, so run-level counts overstate independence; biosample or BioProject collapse, and random-effects modelling, are essential and change conclusions (for example, the 2016 peak in apparent prevalence dissolves into project composition, while a residual monotonic year effect persists).

Geography by submitter country misrepresents the virus as European, whereas accession origin places infected lineages across the native Eurasian range; the submitter-versus-origin distinction separates an artefact from a result. Host-range inference is the clearest case: a pervasive contamination process reaches full-genome coverage even in biologically impossible hosts, so neither coverage nor multi-project recurrence can establish a host from metadata, and the only defensible output is a prioritised candidate list for read-level verification. The maize comovirus report [10] shows that the dicot-only prior is no longer safe, which raises rather than lowers the evidentiary bar for novel-host claims.

### 3.4 Seed-lineage epidemiology

The virus behaves as a marker of infected seed-stock lineages rather than of host genotype: reference Col-0 is mostly clean while particular wild accessions are almost uniformly positive, including the very stocks from which the original isolates were obtained. Combined with the aerial-vegetative tropism and the near-absence from flower, pollen and seed libraries, this suggests a life history in which the virus is maintained systemically in vegetative tissue and transmitted vertically but imperfectly, consistent with the 39% seed transmission measured experimentally [6]. Persistence of infected accessions across years of stock propagation further implies a low fitness cost, in keeping with latency.

### 3.5 Limitations

The analysis is observational: viral status is not randomised, and although within-genotype matching and multi-study replication control the major confounds, residual ones cannot be excluded. Titre is a saturating breadth proxy, so dose-response is not addressed here; the original study likewise reported no difference between high- and low-titre plants [6], so a dose–response relationship remains open. The transcriptomic null concerns presence under the conditions investigators happened to sequence; a strictly condition-specific effect would not be captured and remains an open, testable question. Transcriptomic quiescence is not biological inertness: the original description itself found no differentially expressed host genes yet recorded a small but significant reduction in chlorophyll content and improved drought tolerance in ArLV1-infected plants [6], and a recent factorial study across eight Arabidopsis genotypes shows that ArLV1, as a latent coinfecting partner, modulates both the accumulation and the disease severity of acute viruses in a host-genotype-dependent manner through hormone signalling [15]. Finally, metadata completeness bounds the geographic and developmental analyses, and the accession-origin linkage covers wild accessions but not laboratory strains.

### 3.6 Recommendations

The results support specific recommendations, which we group by the audience they concern. We state them as suggestions rather than requirements, and each follows from a measurement reported above rather than from general principle.

#### For laboratories working with Arabidopsis

ArLV1 is present in 2.60% of public A. thaliana RNA-seq libraries, in about one biosample in forty-four, and in over a hundred independent projects, while leaving no apparent reproducible transcriptomic footprint. We therefore suggest that viral status be treated as a routine attribute of plant material rather than as a pathology question. Three measures follow. First, seed stocks entering a study should be screened once for ArLV1, since the virus marks seed lineages rather than genotypes: accessions such as lp2-6, mr-0, all1-3 and pent-1 were positive in the large majority of their libraries, whereas Col-0 was positive in only about 1.7% of its own, so stock provenance predicts status far better than genotype does. Second, existing RNA-seq data can be screened retrospectively at no experimental cost by querying the reads or assemblies against the ArLV1 genome; laboratories with archived datasets can establish the viral status of past experiments without new sequencing. Third, viral status should be reported in the metadata of deposited libraries. None of this presumes an effect on the trait under study, and our meta-analysis finds none on the transcriptome; the argument is that a variable present in a non-trivial minority of samples and absent from the record cannot be assessed by anyone later, including the depositing laboratory.

#### For virus surveillance and diagnostics

Poly-A–selected libraries recovered the virus at a lower marginal rate (0.93%) than unspecified-cDNA (3.34%) or random-primed (2.67%) libraries. Where the purpose is to detect latent or low-titre viruses rather than to quantify host expression, total-RNA or non-selective protocols are therefore a reasonable preference, and the library chemistry should be reported, so that a negative result can be weighed against the preparation that produced it. Absence of a virus across an archive dominated by poly-A libraries should be read with corresponding caution.

#### For archive-scale virus searches

Five procedures were necessary here to keep the analysis interpretable, and we suggest them as a general template. Validate the positive call against independently confirmed material before applying it. We could only establish concordance with the mapping-based calls of the original study on the same libraries, which is a weaker check and one that future applications should strengthen with orthogonal confirmation. Report the detection-identity floor implied by the search, which for 31-mer containment at the default threshold is 95.63%, and query divergent lineages separately, since the divergent ArLV1 strain returned an essentially disjoint set of libraries and would have been missed entirely by the reference query. Collapse pseudoreplication before estimating anything, since a single project supplied close to half of all positives here and the shape of the yearly prevalence curve proved to be driven by project composition once BioProject was modelled, leaving only a modest residual year effect that is itself most plausibly compositional. Separate submitter country from sample origin, which converted an apparent European concentration into a range-wide Eurasian distribution. And calibrate contamination against biologically impossible hosts, which in this dataset reached full-genome coverage across 62 BioProjects and sets the evidentiary floor that any novel-host claim must clear.

#### For claims of novel hosts

We suggest that host range not be inferred from archive metadata alone under any coverage threshold. Full-genome coverage in Escherichia coli, mouse and marine metagenome libraries demonstrates that neither breadth nor multi-project recurrence distinguishes a host from a contaminant. The defensible output of a metadata-scale search is a prioritised candidate list for read-level verification, which is what we report; the tomato signal is the strongest such candidate and is explicitly not a claim. A structural consideration reinforces this: a genuine host jump would most likely involve a divergent lineage, which the reference query cannot see, so reference-identical hits scattered across unrelated facilities are more consistent with contamination than with host expansion.

#### What would settle the open questions

Three experiments would convert the principal uncertainties here into measurements. Read-level mapping of the prioritised non-Arabidopsis candidates, beginning with the tomato-only projects, would establish whether any represents a genuine host. A dedicated query built from the divergent lineage, and from further comovirid references, would test whether the ArLV1 clade is broader than the reference strain suggests, which the disjoint bee-associated result implies. And a controlled experiment testing ArLV1 status against a stress gradient would address whether the transcriptomic null reported here reflects true latency or the absence of the conditions under which an effect appears, with the chlorophyll and drought-tolerance phenotypes reported by Verhoeven et al. [6], and the hormone-dependent coinfection effects of ArLV1 [15], being obvious starting points.

### 3.7 Conclusion

Whole-archive search places ArLV1, described from a curated collection, across the native Eurasian range of its host, in seed-stock lineages rather than genotypes, and without a reproducible transcriptomic effect, and provides a reusable, control-anchored template for archive-scale virus ecology: anchor the call against independently confirmed material where it exists and follow the template set out in Section 3.6. The practical suggestion that follows is narrow and inexpensive to adopt: because the virus is common, invisible and heritable through seed, its status should be known and recorded for the material a laboratory works with. Screening a seed stock once, or a set of archived libraries retrospectively, costs little; the alternative is that a variable present in 2.6% of Arabidopsis libraries remains unassessable by anyone, including the laboratory that generated the data.

## 4. Materials and Methods

### 4.1 Query design and block partitioning

The ArLV1 reference genome (GenBank MH899120.1, RNA1, 5,953 nt; MH899121.1, RNA2, 3,600 nt) was partitioned into six blocks, three per segment, each no longer than 2,500 nt with 200 nt overlap so that a match spanning a boundary appears intact in a neighbouring block. Blocks were cut at the two ambiguous positions in RNA2 so that no query contained ambiguous or invented sequence. The divergent lineage was partitioned into orthologous blocks by the same rules.

### 4.2 Logan search and metrics

Each block was queried against Logan-Search [8] at the default k-mer-coverage threshold of 0.25, group “All”. For every returned library the search reports kmer_coverage (fraction of query 31-mers present in the library’s unitigs) and an average nucleotide identity; we verified ANI = kmer_coverage^(1/31) empirically and used kmer_coverage as the sole detection metric. The effective detection-identity floor was derived as 0.25^(1/31) = 95.63% under an independent-substitution model in which expected coverage at identity p is p^31.

### 4.3 Consolidation, tiering, and the positive call

Per-library block hits were consolidated to the run level, recording, per segment, the number of blocks hit and the maximum coverage. Runs were graded into tiers A1 (>=2 blocks per segment), A2 (>=1 block per segment), coat-only, other RNA2-only, and RNA1-only. The primary positive set was the union of A1 and A2 (both segments). The criterion was assessed against the 34 mapping-confirmed accessions in Verhoeven et al. [6] (their Table S1, Sequence Read Archive datasets). A reusable, strain-parameterised pipeline performed consolidation, tiering and cross-strain combination.

### 4.4 Denominators and the study population

Denominators were obtained from the European Nucleotide Archive portal API. The snapshot-matched denominator was A. thaliana (taxon 3702) RNA-seq runs public on or before 2023-12-31 (n = 101,127). For case–control comparison, rich metadata for the entire population were retrieved (run and study accessions, instrument platform and model, library selection, source and layout, first-public date, centre, and sample attributes including tissue, developmental stage, ecotype, cultivar, country and collection date) and each run was labelled positive or negative by membership in the primary positive set.

### 4.5 Pseudoreplication control

All prevalence and association estimates were computed at biosample or BioProject level, or with BioProject as a clustering or random-effect term. BioProject concentration was summarised by the cumulative share of positives across ranked projects. Proportions were reported with Wilson confidence intervals.

### 4.6 Predictors of detection

A logistic regression modelled detection as a function of platform, library chemistry, read layout and release year across the full population, with cluster-robust standard errors on BioProject (3,435 clusters). Because the raw library-selection field splits one preparation strategy across several codes, codes were aggregated by actual strategy before modelling (poly-A selection = oligo-dT and poly-A; random-primed = RANDOM and RANDOM PCR; with separate rRNA-depletion, unspecified-cDNA, targeted-PCR and other/unspecified groups), and the aggregated grouping was used for both marginal rates and the clustered multivariable model, with poly-A selection as the reference category. Univariate positive rates were tabulated per metadata level with Fisher tests, Benjamini–Hochberg correction, and per-level positive-BioProject counts to flag single-project effects.

### 4.7 Controlled vocabularies, host classification, and contamination baseline

Free-text tissue and developmental-stage fields were mapped to controlled vocabularies by regular-expression rules. Host organisms were classified by taxonomic plausibility for a comovirus; hits in animals, bacteria and environmental samples defined a contamination baseline (biologically impossible hosts). Candidate plant hosts were scored by coverage, number of independent biosamples and projects, and whether their projects co-sequenced Arabidopsis. Following the maize comovirus report [10], monocot hits were treated as low-prior candidates rather than impossible.

### 4.8 Accession-origin biogeography

Positive accessions were linked to wild collection coordinates from the 1001 Genomes accession table [11] by normalised accession name; laboratory reference strains without a meaningful wild origin were excluded from the origin map. Submitter and sample-origin coordinates in the Logan location field were parsed separately.

### 4.9 Titre proxy

kmer_coverage (minimum across the two segments for both-segments positives) served as a saturating genome-breadth proxy for titre; its distribution and its variation across tissues were summarised. The location-coverage fields were verified to encode geolocation, not viral depth, and were not used as a titre measure.

### 4.10 Host differential-expression meta-analysis

Precomputed gene-level STAR counts for A. thaliana runs were obtained from DEE2 [12], retaining libraries flagged as passing quality control. For each eligible BioProject containing both positive and negative libraries, a within-genotype contrast was defined; genotype and, where resolvable from sample titles, condition were included as blocking factors, and projects in which viral status was confounded with genotype or treatment were dropped by an automated collinearity check. Per-project differential expression used DESeq2 as implemented in PyDESeq2 (version 0.7.0; the exact number of genes significant in the positive-control genotype contrast is sensitive to the PyDESeq2 version, while the null result for viral status is not) [13,14], testing the virus contrast (positive versus negative); genes were filtered to those with at least ten counts in at least three samples. A per-study quality filter excluded any project in which more than 25% of tested genes were differentially expressed, identifying global batch confounding. Per-gene effect sizes and standard errors were combined across the retained studies by DerSimonian–Laird random-effects meta-analysis, restricted to genes tested in at least five studies, with between-study heterogeneity (I^2) and direction concordance recorded and Benjamini–Hochberg correction across genes. As a positive control, the genotype contrast was run on the same samples and model.

### 4.11 Software and reproducibility

Searches used Logan-Search; data retrieval used the ENA portal and DEE2 request APIs; analyses used Python (NumPy, pandas, SciPy, statsmodels-equivalent hand-implemented cluster-robust and meta-analytic estimators, PyDESeq2) and geopandas for mapping. Consolidation and analysis scripts, the run-level master table, per-field comparison tables, per-project and meta-analysis differential-expression results, and figure-generation code are provided (Data and code availability).

## Data and code availability

All results derive from public data and no new sequence data were generated. The assembled Sequence Read Archive was queried through Logan (Logan-Search, 2023 snapshot) [8]; run and sample metadata are from the European Nucleotide Archive and NCBI SRA; precomputed gene-level expression counts are from DEE2 [12]; and Arabidopsis thaliana accession coordinates are from the 1001 Genomes Project [11]. Query-block generation and the analysis workflow are provided in the accompanying reproducibility package, provided as Supplementary Material 1.

## Author contributions

H.D. conceived the study, performed the analyses and wrote the manuscript. N.B. contributed to interpretation and revised the manuscript. Both authors approved the final version.

## Acknowledgements

The authors thank the colleagues worldwide who generated and openly and transparently shared the raw Arabidopsis thaliana sequencing data on which this study depends. This work rests entirely on their willingness to deposit data in public archives.

## Figures

**Figure S1.**
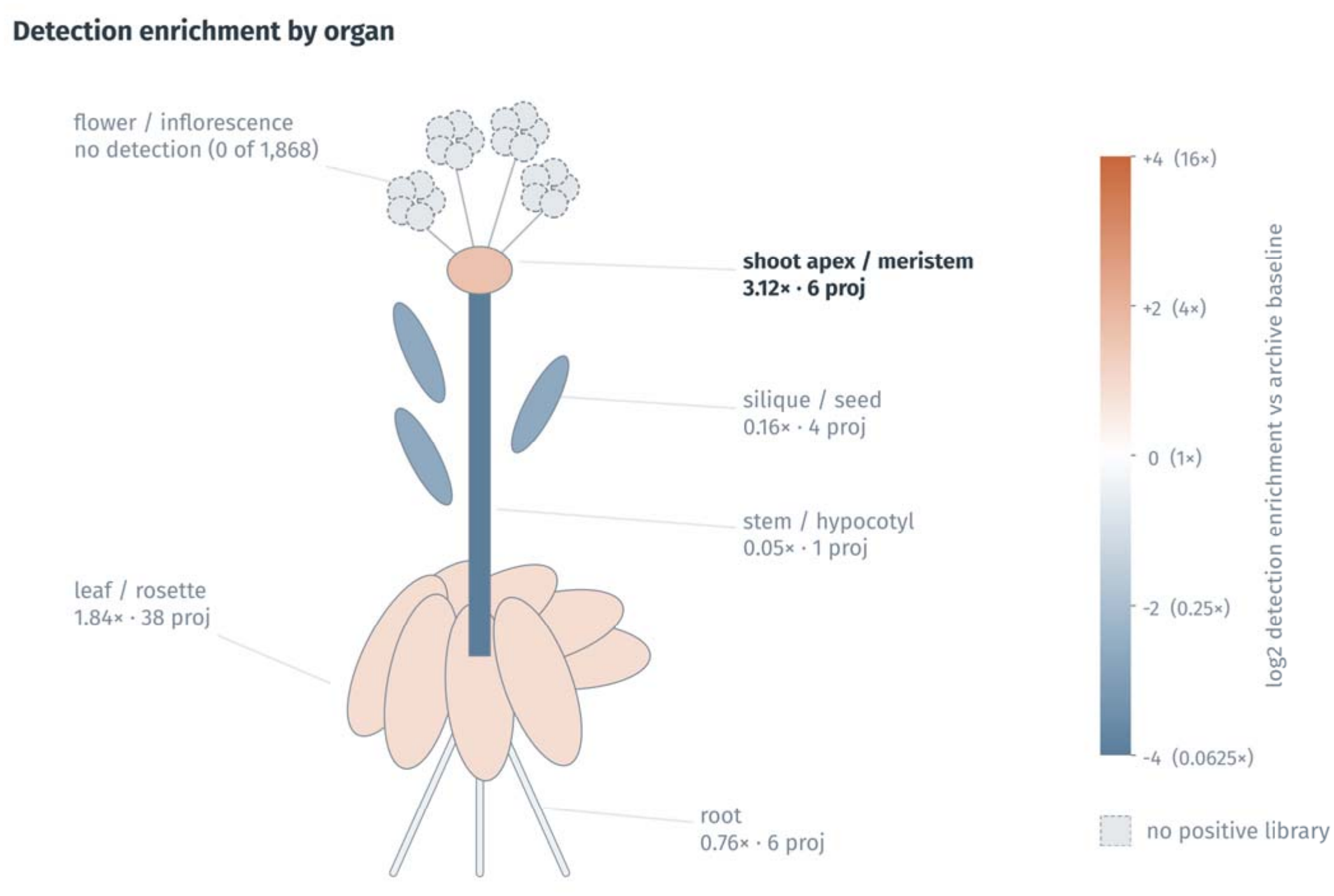
ArLV1 tissue tropism mapped onto Arabidopsis anatomy. Organs shaded by detection enrichment relative to baseline (diverging scale); grey denotes organs with no detection. Anatomical projection of the per-tissue enrichments in Figure 3. Flower and inflorescence yield 0 positives among 1,868 biosamples.

**Figure S2.**
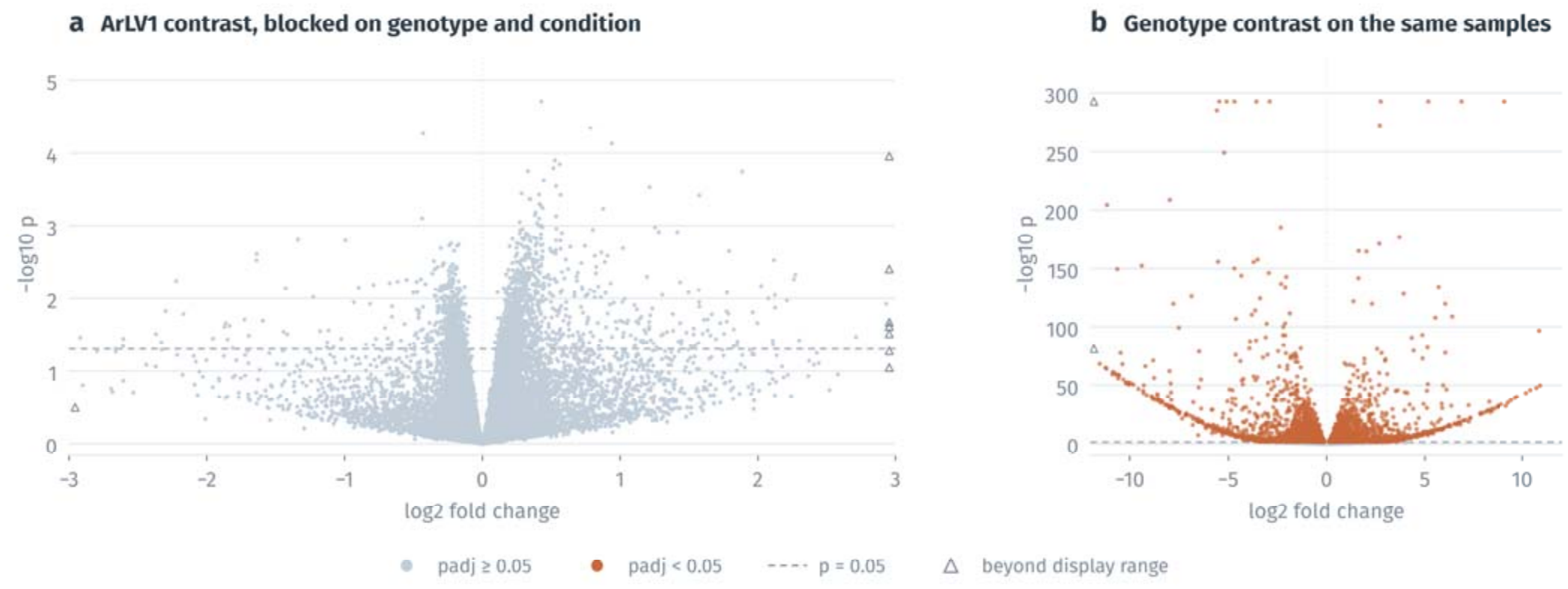
Differential-expression pilot with positive control. Volcano plots for a fully matched project: the ArLV1 contrast yields no significant genes while the genotype contrast on the same samples yields 5,669, confirming the assay detects real signal and the design has power to detect an effect of comparable size.

## Declaration of generative AI and AI-assisted technologies in the manuscript preparation process

During the preparation of this work, the authors used Claude Opus 5.5 (Anthropic) to assist with analysis of public sequence data, figure preparation, and drafting and editing of the text. The authors reviewed and edited the output as needed and take full responsibility for the content of the published article.

