## Supplementary Material 1 for "The whole-archive footprint of Arabidopsis latent virus 1": ArLV1_logan_blocks.md

# Arabidopsis latent virus 1 — Logan search blocks

Query blocks for **Logan Search** (https://logan-search.org), covering the complete ArLV1 genome. Comovirus, bipartite, positive-sense ssRNA.

| Segment | Accession | Length |
|---|---|---|
| RNA1 | MH899120.1 | 5,953 nt |
| RNA2 | MH899121.1 | 3,600 nt |

Blocks are **≤2500 nt with 200 nt overlap**, so a match falling on a boundary still appears whole in one of the neighbouring blocks.

## How to use

1. Copy one block below (the sequence only, not the heading).
2. Paste into Logan Search and run.
3. Note the SRA accessions returned, then repeat with the next block.
4. Blocks from the same segment that return the same accessions indicate full coverage of that segment in the run; a single block hitting alone is more likely a conserved-region match to a relative.

**Interpreting hits.** Comoviruses share the picorna-like replication block, so RNA1 blocks can recover related comovirids as well as ArLV1. RNA2 encodes the movement and coat proteins and is the more specific target. Requiring hits on both segments is the conservative criterion, and is what Verhoeven et al. applied when reporting ArLV1 in 8.45% of 6,477 *Arabidopsis* RNA-Seq runs.

**Where to start.** RNA2 block 3 (2,001 nt, coat protein region) is the single most informative query and the best first test. RNA1 block 2 covers the helicase and VPg and is the best second. RNA2 block 1 is short at 492 nt and may return more background; treat a hit there alone as weak evidence.

**Every block is pure ACGT.** The deposited RNA2 sequence carries N at positions 493 and 1,599; blocks are cut at those points rather than around them, so no query contains an ambiguous base and no query contains invented sequence. The two N positions themselves are the only nucleotides of the genome not covered.

---


# RNA1 — MH899120.1 (5,953 nt)

*polyprotein: protease cofactor, helicase, VPg, protease, RdRp*


## RNA1 block 1 of 3 — nt 1–2,500 (2,500 nt)

```
CAAAATTTTTAATAGAACACGATCAGGACCAGGGTCCGAACTGTTACTTTGTTACATTCA
AGTTATTTGCAATTTGTGATCAAACTTATTTATCGAACCTTAGATGTCTGCCAGTACTGG
AGAGGACTAAGGAAGTTTAGATCCATCTGTTTTTGCATACATTGTTGAGTATTATCGTTA
AGAAAGGAAATTTTAGCTTTGATTCATTAAAATAATGGCTACTATTACTCTTTTTACCGG
TAATGCACCACATAGTTTAATTGCGTATATCACTTCAAAAGATGTTGTTCACATGCTGAA
ATGTTATGTTCAGGTGGACAACTTTCCAAGTGAGTTTCAAATTTCAAATCGGCTGAGACG
CTTAAGGGAGAGTCATTTTGACTTGATATCCTTAGGTTATTCGGCTTTTGTATTGCACAG
AAATCATTTGGCACAGGAACCCTATGAAGTATATTCTGGTGATTTCATTTTTAATGATTA
TCATCAGTTTCTTTGTGAGACAGTTACCAATAAAAATGCACTTGAAACATTGAGGAAGTA
CATTCGCACTGCCTTTTTGGCGTATTTTGATGAAATTATCGAATTCAATGAAAGTTCCTA
TTTGTTGGATGACGATGACATAGACATGCAAGGTACTAGAGAGATGTTGGCATCGATAAG
CAATTGGATTTCAGCCACATGTTCTTCAGCTGTTGATTGGACGGTTAATGAAATTATGAA
GAGCTTCAAAGCACATTTTAATGGTGTTGTTGAGAGGTATTGTCCAATAGGAGTGCAAGT
CTGTGGTTGGATCACGAATGTCTGGGACAAGGTTACCGCCTGGATTGATGAGATATTGGA
AAGCATTAATTGGTTTTTGAAAGGAACCAAGGAGTTGATAGTATGGGGAGTTTGCATATT
GGCATCAAGTTGTGCTATTGGTGTTTTGGAAAAAGCCTTGATAGGTCTTGGTTTCATATC
AGGAGGTCTTGACTTGGTAAAGACTTTTTTGACAGGCTCAGTTCTTACAGGGTCATTTAT
GTACCTGAAAGGGTTTAAGAACGAAGAGCAAGTTACTTTTACAGCAATGGTTTCCCTCAT
GGCAGGGATAGTGTCCACGGTTATTACTGCAGCTTTTGGTTGCCCAACTGTTGTGGTTGC
TCAGGCAGGACCAAATGAGCTGCTTGAAATGGCCGCGAATGGTCTTAATGATTTTTGCAA
CACAACTCTTGTTTCAATGGGTAAGACATGCCAAGCTGTTAACCAAATAACCACATGCGC
TACAAATTTGAAATCGCTAGCTGGAAAGATATTCTCGTGCCTTCAGAATTTTATTTGGCA
AATGTTTGGTATGGAATCTCGTTTTTTGCGCGATGCTTCTCTTATGTTTGAAGAAGATCT
TGACCAATGGTTGAAGGACATTACAAAAGCCCAGGACACTTTTTTGGCTAAAGCCTATGC
TACTCAAGATGATATGATGCAAATGCAAGTTTTAGTTAGGAAAGGTCAAAAAATGCGTCA
GAAGGTTTTGAATGCAAACACGAAATTGTCACCTGTTCTCAGTTCTACCATTGTAAAAGG
GGTTGATACTATTGAAAAGCTCTTGCGAGATGCCACATTTCAGGGAGTTAAAGCGACGCG
CAAATTGCCGTTTGTTGTTTATGCTCATGGGAGATCGAGAGTGGGTAAAACTCTTGTGGT
CAATAGATTGATTTCTGATTTTCAAACACACTTTGGACTGCCTTCTGACACAATTTATGC
TCGCAATCCAGTGGATAGTTACTGGTCAGGGTATAGACGACAGCCTTTTGTTTTGATAGA
TGACTTTGGGGCGGTTGAATGTGACCCCTCAATGGAGGCACAATTGATACCCTTAGTGTC
TAGTGCGCCTTATCCTTTGACCATGGCGTCAATAGAAGAGAAGGGATTGTTGTTTGATTC
CAAATTTATATTCTGCTCTTCAAACAGACTCGAGCCTAGTCCTGAGAGCAAGGTCCATGA
TGATGAAGCATTTAGAAATAGAAGGCATGTTTTGATTGATGTGTCCCTCAACCCTGACAT
TCCCTACGATCCGAGTGATGTTACCAAAAACCAGATTTACACAATACTTAAGTATGACCT
CACTCAATACATTCGAGTGGCAGAGTTTGCTGATTATGGAGATTTGCTTGCCTATTGCCT
GACAGCATGGGAAAAGCATGATATGGAACAAACTCTGAATCTGGAGAAGGACTATCAGGA
GCCCAAACTTGACACCGATTTTGAAAAGTTTGAGCATTTACTGACAATGGCAGTAACCTA
CAACACCCCGCTGACGGAGCTGCAATCTCTGATGAAGATGCGAGAGGATGAAGAGTCGCA
GTATGTTCACTTTGTTAGTTTTAGGCGAGAAGGCAAACTGTGGCACTATGCTCTTAATGG
GAAGATGCAAGTATGCGAGTGGAAACAAGAGGTTACACCAGATGAAGAACTTGTTTTAGA
ATTAAAAAGTGAAAAATTGTTGCTTCAGTCTTACAAGGTT
```

## RNA1 block 2 of 3 — nt 2,301–4,800 (2,500 nt)

```
TGCAATCTCTGATGAAGATGCGAGAGGATGAAGAGTCGCAGTATGTTCACTTTGTTAGTT
TTAGGCGAGAAGGCAAACTGTGGCACTATGCTCTTAATGGGAAGATGCAAGTATGCGAGT
GGAAACAAGAGGTTACACCAGATGAAGAACTTGTTTTAGAATTAAAAAGTGAAAAATTGT
TGCTTCAGTCTTACAAGGTTTTGCGATATTCTGAGAGCACCAACTTGGTAATTAAAACTC
ACTTGGATGTTTTAGCTAGAGAGGACAGTTACGATGAAAAGATGAATTTCATTGGTATGG
TTGGAAACCCCAACTATCATGCTCAAATAAAGCCCATTATTGACAAAATGCCTTCATGGC
AAAGACTCATCATGTGCGGAATGGGAGCGATGTTGGCCCGAAAGAAGGAAACCACTTGGT
ATTCGGCTATGGTAGAGGGTATGAAAGACACCATGTACACCATGTATAGCAAGGAGATTG
AACAATGGCCTATTGCCTTGAAAGTGGTTGTTGGTGTTGTTTTGGCAAGTGTTGCTGGGG
CTGGATTCTGGAAGCTTTATGACGTTCTTAAAAACGCCGGGAATGGAGGGGCTTTTGCAG
GTGCCGCAGCATTGGAATTTGCTGTAGGTCAGAGTCGTAAGCCAAATCGGTATGATGTGG
CACAATACAAATACCGCAACGTGCCCATAACAAGACGAGCTTGGGCTCAAGGCAGCATGC
CTATTGAACACGCTACTGCAGCGATTATGACAAAAATCAAAGCCAGCCTGCAATATGGTC
GCACTGAAGTGCAAATAGTGCTGTTGCCAGGTAGACGTTTCTTAGGATATAGCCATTTCT
TTAGGGAACTGAAAGGCAGTTTGATGGTTCAGATACACACTGCCAACAAAACATACTGGC
ACACATACAAGGCCCAGAACATGGAGTATTTTGACAACAGTGAGTTGTGCCTTTATACAG
ATGGTTCTTTGGAAGATATACCAAGTTCATGCTGGGATCTGTTCTGTTGGGACTTTGAAA
GCAAGCAAATGGACTCTTTTCCAGCTGAGTTTTTATCGTGCAAACCCGCAGTGGGGACTG
GAGCGCCACAACCACAATGGGCACCCATAGAAGTTAAACTGCGAACCAAGAGTTTGGAGA
TCAGAGATGGCGATTATGTACGTCGTGTGCCCATCTATTTGGAATATGCAGCCCCAACCG
TCAATTTCGACTGTGGGTCGTTGGTAGTAGCACGCGTTGGGACTACTTATCAAGTTGTTG
GTATTCATGTTGCCGGACATAATAATAGCTTGGGCTTTGCAGCGTTGCTACCCCCAGTGG
CTCCAGTTGCCCAAGCACAGTGTGCGCAAAAATACTTTGAATTCTATGCTCATGAGGAGG
AAGTCAGAAATGGCATAGCCATGGTCGGTGAACTCAAGAATGGAGTGTGGATACCTCTCC
CAACCAAAACTTCTTTACAAGAAACACCAGAGGTGTGGCACCTTGAAACGCCGTGCGATA
AGTACCCAAGTATTCTTTCTAATGATGATGAGAGACTCAAGATTTCAGGATGCACTGATT
ATGATCCTTTTTCTAGTGGGGTTCTCAAATATGCTGAACCTATGGGGCTGCTGGAAACAG
AATTGTTGGATGAAGTTTCCAACGAGATTGTTGAAACGTGGTTTGATTGTGTCGAAGAAG
GTGAAGAATTTGAAGAAGTAAGCATGGCTGAAGCCTTGAATGGTATAGAAGGAGTTTCAT
ACATGGAGCGAATACCACTTTCCACGTCGGAAGGTTTTCCCCACATTTTGTCTCGGAAAA
ATGGTGAAAAAGGAAAAGGGAGGTTTGTGGAAGGTGATGGAATGGAAATGTATCTCATTC
CCAACACGAGTGTCACAAAAGCGCTAGAGGAATTGGAAGCTGATTTGGAAAACCATGTTC
CCACATTGGTTGGAATTGAATGTCCAAAGGATGAAAAGCTTCCCTATCGAAAAGTGTTTC
AAAAACCCAAGACGCGGTGTTTTACGATTCTCCCTATGGAATACAACTTACTAGTGAGGA
GGAAATTTCTTCGCTTTGTACGGTTCATTATGAGACGAAGAGACAAACTTGCCTGTCAAG
TTGGGATAAATCCATACAGTATGGAATGGTCAGAACTCGCTAGCAGGTTGCAGGCAAAAG
GAGACAACATTTTATGCTGTGATTACAGTAGTTTTGATGGTCTCCTGTCCAAACAAGTTA
TGCGTAGTATTGCTGGAATGATCAACCGCCTCTGTGGTGGCACAGAGCGCTTGAGAAAGG
AGCGTGAGAATTTGCTTATGGCATGTTGTTCACGCTTAGCCATATGTAAGAAACAGGTTT
GGAAAGTTGAATGTGGCATTCCATCAGGGTTTCCCTTAACGGTCATTTGCAATTCGATTT
TCAACGAGATTCTGGTTAGGTACAGTTATAAAGCAATATTGCGTGAGCAAAAGATACCAA
AAATGATTTCGTTGAGTTTTGATGATTATGTCTCACTGGT
```

## RNA1 block 3 of 3 — nt 4,601–5,953 (1,353 nt)

```
GCATGTTGTTCACGCTTAGCCATATGTAAGAAACAGGTTTGGAAAGTTGAATGTGGCATT
CCATCAGGGTTTCCCTTAACGGTCATTTGCAATTCGATTTTCAACGAGATTCTGGTTAGG
TACAGTTATAAAGCAATATTGCGTGAGCAAAAGATACCAAAAATGATTTCGTTGAGTTTT
GATGATTATGTCTCACTGGTTACCTATGGGGATGACAATTTGATCAGTGTACATGGGTGT
GTTCGACCATATTTTGACGGCACCAAACTTAAGCAATTTCTCGGCAAATTGAATGTCGTG
ATAACTGATGGAAAAGACAAAACAAGTGAACACCTCCTGTTTCGCAAGCTCACAGAGTGT
GATTTTTTAAAGAGAGGTTTTCTGCAACGTTCTTCCGTGGTTTGGGATGCTCCTGAGGAA
AAGGCAAGTTTGTGGGCACAATTGCATTATGTGAATACCAACAATTTGGAGCTACATGAA
GCCTACAAGGTCAATTTGGTAAGTGTTTTACGTGAATTATATATGTGGGATCCAGTAGAA
TGTGCGAGTTTTCGCAGAAAAGCACTAAGAACCATTAGTTGGTTGAGCAAAGAAGATGTA
CCAACATTAGAGCAGATTAAGGAATTCTATTCCATTCAGCGCCAGCAAAAATTGCCAGAT
AGTGCAGATAGTATGGATTTGCTTACGCAGAAAGAAAATCTTGGACCAATCTTGGCACCA
ACAGGCAAGCAACATGGATTTGAATTTACTGAATACGTGAGGACTGTCAATTTATCGGAA
CATAGCTTTGAAGAAGCTACAAGTGAGGAACTGTGGTTGCTATGCAACACAATGTATCCT
CAGAATCGCCTACCTGAGAATGTTATTTCAGTAAATTGGCAGCAAGGTGTAGGTAGAGGA
GGACTTCCCACACAGCATTGGATGGAAGCCAATGTGCTGCGGAGAAATAGTAACTTGAGG
CGAGTTGTTGACAGCGCACTTCGGGGAGGAAAGAGGTTAGTGATAGCTACTCGTGAAGCT
ATTTTGCCATGCAATGTGCTTGCGATTTTGTTCATGGTACATGCCGGAACAATACCCAGA
GAAACAAGCAACTCTACATTGACACAAATCATTGAACAAGTCAAAACACTGGGTTTTTTG
CCCAAGGAAATACCTGCCGCCTTTTAATGATATTGTTTTCTTCTTAGCTGTGCATCTAGA
TCAACACTCTTTGTGCATTTGAAGTTCGTGGAAATGCTCCAGCTTGGCACAGCTGCCTAG
GAGGTGGGACTCTGGGTTCATAGGCCAAAATAAATTATCATCATGCATGTTATCTTTATA
TTCCGCATTTTGATATTTTTAAAAAAAAAAAAA
```

# RNA2 — MH899121.1 (3,600 nt)

*polyprotein: movement protein and coat proteins*


## RNA2 block 1 of 3 — nt 1–492 (492 nt)

```
CAAAATTTTTAATAGAACACGATCAGGACCAGGGTCCGACCAGTTACTTTAAACAGCAAT
CGTTACGATAAAGAACGCAATCAACAAGTTACTTGAGAAAGCAATCGTTACGAAACAAAG
AACGAGAACTTTAATATTGAACTCTATATGTCCGCCAGTACTGGGGAGGAATAGAGATTG
TTCTTGTTCAAATCAAGTAAGTTCACCACCATATATAACATATTTTGTCTCATTAAAATA
ATCTTATGTTATACACAGGTGTGTGGACTTGATATGTTGAGAAGATACAAGACTATTGAT
TACTGCTTTGACAATCCTTGCGTAATCATACCAGGAAGCTTTGAAGGGAAGACCCAGGAG
AAGTACAATTTGGGTTTGCGATCTAATTTCTTTTTGTTTACTATCATTTTGTTATTCAGT
GAGTTTGTGAGGTGGTTAGAAAGTCTCGATATTTTAGTCTTGGGCAACAAATATTGTCGT
GATAAATTTTTT
```

## RNA2 block 2 of 3 — nt 494–1,598 (1,105 nt)

```
ATTTACACGATAAATTGTTCGAGGGATCAAGACAATTTAAACGTAAACATTTGGCATTGT
TTGAAGTACGAATCCAAGCATCTTCTAAAGAGATGGAATTAGCCATTGAGCGAGGAATGC
CAGCGCAGGCTTTGCATATGAAGGAATCATTGTTTGCAGCCTCGAAAGAGAAGAAAGCTC
GAGGTCCTTTGGGTGACGAGATTCCAAAAGGGAAAAACATGTATGAGACAAACTCGAGAA
TGTTCAGTATGTTGCGCAAGCTCGGAAAGACCAAAAGCGTTTCTATAGGTGACATACCTG
GAAATGAAATAGTGGAAATGAAGCATATTGATGTGGGCACGCTGACTCCTGGTGAAAACG
AAGTTGTCCACGTTAAATTGATAGATGAGACATTGCTTCCTCAACCAAAAATTTCTGATT
ATGACATGACAATGGAGCGCAATACACTAAGTAAGCGTGCCCATGCATTGCATGTGGGCG
CTATTGAAGTTATATTCAATAGCTATGCTTCACCAGATAGTGATATTGTGGGTGGAATGC
TCCTTGTTGACACGCATCACACAAAATTGGAAAATGCCATTAGAAGCGTGTTTGTTACAA
GTTTGGCTGGAGGAAAACCCATCAGGGTATTAATGTTTCCAAACACTTTGGTAGAGATTG
GACCTGAAATGAATGATCGTTTTAAGCTACTGTGCACTACTAGCAATGGGGATATTGCTA
AAGGAAAGAACTTGGCTGCGGTCAAAGTAAATATTGTTGGTTGCACAGTTGGGTTGCACA
ATACCTATACGCCATCTAAGTTTCTAGAACAGGAGTTAAACACTGAAAGAGGAACTGTGA
CGGAGTACTTGGGCAGAACGAGTTTTGTAACCCACAACATCAATACTATTACAGAGGAAA
AGATGAGAGAGCAGAACTTTCAATTTGATCTGCCTATGGTTGGAAGCAATAGCAGAAGGA
TGAGCTTTTCCCTTGCTAACAAGGGTTTGCTTGCCCCCATGTTGCAAAAGCCAGGCCATC
GTAGACAGACATCCTTGGACAGAATTGCAAAACAGATGTCAGAAACAACACTGGTTGATC
CTGTTGAAGGTGAAGTCCAAATAAG
```

## RNA2 block 3 of 3 — nt 1,600–3,600 (2,001 nt)

```
TATGGGCAAGCAAGCACGAAAGAGTCCATTATGACAACTTTCGCACATGATCCCGTGGTT
GAGGAACCTTACTTGCACAAGAGAATAGCTCAGACAAAGGTCGTGCTTCCTAAAATATTG
CAGGGAGGAACCATTTTGTTTGAAGGAAAGCTTGCAGACGTCTTAACCAAAACAACCCTC
CGTATGACAAATGCTTTTAAGAGAACACATGTCCAGAAGCAGCGGTTGGTAGTTTTGGCA
ACAGTAGGTGTGCCAGAAAACACTGGGTTGTGCTTGATGATGTGTTACAATAGTAGCATA
CGAGGAAAAGCTACGGTTGATGCTTACACGGCTTCATCCCAAGCTAGCCACATATGGAAT
CCTGCTTGTAAGCAGTCTGCGCGATTGGAGATTTCTCCAAACCCTGTTAAAAAGGAGTGG
AGTTACCAATATTTGCGTATGTCCAACTGTCATTTTTCTGTTGTGTGCATATCTGGGTGG
ACAGCTACCCCTCTTACGAACATATCTATGACCATAGACTGGTTTCTTAGCAACGAGGAG
TGCGTTGAGGACATCTATTGCATTGGAGGCTATAATCCGACATTGAAGTTGAATAGATGG
ATGGGCAAATTAACATTCCCGCAAGGAACAGATGTTTTGGTAAGAAGAATGCCATTAGCA
ATTGGTGGAGGAGCAGGAGGTTCTGGACAGGTCTATATGAACATGCCTAATGCTCTGAGT
TCCATGTGGAGATATATCATGGGAGGAATGAAATTTGATGTCATTAAGATGAGTTCTCCT
TATATTAAATCCACTATTGCTTTTTTAATAGCATTTACGGATGTTGATGCCACAACTCTA
GATATAGAGGATTATCCACATCGCCTTGTGCAGTTTGGGGAGGTTCAAGAAAGAGTCACA
TTGGACTTTAAGCCTGAAGAATTTGTTATGGCTTGGTCATCGCAGGTTAGAAGCAACACT
CCCATCTCCGAAGAAGGTTGTCCATATTTATATGCCATAACGCATGATAGCACTGGTTCA
ACCATTGCTGGAGACTTCAACTTGGGCGTCATACTCACAGAGATGTATCAGTTCACTGGT
ATTGGGAGAAATCCAGGTTGGATTGGTGCTAGATCTTTAATTGCAGACGCACAAGGAGTC
CGCACCACTAAGAAAGGAGTTTTTAATAAGCTCTTTGAGGTGCGAGGACCACCAGAAGCA
AAAGCTGATGAAATAGTGGCCTTTTCCATCGATCTCATTGGTGTAGGCATTGCTACAGCG
GGTAAAGGCGCTTGGAGTGTTGAAACTGTCAATAGTCCTATGAACAATTTATTGCGGACG
GCAACCTGGAAGACAGGGACAATACGTTTTCAAGTACTAATGGACGGAAATATGACAGTT
AAAAGGGCTGATTGGGCTTCATATTGTCAAGTCAATTTACGTCAGAGCCGGAATGAGCGC
ACTCTGAGCACGCGAGAGTGGACTATGAAAGATCCACATTCATGGGAGCTGGAATTTGAA
ATAGAACTTCTTGGTCCCAACAATGGTTTTGAGAATTGGGAAAATCAGTTTTCAAATCAA
ACAGGATGGTTTCTTGACTTCGCCATATACAACCCAGATCAGACAACTGTGTTTGCCATT
AATGGCTACATAGAAGATGATTTCTGTTGTGCTGGGAATACGTTGATGCCTGGTTTTCTT
GAGCCCAGTAGCACCAATGCTAAGGTCAGAAATAGGTTCGAAGGCGTCACGTATAACTAT
AACACCAATAACACCCCAAAAGCCTTGCGCGCTCCCACAAGCACACCTCACATAGGTGCG
TCGCATGGGCGTTAGATTACCAGTACTCTACTATCTGCATTTAGGTTAAATGTCCTTTGC
GCATTCGAGACTCTGTGGAAATGCGCCGGCATGGCACTGCCGCCTAGGAGGTAGAACTCT
GGGTTCATAGGCCACATATATAAATTATCATTATGCATTTTGCATATCATATCGCATTTT
GGTATTTTTAAAAAAAAAAAA
```

---

## Recording results

| Block | Segment | Region | SRA hits | Notes |
|---|---|---|---|---|
| RNA1 b1 | RNA1 | 1–2,500 | | |
| RNA1 b2 | RNA1 | 2,301–4,800 | | |
| RNA1 b3 | RNA1 | 4,601–5,953 | | |
| RNA2 b1 | RNA2 | 1–492 | | |
| RNA2 b2 | RNA2 | 494–1,598 | | |
| RNA2 b3 | RNA2 | 1,600–3,600 | | |

## Follow-up once hits are in hand

- Cross-reference SRA accessions against host taxon: hits outside *Arabidopsis* would extend the known host range beyond the 2022 description.
- Check `first_public` dates: runs predating 2018 would push back the earliest record of the virus in public data.
- Check country of origin rather than submitter country, since the two disagree for roughly a quarter of records.
- Runs hitting RNA1 blocks alone are candidates for related, undescribed comovirids and worth assembling.
