## Supplementary Material 1 for "The whole-archive footprint of Arabidopsis latent virus 1": 02_prevalence_and_detection_model.py

```
#!/usr/bin/env python3
"""
ArLV1 whole-archive study — prevalence and detection-predictor model.

Reproduces:
  - Snapshot-matched denominator (A. thaliana RNA-Seq runs public <= 2023-12-31; ENA).
  - Detection prevalence with Wilson CIs, overall and by release year.
  - BioProject-clustered logistic model of detection with AGGREGATED library chemistry
    (poly-A selection / random-primed / rRNA depletion / cDNA-unspecified / targeted / other).

Inputs (paths relative to the package root, pass with --root):
  02_derived_data/footprint/S1_ref_master.tsv   (run-level positive calls)
  ENA population metadata: re-pulled live from the ENA portal API (requires network),
    OR supply a cached copy with --population <tsv> containing columns:
    run_accession, library_selection, instrument_platform, library_layout,
    first_public, study_accession

Outputs (written to --out):
  P1_prevalence_by_year.csv, P2_prevalence_summary.csv,
  Table_chemistry_raw.csv, Table_chemistry_aggregated.csv,
  Table2_detection_model_aggregated.csv

Dependencies: numpy, scipy. Python 3.10+.
Author: reproducibility package for the ArLV1 archive study.
"""
import argparse, csv, os, sys, math, urllib.parse, urllib.request
from collections import defaultdict, Counter
import numpy as np
csv.field_size_limit(10**7)

ENA = "https://www.ebi.ac.uk/ena/portal/api/search"
QUERY = 'tax_eq(3702) AND library_strategy="RNA-Seq" AND first_public<=2023-12-31'
FIELDS = "run_accession,library_selection,instrument_platform,library_layout,first_public,study_accession"

# ---- library_selection -> strategy aggregation (see manuscript Methods) ----
AGG = {
 'Oligo-dT':'polyA_selection','PolyA':'polyA_selection','cDNA_oligo_dT':'polyA_selection',
 'RANDOM':'random_primed','RANDOM PCR':'random_primed','cDNA_randomPriming':'random_primed',
 'Inverse rRNA':'rRNA_depletion','Inverse rRNA selection':'rRNA_depletion',
 'cDNA':'cDNA_unspecified',
 'PCR':'targeted','RT-PCR':'targeted','RACE':'targeted','Hybrid Selection':'targeted',
}
def chem(s): return AGG.get(s, 'other')

def wilson(k, n, z=1.96):
    if n == 0: return (0.0, 0.0, 0.0)
    p = k/n; d = 1 + z*z/n
    c = (p + z*z/(2*n))/d
    h = z*math.sqrt(p*(1-p)/n + z*z/(4*n*n))/d
    return p, c-h, c+h

def fetch_population(path=None):
    if path:
        return list(csv.DictReader(open(path), delimiter='\t'))
    url = f"{ENA}?result=read_run&query={urllib.parse.quote(QUERY)}&fields={FIELDS}&format=tsv&limit=0"
    sys.stderr.write("Fetching ENA population (may take ~1 min)...\n")
    data = urllib.request.urlopen(url, timeout=300).read().decode()
    rows = list(csv.DictReader(data.splitlines(), delimiter='\t'))
    return rows

def main():
    ap = argparse.ArgumentParser()
    ap.add_argument('--root', default='.')
    ap.add_argument('--population', default=None, help='cached ENA population tsv (else fetched live)')
    ap.add_argument('--out', default='prevalence_detection_out')
    a = ap.parse_args()
    os.makedirs(a.out, exist_ok=True)

    master = list(csv.DictReader(
        open(os.path.join(a.root, '02_derived_data/footprint/S1_ref_master.tsv')), delimiter='\t'))
    POS = set(x['run'] for x in master
              if x['both_segments']=='1' and x['organism']=='Arabidopsis thaliana'
              and x['assay_type']=='RNA-Seq')
    pop = fetch_population(a.population)
    for r in pop:
        r['y'] = 1 if r['run_accession'] in POS else 0
        r['chem'] = chem(r['library_selection'])
    N = len(pop); K = sum(r['y'] for r in pop); base = K/N

    # ---- prevalence summary + by year ----
    p, lo, hi = wilson(K, N)
    with open(os.path.join(a.out,'P2_prevalence_summary.csv'),'w',newline='') as f:
        w=csv.writer(f); w.writerow(['metric','value'])
        for k,v in [('positive_runs',K),('denominator_runs',N),
                    ('prevalence_pct',round(100*p,3)),('ci95_lo_pct',round(100*lo,3)),
                    ('ci95_hi_pct',round(100*hi,3))]:
            w.writerow([k,v])
    yr_pos=Counter(); yr_tot=Counter()
    for r in pop:
        y=r['first_public'][:4]
        if y.isdigit(): yr_tot[int(y)]+=1; yr_pos[int(y)]+=r['y']
    with open(os.path.join(a.out,'P1_prevalence_by_year.csv'),'w',newline='') as f:
        w=csv.writer(f); w.writerow(['year','positives','denominator_runs','prevalence_pct','ci_lo_pct','ci_hi_pct'])
        for y in sorted(yr_tot):
            pp,l,h=wilson(yr_pos[y],yr_tot[y])
            w.writerow([y,yr_pos[y],yr_tot[y],round(100*pp,3),round(100*l,3),round(100*h,3)])

    # ---- chemistry rate tables (raw + aggregated) ----
    def rate_table(keyf, fname, label):
        d=defaultdict(lambda:[0,0]); proj=defaultdict(set)
        for r in pop:
            k=keyf(r); d[k][1]+=1; d[k][0]+=r['y']
            if r['y']: proj[k].add(r['study_accession'])
        rows=sorted(([k,a_,t,100*a_/t,(a_/t)/base,len(proj[k])] for k,(a_,t) in d.items()),
                    key=lambda x:-x[4])
        with open(os.path.join(a.out,fname),'w',newline='') as f:
            w=csv.writer(f); w.writerow([label,'n_pos','n_total','pos_rate_pct','enrichment_vs_baseline','n_pos_bioprojects'])
            for k,a_,t,rt,en,pj in rows: w.writerow([k,a_,t,round(rt,3),round(en,3),pj])
        return rows
    rate_table(lambda r:r['library_selection'],'Table_chemistry_raw.csv','library_selection_raw')
    rate_table(lambda r:r['chem'],'Table_chemistry_aggregated.csv','chemistry_group')

    # ---- BioProject-clustered logistic model (aggregated chemistry) ----
    chems=['cDNA_unspecified','random_primed','rRNA_depletion','targeted','other']  # ref = polyA_selection
    names=['intercept']+[f'chem:{c}' for c in chems]+['plat:OTHER','layout:SINGLE','year_c']
    X=[];y=[];g=[]
    for r in pop:
        yr=r['first_public'][:4]; lay=r['library_layout']
        if not yr.isdigit() or lay not in ('PAIRED','SINGLE'): continue
        row=[1.0]+[1.0 if r['chem']==c else 0.0 for c in chems]+\
            [1.0 if r['instrument_platform']!='ILLUMINA' else 0.0,
             1.0 if lay=='SINGLE' else 0.0, float(int(yr)-2018)]
        X.append(row); y.append(float(r['y'])); g.append(r['study_accession'])
    X=np.array(X); y=np.array(y); g=np.array(g)
    b=np.zeros(X.shape[1])
    for _ in range(200):                                  # IRLS
        p_=1/(1+np.exp(-(X@b))); W=p_*(1-p_)
        b1=b+np.linalg.solve((X*W[:,None]).T@X+1e-9*np.eye(len(b)), X.T@(y-p_))
        if np.max(np.abs(b1-b))<1e-10: b=b1; break
        b=b1
    p_=1/(1+np.exp(-(X@b))); W=p_*(1-p_); Hinv=np.linalg.inv((X*W[:,None]).T@X)
    resid=(y-p_)[:,None]*X; meat=np.zeros((X.shape[1],)*2); gi=defaultdict(list)
    for i,gg in enumerate(g): gi[gg].append(i)
    for gg,idx in gi.items():                             # cluster-robust sandwich
        s=resid[idx].sum(0)[:,None]; meat+=s@s.T
    se=np.sqrt(np.diag(Hinv@meat@Hinv))
    from math import erf
    pv=lambda z: 2*(1-0.5*(1+erf(abs(z)/math.sqrt(2))))
    with open(os.path.join(a.out,'Table2_detection_model_aggregated.csv'),'w',newline='') as f:
        w=csv.writer(f); w.writerow(['term','OR','ci_lo','ci_hi','p'])
        for i,nm in enumerate(names):
            if nm=='intercept': continue
            w.writerow([nm, round(math.exp(b[i]),3), round(math.exp(b[i]-1.96*se[i]),3),
                        round(math.exp(b[i]+1.96*se[i]),3), f'{pv(b[i]/se[i]):.2e}'])
    sys.stderr.write(f"Done. N={N} positives={K} prevalence={100*p:.2f}% "
                     f"(95% CI {100*lo:.2f}-{100*hi:.2f}); clusters={len(gi)}\n")

if __name__ == '__main__':
    main()
```
