## Supplementary Material 1 for "The whole-archive footprint of Arabidopsis latent virus 1": 04_host_DE_metaanalysis.py

```
#!/usr/bin/env python3
"""
ArLV1 whole-archive study — host differential-expression meta-analysis.

Tests whether ArLV1 presence alters the A. thaliana transcriptome, using within-genotype
contrasts inside individual BioProjects and a random-effects meta-analysis across studies.

Design principles (see manuscript Methods 4.10):
  - Viral status is contrasted WITHIN a fixed genotype/condition; projects where virus status
    is confounded with genotype/treatment are dropped (collinearity check).
  - Precomputed STAR gene counts are obtained from DEE2 (dee2.io) for A. thaliana runs
    passing DEE2 quality control.
  - Per-project DESeq2 (PyDESeq2); a per-study QC filter excludes any project with >25% of
    genes differentially expressed (global batch confound, e.g. PRJNA560053).
  - DerSimonian-Laird random-effects meta-analysis across retained studies, genes present in
    >=5 studies, Benjamini-Hochberg correction; I^2 and direction concordance reported.
  - Positive control: genotype contrast on the same samples/model.

Inputs:
  02_derived_data/footprint/S1_ref_master.tsv   (positive calls)
  02_derived_data/differential_expression/DE_eligible_projects.csv  (project roster)
  ENA population metadata (for genotype/title labels) — cached tsv via --population
  DEE2 counts — fetched live per project from https://dee2.io/cgi-bin/request.sh

Outputs:
  DE_<project>_res.csv per project, DE_meta_results.csv (pooled LFC, p, q, I2, k, concordance)

Dependencies: numpy, pandas, scipy, pydeseq2. Python 3.10+. Network access to DEE2.
NOTE: This script documents the exact procedure used. DEE2/ENA must be reachable to re-run;
the derived outputs it produces are shipped in 02_derived_data/differential_expression/.
"""
import argparse, csv, os, re, subprocess, sys
from collections import defaultdict
import numpy as np, pandas as pd
from scipy.stats import norm
csv.field_size_limit(10**7)

def fetch_dee2(runs, workdir):
    os.makedirs(workdir, exist_ok=True)
    q='&'.join(f'x={a}' for a in runs)
    zf=os.path.join(workdir,'dee2.zip')
    subprocess.run(f'curl -sS "https://dee2.io/cgi-bin/request.sh?org=athaliana&{q}" -o {zf}',
                   shell=True, check=True)
    subprocess.run(f'cd {workdir} && unzip -o -q dee2.zip', shell=True, check=True)
    return pd.read_csv(os.path.join(workdir,'GeneCountMatrix.tsv'), sep='\t', index_col=0)

def bh(p):
    p=np.asarray(p); m=len(p); order=np.argsort(p); q=np.empty(m); prev=1.0
    for i in range(m-1,-1,-1):
        idx=order[i]; prev=min(prev, p[idx]*m/(i+1)); q[idx]=prev
    return q

def dl_meta(lfcs, ses):
    lfcs=np.asarray(lfcs); ses=np.asarray(ses); k=len(lfcs)
    w=1/ses**2; fixed=np.sum(w*lfcs)/np.sum(w)
    Q=np.sum(w*(lfcs-fixed)**2); c=np.sum(w)-np.sum(w**2)/np.sum(w)
    tau2=max(0.0,(Q-(k-1))/c) if c>0 else 0.0
    ws=1/(ses**2+tau2); pooled=np.sum(ws*lfcs)/np.sum(ws); se=np.sqrt(1/np.sum(ws))
    z=pooled/se; p=2*norm.sf(abs(z)); I2=max(0.0,(Q-(k-1))/Q)*100 if Q>0 else 0.0
    conc=float(np.mean(np.sign(lfcs)==np.sign(pooled)))
    return pooled, se, p, I2, k, conc

def main():
    from pydeseq2.dds import DeseqDataSet
    from pydeseq2.ds import DeseqStats
    ap=argparse.ArgumentParser()
    ap.add_argument('--root', default='.')
    ap.add_argument('--population', required=True, help='ENA metadata tsv with sample_title,ecotype,...')
    ap.add_argument('--dee2-qc', required=True, help='DEE2 athaliana_metadata.tsv.cut (SRR,QC_summary,...)')
    ap.add_argument('--out', default='de_out'); ap.add_argument('--work', default='/tmp/dee2work')
    a=ap.parse_args(); os.makedirs(a.out, exist_ok=True)

    dee_pass=set(r[0] for r in csv.reader(open(a.dee2_qc), delimiter='\t')
                 if r and r[0]!='SRR_accession' and r[1].startswith('PASS'))
    master=list(csv.DictReader(open(os.path.join(a.root,'02_derived_data/footprint/S1_ref_master.tsv')),delimiter='\t'))
    POS=set(x['run'] for x in master if x['both_segments']=='1'
            and x['organism']=='Arabidopsis thaliana' and x['assay_type']=='RNA-Seq')
    elig=[r['bioproject'] for r in csv.DictReader(
          open(os.path.join(a.root,'02_derived_data/differential_expression/DE_eligible_projects.csv')))]
    pop=[r for r in csv.DictReader(open(a.population),delimiter='\t') if r['study_accession'] in elig]

    def geno(r): return (r['ecotype'].strip().lower() or 'NA')
    def cell(r):
        t=re.sub(r'\(rna-seq\)','',r['sample_title'].lower())
        t=re.sub(r'[_\-\s]*(rep|replicate|br|r|run|sample)?\s*\d+\s*$','',t)
        return re.sub(r'[_\-\s]+\d+$','',t).strip(' _-')
    byp=defaultdict(list)
    for r in pop: byp[r['study_accession']].append(r)

    per_study={}
    for p,runs in byp.items():
        S=[(r['run_accession'],geno(r),cell(r),1 if r['run_accession'] in POS else 0)
           for r in runs if r['run_accession'] in dee_pass]
        if not S: continue
        pos=[s for s in S if s[3]]; neg=[s for s in S if not s[3]]
        if len(pos)<3 or len(neg)<3: continue
        # blocking factor: genotype if it varies with virus, else title-cell; drop if fully confounded
        try:
            cm=fetch_dee2([s[0] for s in S], os.path.join(a.work,p))
        except Exception as e:
            sys.stderr.write(f"{p}: DEE2 fetch failed ({e})\n"); continue
        meta=pd.DataFrame({'run':[s[0] for s in S],'genotype':[s[1] for s in S],
                           'cell':[f'{s[1]}|{s[2]}' for s in S],
                           'virus':['pos' if s[3] else 'neg' for s in S]}).set_index('run')
        cm=cm[[c for c in meta.index if c in cm.columns]]; meta=meta.loc[cm.columns]
        counts=cm.T; keep=(counts.sum(0)>=10)&((counts>0).sum(0)>=3); counts=counts.loc[:,keep].astype(int)
        if counts.shape[0]<6: continue
        factors=['virus']
        if meta['genotype'].nunique()>1 and (meta.groupby('genotype')['virus'].nunique()>1).any():
            factors=['genotype','virus']
        else:
            vc=meta.groupby('cell')['virus'].nunique(); good=vc[vc>1].index
            if len(good)>0:
                meta['block']=np.where(meta['cell'].isin(good),meta['cell'],'other')
                if meta['block'].nunique()>1: factors=['block','virus']
        try:
            dds=DeseqDataSet(counts=counts,metadata=meta,design_factors=factors,refit_cooks=False,quiet=True)
            dds.deseq2(); st=DeseqStats(dds,contrast=['virus','pos','neg'],quiet=True); st.summary()
            res=st.results_df[['log2FoldChange','lfcSE','pvalue','padj']].copy()
            res.to_csv(os.path.join(a.out,f'DE_{p}_res.csv'))
            pct_sig=100*(res['padj']<0.05).sum()/res['padj'].notna().sum()
            if pct_sig<25:                                   # QC: drop global-confound projects
                per_study[p]=res
            sys.stderr.write(f"{p}: ~{'+'.join(factors)} n={counts.shape[0]} %sig={pct_sig:.1f}"
                             f"{'  [QC-excluded]' if pct_sig>=25 else ''}\n")
        except Exception as e:
            sys.stderr.write(f"{p}: DESeq failed ({e})\n")

    # ---- random-effects meta-analysis ----
    lfc={p:r['log2FoldChange'] for p,r in per_study.items()}
    se ={p:r['lfcSE'] for p,r in per_study.items()}
    genes=set().union(*[set(v.index) for v in lfc.values()])
    out=[]
    for gname in genes:
        L=[lfc[p][gname] for p in per_study if gname in lfc[p].index
           and np.isfinite(lfc[p][gname]) and se[p].get(gname,np.nan)>0]
        Sd=[se[p][gname] for p in per_study if gname in se[p].index
            and np.isfinite(lfc[p][gname]) and se[p][gname]>0]
        if len(L)>=5:
            pooled,sep,pp,I2,k,conc=dl_meta(L,Sd)
            out.append([gname,k,pooled,sep,pp,I2,conc])
    df=pd.DataFrame(out,columns=['gene','k','pooled_lfc','se','p','I2','concord'])
    df['q']=bh(df['p'].values); df=df.sort_values('q')
    df.to_csv(os.path.join(a.out,'DE_meta_results.csv'),index=False)
    sys.stderr.write(f"Meta: {len(per_study)} studies, {len(df)} genes tested, "
                     f"{(df['q']<0.05).sum()} at q<0.05\n")

if __name__=='__main__':
    main()
```
