## Supplementary Material 1 for "The whole-archive footprint of Arabidopsis latent virus 1": logan_pipeline.py

```
#!/usr/bin/env python3
"""
Strain-aware Logan/SRA processing pipeline for the ArLV1 whole-SRA study.

Processes one strain's six Logan block TSVs (RNA1 x3, RNA2 x3) into a run-level
master table with a coverage-graded confidence tier, then merges strains into a
strain-resolved footprint.

Design notes grounded in Logan mechanics (docs.logan-search.org):
- Logan-Search = kmindex, k=31, over assembled SRA unitigs. kmer_coverage is the
  fraction of the query's 31-mers found exactly in a sample.
- ANI_estimation = kmer_coverage**(1/31) (Mash-screen). It is redundant with
  kmer_coverage, so this pipeline uses kmer_coverage as the sole continuous metric.
- Default threshold 0.25 kmer_coverage <=> detection-identity floor 0.25**(1/31)=95.63%.
  Two strains >4.4% apart occupy disjoint 31-mer islands; hits are strain-specific.

Usage:
    from logan_pipeline from pathlib import Path
import process_strain, combine_strains
    m1 = process_strain('S1_ref',  {'rna1-1':..., ...}, outdir='S1')
    m2 = process_strain('S2_div',  {...}, outdir='S2')     # when S2 arrives
    combine_strains({'S1_ref':m1, 'S2_div':m2}, outdir='combined')
"""
import csv, os
from collections import defaultdict, Counter
csv.field_size_limit(10**7)

# Canonical block roles (edit if S2 blocks are cut differently)
BLOCK_ROLE = {
    'rna1-1': ('RNA1', 'protease-cofactor/helicase'),
    'rna1-2': ('RNA1', 'helicase/VPg (2nd-best specific)'),
    'rna1-3': ('RNA1', 'RdRp 3prime (conserved -> divergent-relative risk)'),
    'rna2-1': ('RNA2', '5prime short (weak, 492 nt)'),
    'rna2-2': ('RNA2', 'movement protein'),
    'rna2-3': ('RNA2', 'coat protein (most specific, best first test)'),
}
META_KEEP = ['organism','assay_type','librarysource','libraryselection','platform','instrument',
             'librarylayout','avgspotlen','mbases','center_name','bioproject','biosample','sra_study',
             'sample_name','tissue_text','bto_id','releasedate','collection_date_sam',
             'longitude','latitude','selected_location','locations','biosamplemodel_sam',
             'unitigs_sumlen','contigs_sumlen','bioproject_title']

def _seg_blocks(blocks, seg):
    return [b for b in blocks if BLOCK_ROLE[b][0]==seg]

def process_strain(strain, files, outdir):
    """files: dict block_key -> path (block_key in BLOCK_ROLE). Returns list of run dicts."""
    os.makedirs(outdir, exist_ok=True)
    runs = {}
    for bkey, path in files.items():
        with open(path) as fh:
            r=csv.reader(fh,delimiter='\t'); hdr=next(r); ix={n:i for i,n in enumerate(hdr)}
            for row in r:
                rid=row[ix['ID']]
                d=runs.setdefault(rid, {'blocks':{}, 'meta':{}})
                d['blocks'][bkey]=float(row[ix['kmer_coverage']])
                for c in hdr:
                    v=row[ix[c]].strip()
                    if v and v not in ('NA','N/A','none','None','null') and c not in d['meta']:
                        d['meta'][c]=v
    rows=[]
    for rid,d in runs.items():
        b=d['blocks']
        r1=_seg_blocks(b,'RNA1'); r2=_seg_blocks(b,'RNA2')
        r1n,r2n=len(r1),len(r2)
        r1kc=max((b[x] for x in r1), default=0.0)
        r2kc=max((b[x] for x in r2), default=0.0)
        has_coat = 'rna2-3' in b
        both = r1n>=1 and r2n>=1
        if both and r1n>=2 and r2n>=2: tier='A1_fullish'
        elif both:                     tier='A2_both'
        elif r2n>=1 and has_coat:      tier='B_coat_only'
        elif r2n>=1:                   tier='B_rna2_only'
        elif r1n>=1:                   tier='C_rna1_only'
        else:                          tier='X'
        rows.append({'run':rid,'strain':strain,'n_rna1':r1n,'n_rna2':r2n,
                     'rna1_maxkc':r1kc,'rna2_maxkc':r2kc,'min_seg_kc':min(r1kc,r2kc),
                     'has_coat':int(has_coat),'both_segments':int(both),'tier':tier,
                     **{c:d['meta'].get(c,'') for c in META_KEEP}})
    # write master
    cols=['run','strain','n_rna1','n_rna2','rna1_maxkc','rna2_maxkc','min_seg_kc',
          'has_coat','both_segments','tier']+META_KEEP
    with open(os.path.join(outdir,f'{strain}_master.tsv'),'w',newline='') as out:
        w=csv.DictWriter(out,fieldnames=cols,delimiter='\t',extrasaction='ignore'); w.writeheader()
        for r in rows: w.writerow(r)
    tc=Counter(r['tier'] for r in rows)
    print(f"[{strain}] runs={len(rows)}  both-seg={sum(1 for r in rows if r['both_segments'])}"
          f"  tiers={dict(tc)}")
    return rows

def combine_strains(masters, outdir):
    """masters: dict strain -> rows (from process_strain). Builds strain-resolved footprint."""
    os.makedirs(outdir, exist_ok=True)
    by_run=defaultdict(dict)
    for strain,rows in masters.items():
        for r in rows: by_run[r['run']][strain]=r
    strains=list(masters.keys())
    out=[]
    for run,perstrain in by_run.items():
        rec={'run':run}
        present=[]
        for s in strains:
            r=perstrain.get(s)
            rec[f'{s}_tier']=r['tier'] if r else ''
            rec[f'{s}_both']=r['both_segments'] if r else 0
            rec[f'{s}_maxkc']=max(r['rna1_maxkc'],r['rna2_maxkc']) if r else 0.0
            if r: present.append(s)
        # strain category by BOTH-segment membership (primary), else any-hit membership
        both_in=[s for s in strains if perstrain.get(s) and perstrain[s]['both_segments']]
        any_in =[s for s in strains if perstrain.get(s)]
        rec['both_strains']=';'.join(both_in) if both_in else ''
        rec['any_strains']=';'.join(any_in)
        if len(both_in)>=2: rec['category']='both_strains'
        elif len(both_in)==1: rec['category']=f'{both_in[0]}_only'
        elif len(any_in)>=1: rec['category']='single_segment_only'
        else: rec['category']='none'
        # carry organism/geo/date from whichever strain has it
        for c in ['organism','bioproject','biosample','releasedate','assay_type','platform',
                  'libraryselection','latitude','longitude','selected_location','tissue_text']:
            rec[c]=next((perstrain[s].get(c) for s in strains if perstrain.get(s) and perstrain[s].get(c)),'')
        out.append(rec)
    cols=['run']+[f'{s}_tier' for s in strains]+[f'{s}_both' for s in strains]+\
         [f'{s}_maxkc' for s in strains]+['both_strains','any_strains','category',
          'organism','bioproject','biosample','releasedate','assay_type','platform',
          'libraryselection','latitude','longitude','selected_location','tissue_text']
    with open(os.path.join(outdir,'strain_resolved_footprint.tsv'),'w',newline='') as f:
        w=csv.DictWriter(f,fieldnames=cols,delimiter='\t',extrasaction='ignore'); w.writeheader()
        for r in out: w.writerow(r)
    print(f"[combined] union runs={len(out)}  categories={dict(Counter(r['category'] for r in out))}")
    return out

if __name__=='__main__':
    up=str(Path(__file__).resolve().parent.parent/'00_inputs')
    S1={k:f'{up}/{k}.tsv' for k in BLOCK_ROLE}
    m1=process_strain('S1_ref', S1, outdir=str(Path(__file__).resolve().parent.parent/'02_derived_data'/'footprint'))
```
