## Supplementary Material 1 for "The whole-archive footprint of Arabidopsis latent virus 1": README.md

# Figure assets

`world_110m.geojson` — country outlines used as the basemap of Figures 5a and
5b. Derived from Natural Earth, 1:110m Cultural Vectors, `ne_110m_admin_0_countries`
(public domain, https://www.naturalearthdata.com/), reduced to the fields
`ADMIN`, `ADM0_A3` and `CONTINENT`. Geometry only: it carries no study data.
