## Supplementary Material 1 for "The whole-archive footprint of Arabidopsis latent virus 1": build_figures.sh

```
#!/usr/bin/env bash
# Rebuilds the ten figures of the ArLV1 study as PNG (400 dpi) and PDF.
#
# Every script reads only the tables shipped in 02_derived_data/ (plus the
# public-domain country outlines in 03_figures/assets/), resolving paths
# relative to its own location, so this script can be run from anywhere.
#
# Requirements: python >= 3.10, numpy, pandas, matplotlib, geopandas.
# Optional: adjustText (label repulsion in Fig 4 and Fig 5b; the scripts fall
# back to deterministic offsets when it is absent).
set -euo pipefail
cd "$(dirname "$0")"

for f in fig01_prevalence_concentration.py \
         fig02_library_chemistry.py \
         fig03_tissue_developmental_tropism.py \
         fig04_accession_seedstock.py \
         fig05a_detection_by_submitter_country.py \
         fig05b_detection_by_accession_origin.py \
         fig06_genome_breadth_titre.py \
         fig07_host_DE_metaanalysis.py \
         figS1_tropism_anatomy.py \
         figS2_DE_pilot.py ; do
    echo "== $f"
    python3 "$f"
done
echo "all figures rebuilt"
```
