## Supplementary Material 1 for "The whole-archive footprint of Arabidopsis latent virus 1": fig01_prevalence_concentration.py

```
#!/usr/bin/env python3
"""
Figure 1 - Concentration of ArLV1-positive libraries across BioProjects.

Panel a: cumulative share of all ArLV1-positive A. thaliana RNA-seq libraries
         over BioProjects ranked by number of positives.
Panel b: number of positive libraries in the ten largest contributing projects.

Input (shipped): 02_derived_data/footprint/ArLV1_master.tsv
    Positive set = both_segments == 1, organism "Arabidopsis thaliana",
    assay_type "RNA-Seq"  (2,625 runs in 105 BioProject groups), i.e. the same
    definition used throughout the manuscript.

In-plot callouts present in the previous version ("top 10 projects = 69%",
"largest project = 47% of positives (1001 Genomes, PRJNA319904)") were removed;
those statements belong in the legend.
"""
import pandas as pd
import matplotlib.pyplot as plt

from style import C, FS_ANNOT, derived, finish, panel_letter, style_axes

master = pd.read_csv(derived("footprint", "ArLV1_master.tsv"), sep="\t", low_memory=False)
pos = master[(master["both_segments"] == 1)
             & (master["organism"] == "Arabidopsis thaliana")
             & (master["assay_type"] == "RNA-Seq")]

# NaN BioProject kept as its own group, as in the manuscript's 105-project count
sizes = pos["bioproject"].value_counts(dropna=False).sort_values(ascending=False)
cum = 100.0 * sizes.cumsum() / sizes.sum()
rank = range(1, len(sizes) + 1)

print(f"positives={sizes.sum()}  projects={len(sizes)}  "
      f"largest={100*sizes.iloc[0]/sizes.sum():.1f}%  top10={cum.iloc[9]:.1f}%")

fig, axes = plt.subplots(1, 2, figsize=(10.6, 4.2),
                         gridspec_kw=dict(width_ratios=[1.35, 1], wspace=0.33))

# ------------------------------------------------------------------ panel a
ax = axes[0]
ax.fill_between(list(rank), 0, cum.values, color=C["positive"], alpha=0.14, zorder=1)
ax.plot(list(rank), cum.values, color=C["positive"], lw=2.2, zorder=3)
ax.set_xlim(0, len(sizes) + 1)
ax.set_ylim(0, 102)
style_axes(ax,
           xlabel="BioProjects ranked by number of positive libraries",
           ylabel="cumulative share of positive libraries (%)",
           title="Half of all positives come from one BioProject",
           grid="y")
panel_letter(ax, "a")

# ------------------------------------------------------------------ panel b
ax = axes[1]
top = sizes.head(10)
labels = [("unassigned" if pd.isna(i) else str(i)) for i in top.index][::-1]
vals = top.values[::-1]
ax.barh(range(len(vals)), vals, color=C["positive"], height=0.72, zorder=2)
ax.set_yticks(range(len(vals)))
ax.set_yticklabels(labels)
for i, v in enumerate(vals):                 # one rule: value outside the bar end
    ax.text(v + max(vals) * 0.015, i, f"{v:,}", va="center", ha="left",
            fontsize=FS_ANNOT, color=C["text"])
ax.set_xlim(0, max(vals) * 1.18)
style_axes(ax,
           xlabel="positive libraries (n)",
           title="The ten largest contributing BioProjects",
           grid="x")
panel_letter(ax, "b", x=-0.42)

fig.subplots_adjust(left=0.085, right=0.985, top=0.86, bottom=0.14)
finish(fig, "Fig1_prevalence_concentration")
```
