## Supplementary Material 1 for "The whole-archive footprint of Arabidopsis latent virus 1": fig02_library_chemistry.py

```
#!/usr/bin/env python3
"""
Figure 2 - ArLV1 detection rate by library preparation chemistry.

Panel a: detection rate by aggregated preparation strategy.
Panel b: detection rate by the raw SRA library-selection codes that make up the
         random-primed, poly-A and cDNA groups.

Inputs (shipped):
    02_derived_data/prevalence_detection/Table_chemistry_aggregated.csv
    02_derived_data/prevalence_detection/Table_chemistry_raw.csv
    02_derived_data/prevalence_detection/P2_prevalence_summary.csv  (baseline)

Defects fixed relative to the previous version:
  * the red "baseline 2.60%" annotation overprinted the panel title; the
    baseline is now a dashed reference line identified in the legend;
  * both panels now share one x-scale (same quantity, same axis);
  * one data-label rule per panel - every label sits outside the bar end.
"""
import pandas as pd
import matplotlib.pyplot as plt
from matplotlib.lines import Line2D
from matplotlib.patches import Patch

from style import C, SEQ, FS_ANNOT, derived, finish, panel_letter, style_axes

agg = pd.read_csv(derived("prevalence_detection", "Table_chemistry_aggregated.csv"))
raw = pd.read_csv(derived("prevalence_detection", "Table_chemistry_raw.csv"))
summary = pd.read_csv(derived("prevalence_detection", "P2_prevalence_summary.csv"))
baseline = float(summary.loc[summary["metric"] == "prevalence_pct", "value"].iloc[0])

PRETTY = {
    "cDNA_unspecified": "cDNA (unspecified)",
    "random_primed": "random-primed",
    "polyA_selection": "poly-A selection",
    "rRNA_depletion": "rRNA depletion",
    "targeted": "targeted (PCR)",
    "other": "other / unspecified",
}
GROUP_COLOUR = {
    "random_primed": C["positive"],
    "polyA_selection": C["support"],
    "cDNA_unspecified": C["warm"],
    "rRNA_depletion": C["accent2"],
    "targeted": C["accent"],
    "other": C["negative"],
}

# panel b keeps the raw codes of the three groups that the text contrasts
raw_b = raw[raw["aggregated_group"].isin(["random_primed", "polyA_selection",
                                          "cDNA_unspecified"])]
RAW_CODES = ["RANDOM PCR", "RANDOM", "PolyA", "Oligo-dT", "cDNA"]
raw_b = raw_b[raw_b["library_selection_raw"].isin(RAW_CODES)].sort_values("pos_rate_pct")

XMAX = max(agg["pos_rate_pct"].max(), raw_b["pos_rate_pct"].max()) * 1.32

fig, axes = plt.subplots(1, 2, figsize=(11.4, 4.3), gridspec_kw=dict(wspace=0.46))

# ------------------------------------------------------------------ panel a
ax = axes[0]
d = agg.sort_values("pos_rate_pct")
bars = ax.barh(range(len(d)), d["pos_rate_pct"], height=0.70, zorder=3,
               color=plt.get_cmap(SEQ)(d["n_pos_bioprojects"] / agg["n_pos_bioprojects"].max()))
ax.set_yticks(range(len(d)))
ax.set_yticklabels([PRETTY.get(g, g) for g in d["chemistry_group"]])
for i, r in enumerate(d.itertuples()):
    ax.text(r.pos_rate_pct + XMAX * 0.012, i,
            f"{r.n_pos_bioprojects} proj \u00b7 n={r.n_total:,}",
            va="center", ha="left", fontsize=FS_ANNOT, color=C["text"],
            bbox=dict(boxstyle="round,pad=0.12", fc="white", ec="none", alpha=0.85))
ax.axvline(baseline, ls="--", lw=1.2, color=C["rule"], zorder=4)
ax.set_xlim(0, XMAX)
style_axes(ax, xlabel="ArLV1-positive libraries (%)",
           title="Detection rate by preparation strategy", grid="x")
ax.legend(handles=[Line2D([], [], ls="--", lw=1.2, color=C["rule"],
                          label=f"archive baseline {baseline:.2f}%")],
          loc="lower right", frameon=False)
sm = plt.cm.ScalarMappable(cmap=SEQ,
                           norm=plt.Normalize(0, agg["n_pos_bioprojects"].max()))
cb = fig.colorbar(sm, ax=ax, fraction=0.045, pad=0.025)
cb.set_label("contributing positive BioProjects", fontsize=FS_ANNOT)
cb.ax.tick_params(labelsize=FS_ANNOT)
panel_letter(ax, "a", x=-0.36)

# ------------------------------------------------------------------ panel b
ax = axes[1]
ax.barh(range(len(raw_b)), raw_b["pos_rate_pct"], height=0.70, zorder=3,
        color=[GROUP_COLOUR[g] for g in raw_b["aggregated_group"]])
ax.set_yticks(range(len(raw_b)))
ax.set_yticklabels(raw_b["library_selection_raw"])
for i, r in enumerate(raw_b.itertuples()):
    ax.text(r.pos_rate_pct + XMAX * 0.012, i,
            f"{r.n_pos_bioprojects} proj \u00b7 n={r.n_total:,}",
            va="center", ha="left", fontsize=FS_ANNOT, color=C["text"],
            bbox=dict(boxstyle="round,pad=0.12", fc="white", ec="none", alpha=0.85))
ax.axvline(baseline, ls="--", lw=1.2, color=C["rule"], zorder=4)
ax.set_xlim(0, XMAX)
style_axes(ax, xlabel="ArLV1-positive libraries (%)",
           title="Detection rate by raw SRA library-selection code", grid="x")
ax.legend(handles=[Patch(color=GROUP_COLOUR[g], label=PRETTY[g])
                   for g in ["random_primed", "polyA_selection", "cDNA_unspecified"]]
                  + [Line2D([], [], ls="--", lw=1.2, color=C["rule"],
                            label=f"archive baseline {baseline:.2f}%")],
          title="aggregated group", loc="lower right", frameon=False)
panel_letter(ax, "b", x=-0.30)

fig.subplots_adjust(left=0.135, right=0.975, top=0.85, bottom=0.14)
finish(fig, "Fig2_library_chemistry")
```
