## Supplementary Material 1 for "The whole-archive footprint of Arabidopsis latent virus 1": fig03_tissue_developmental_tropism.py

```
#!/usr/bin/env python3
"""
Figure 3 - Tissue and developmental-stage distribution of ArLV1 detection.

Panel a: log2 detection enrichment relative to the archive baseline for
         controlled-vocabulary tissue terms (biosample level).
Panel b: the same for controlled-vocabulary developmental-stage terms.

Inputs (shipped):
    02_derived_data/biogeography_host/BIO_tissue_cv.csv
    02_derived_data/biogeography_host/BIO_stage_cv.csv

Defects fixed relative to the previous version:
  * the per-category BioProject counts were printed at the marker and collided
    with the y-axis category names, producing corrupted strings such as
    "pollen0-n0p". The counts now sit in a fixed right-hand column, clear of
    every other element, with the category names untouched.
  * categories with no detection (enrichment 0, log2 undefined) are drawn at an
    explicit floor marked on the axis, in grey, instead of silently at -4.25.
  * the x-limit is extended so that no lollipop runs under the colour bar; the
    colour bar sits outside both axes.
"""
import numpy as np
import pandas as pd
import matplotlib.pyplot as plt

from style import C, SEQ, FS_ANNOT, derived, finish, panel_letter, style_axes

tissue = pd.read_csv(derived("biogeography_host", "BIO_tissue_cv.csv"))
stage = pd.read_csv(derived("biogeography_host", "BIO_stage_cv.csv"))

FLOOR = -5.3                      # plotting floor for "no detection" categories
VMAX = max(tissue["n_pos_projects"].max(), stage["n_pos_projects"].max())
cmap = plt.get_cmap(SEQ)
norm = plt.Normalize(0, VMAX)


def panel(ax, df, title, letter):
    d = df.copy()
    d["log2e"] = np.where(d["enrichment"] > 0, np.log2(d["enrichment"].where(d["enrichment"] > 0)), np.nan)
    d["plotx"] = d["log2e"].fillna(FLOOR)
    d["absent"] = d["enrichment"] == 0
    d = d.sort_values("plotx")                       # depleted at the bottom

    y = np.arange(len(d))
    ax.axvline(0, color=C["rule"], lw=0.9, zorder=2)
    for yi, r in zip(y, d.itertuples()):
        col = C["absent"] if r.absent else cmap(norm(r.n_pos_projects))
        ax.plot([0, r.plotx], [yi, yi], color=col, lw=2.6, zorder=3,
                solid_capstyle="butt")
        ax.plot([r.plotx], [yi], "o", ms=9.5, color=col, mec=C["rule"],
                mew=0.7, zorder=4)

    ax.set_yticks(y)
    ax.set_yticklabels(d["level"])
    ax.set_ylim(-0.8, len(d) - 0.2)

    # one data-label rule: BioProject counts in a fixed right-hand column
    xlo, xhi = FLOOR - 0.5, 4.3
    ax.set_xlim(xlo, xhi)
    for yi, r in zip(y, d.itertuples()):
        ax.text(xhi - 0.08, yi, f"{int(r.n_pos_projects)}", va="center", ha="right",
                fontsize=FS_ANNOT, color=C["text"])
    ax.text(xhi - 0.08, len(d) - 0.45, "BioProjects", va="bottom", ha="right",
            fontsize=FS_ANNOT, style="italic", color=C["rule"])

    ax.axvspan(xlo, FLOOR + 0.35, color=C["absent"], alpha=0.16, zorder=0, lw=0)
    ax.text(FLOOR, -0.65, "no detection", ha="center", va="center",
            fontsize=FS_ANNOT, color=C["rule"])

    ticks = [t for t in (-5, -4, -3, -2, -1, 0, 1, 2, 3) if xlo < t < xhi]
    ax.set_xticks(ticks)
    style_axes(ax, xlabel="log2 detection enrichment vs archive baseline",
               title=title, grid="x")
    panel_letter(ax, letter, x=-0.42)
    return d


fig, axes = plt.subplots(1, 2, figsize=(12.0, 4.6),
                         gridspec_kw=dict(wspace=0.52))
panel(axes[0], tissue, "Tissue (biosample level)", "a")
panel(axes[1], stage, "Developmental stage", "b")

sm = plt.cm.ScalarMappable(cmap=SEQ, norm=norm)
cax = fig.add_axes([0.945, 0.20, 0.014, 0.60])
cb = fig.colorbar(sm, cax=cax)
cb.set_label("contributing positive BioProjects", fontsize=FS_ANNOT)
cb.ax.tick_params(labelsize=FS_ANNOT)

fig.subplots_adjust(left=0.145, right=0.925, top=0.86, bottom=0.145)
finish(fig, "Fig3_tissue_developmental_tropism")
```
