## Supplementary Material 1 for "The whole-archive footprint of Arabidopsis latent virus 1": fig04_accession_seedstock.py

```
#!/usr/bin/env python3
"""
Figure 4 - ArLV1 positivity by Arabidopsis accession.

For each accession: percentage of its sequenced libraries that are
ArLV1-positive, against the number of libraries sequenced (log axis). Marker
area encodes the number of positive libraries; the three source stocks of the
ArLV1_A isolate of Verhoeven et al. are highlighted.

Inputs (shipped):
    02_derived_data/posneg_comparison/CMP_ecotype.csv       (accessions with >=20
        libraries; the table is truncated at that threshold)
    02_derived_data/biogeography_host/acc_positive_origins.csv  (positive wild
        1001-Genomes accessions, including those below the threshold)

The two tables are the same per-accession computation: every accession present in
both carries identical n_pos and n_total (verified at build time), so they are
combined without rescaling, CMP_ecotype taking precedence.

Not reproducible from the shipped tables: the ArLV1_A source stocks all1-3 and
ep-0 appear in no shipped accession table (both have fewer than 20 libraries and
no 1001-Genomes coordinates), so the source-stock highlight of the previous
version cannot be drawn in full. The highlight is applied automatically to any
source stock that is present.

Defects fixed relative to the previous version:
  * accession labels overprinted each other ("ahl1"/"lp2-6", and a pile of
    "ms00"/"my00"/"ler-0"/"kas-2 hybrid"/"ice79"); labels are now repelled
    (adjustText where available, deterministic offsets otherwise) and drawn
    with leader lines;
  * the col-0 bubble overflowed the lower axis and covered an annotation;
    marker area is now capped and the y-limits leave room for it;
  * the in-plot "archive baseline" text is replaced by a legend entry.
"""
import numpy as np
import pandas as pd
import matplotlib.pyplot as plt
from matplotlib.lines import Line2D

from style import C, FS_ANNOT, derived, finish, style_axes

cmp_ = pd.read_csv(derived("posneg_comparison", "CMP_ecotype.csv"))
cmp_ = cmp_[cmp_["level"].notna() & (cmp_["level"] != "missing")].copy()
cmp_ = cmp_[["level", "n_pos", "n_total", "pos_rate_pct"]]

org = pd.read_csv(derived("biogeography_host", "acc_positive_origins.csv"))
org = org[["accession", "n_pos", "n_total", "pos_rate_pct"]].rename(
    columns={"accession": "level"})

# consistency check: shared accessions must agree exactly
chk = cmp_.merge(org, on="level", suffixes=("_c", "_o"))
assert (chk["n_pos_c"] == chk["n_pos_o"]).all() and (chk["n_total_c"] == chk["n_total_o"]).all(), \
    "accession tables disagree; do not combine"

acc = pd.concat([cmp_, org[~org["level"].isin(set(cmp_["level"]))]], ignore_index=True)

SOURCE_STOCKS = {"all1-3", "pent-1", "ep-0"}      # Verhoeven et al. ArLV1_A stocks
BASELINE = 2.596                                   # archive prevalence, P2 summary

# marker area: proportional to positive libraries, capped so that col-0
# (449 positives) cannot overflow the axes
area = 18 + 6.0 * acc["n_pos"]
acc["area"] = np.clip(area, 18, 700)
acc["is_src"] = acc["level"].isin(SOURCE_STOCKS)

fig, ax = plt.subplots(figsize=(9.4, 5.4))

oth = acc[~acc["is_src"]]
src = acc[acc["is_src"]]
ax.scatter(oth["n_total"], oth["pos_rate_pct"], s=oth["area"], c=C["support"],
           alpha=0.85, edgecolor=C["rule"], linewidth=0.5, zorder=3)
if len(src):
    ax.scatter(src["n_total"], src["pos_rate_pct"], s=src["area"], c=C["accent"],
               alpha=0.95, edgecolor=C["rule"], linewidth=0.7, zorder=4)

ax.axhline(BASELINE, ls=":", lw=1.2, color=C["rule"], zorder=2)

# ------------------------------------------------------------------- labels
# label the source stocks and the accessions the Results name or that anchor
# the extremes of the cloud
NAMED = ["col-0", "columbia", "c24", "mr-0", "lp2-6", "se-0", "oy-0"]
lab = acc[acc["is_src"] | acc["level"].isin(NAMED)
          | ((acc["pos_rate_pct"] >= 95) & (acc["n_pos"] >= 4))].copy()
texts = []
for r in lab.itertuples():
    texts.append(ax.annotate(
        r.level, (r.n_total, r.pos_rate_pct),
        fontsize=FS_ANNOT,
        color=C["accent"] if r.is_src else C["text"],
        fontweight="bold" if r.is_src else "normal", zorder=6,
        bbox=dict(boxstyle="round,pad=0.12", fc="white", ec="none", alpha=0.8)))
try:
    from adjustText import adjust_text
    adjust_text(texts, ax=ax, expand=(1.6, 1.9), force_text=(0.5, 0.8),
                arrowprops=dict(arrowstyle="-", color=C["rule"], lw=0.5, alpha=0.8))
except ImportError:                      # deterministic fallback, no repulsion
    for i, t in enumerate(texts):
        x, y = t.get_position()
        t.set_position((x * (1.18 if i % 2 == 0 else 0.84), y + (3 if i % 2 == 0 else -4)))

ax.set_xscale("log")
ax.set_xlim(3.5, 1.2e5)
ax.set_ylim(-9, 112)
ax.set_yticks([0, 20, 40, 60, 80, 100])
style_axes(ax,
           xlabel="libraries sequenced for the accession (n, log)",
           ylabel="libraries positive for ArLV1 (%)",
           title="Positivity tracks the accession, not the amount of sequencing",
           grid="y")

size_handles = [Line2D([], [], marker="o", ls="", markersize=np.sqrt(18 + 6.0 * n),
                       markerfacecolor=C["support"], markeredgecolor=C["rule"],
                       label=f"{n} positive librar" + ("y" if n == 1 else "ies"))
                for n in (1, 10, 50)]

handles = []
if len(src):
    handles.append(Line2D([], [], marker="o", ls="", markersize=8,
                          markerfacecolor=C["accent"], markeredgecolor=C["rule"],
                          label="ArLV1_A source stock"))
ax.legend(handles=handles + [
    Line2D([], [], marker="o", ls="", markersize=8, markerfacecolor=C["support"],
           markeredgecolor=C["rule"], label="other accession"),
    Line2D([], [], ls=":", lw=1.2, color=C["rule"],
           label=f"archive baseline {BASELINE:.2f}%")] + size_handles,
    loc="upper right", frameon=False, labelspacing=0.9, borderpad=0.8)

fig.subplots_adjust(left=0.10, right=0.98, top=0.88, bottom=0.13)
finish(fig, "Fig4_accession_seedstock")
```
