## Supplementary Material 1 for "The whole-archive footprint of Arabidopsis latent virus 1": fig05a_detection_by_submitter_country.py

```
#!/usr/bin/env python3
"""
Figure 5a - ArLV1 detection by country of record (submitter / sample country).

Panel a: world choropleth of the percentage of biosamples ArLV1-positive.
Panel b: the same quantity for the European countries that carry the signal.

Solid outlines mark countries whose positives come from two or more
BioProjects; dashed outlines mark single-project countries.

Inputs:
    02_derived_data/biogeography_host/BIG_country_biosample.csv   (study data)
    03_figures/assets/world_110m.geojson  (Natural Earth 1:110m country
        outlines, public domain; geometry only, no study data)

Defects fixed relative to the previous version:
  * value labels were clipped at the panel edges (Italy, the Netherlands);
    labels are now drawn inside the visible extent, with leader-free offsets,
    and the panel extents carry a margin;
  * about a third of the canvas was empty above the maps; the extents are now
    set from the data and the two panels sit on one baseline;
  * the two subplot titles sat at different heights.
"""
import pandas as pd
import matplotlib.pyplot as plt
from matplotlib.lines import Line2D

from style import (C, SEQ, FS_ANNOT, derived, finish, map_panel_letter,
                   world_basemap)

rates = pd.read_csv(derived("biogeography_host", "BIG_country_biosample.csv"))
rates = rates[~rates["country"].isin(["missing", "not applicable", "not collected"])]

# country name in the table -> Natural Earth ADMIN
NE_NAME = {
    "usa": "United States of America",
    "united kingdom": "United Kingdom",
    "czech republic": "Czechia",
    "south korea": "South Korea",
    "cape verde": "Cabo Verde",
}
rates["admin"] = rates["country"].map(
    lambda c: NE_NAME.get(c, c.title()))

world = world_basemap()
W = world.merge(rates, left_on="ADMIN", right_on="admin", how="left")
missing = sorted(set(rates["admin"]) - set(world["ADMIN"]))
if missing:
    print(f"  note: not matched to a country polygon: {missing}")

VMAX = 20.0
EUROPE = (-11, 30, 35, 60)      # lon0, lon1, lat0, lat1
WORLD = (-170, 180, -58, 84)

# countries labelled on each panel (table name -> label anchor lon, lat)
LABEL_WORLD = {
    "usa": (-99, 40), "china": (100, 33), "japan": (146, 28),
}
LABEL_EUROPE = {
    "united kingdom": (-4.5, 54.6), "netherlands": (2.6, 52.6),
    "germany": (11.6, 50.6), "france": (1.0, 46.6), "italy": (14.0, 42.0),
    "switzerland": (7.0, 45.0), "denmark": (10.0, 57.6),
    "czech republic": (18.6, 49.0),
}


def draw(ax, extent, labels, title, title_x=0.035):
    W.plot(ax=ax, color="#EFEFEF", edgecolor="white", linewidth=0.3, zorder=1)
    has = W[W["pos_rate_pct"].notna()]
    for robust, style in ((True, dict(linestyle="-", linewidth=1.0)),
                          (False, dict(linestyle=(0, (2.5, 1.5)), linewidth=1.0))):
        sub = has[(has["n_pos_projects"] >= 2) == robust]
        if len(sub):
            sub.plot(ax=ax, column="pos_rate_pct", cmap=SEQ, vmin=0, vmax=VMAX,
                     edgecolor=C["rule"], zorder=2, **style)
    ax.set_xlim(extent[0], extent[1])
    ax.set_ylim(extent[2], extent[3])
    ax.set_axis_off()
    ax.set_title(title, fontsize=11.5, loc="left", pad=6, x=title_x)

    for key, (lon, lat) in labels.items():
        r = rates[rates["country"] == key]
        if not len(r):
            continue
        r = r.iloc[0]
        # keep the label inside the visible extent
        lon = min(max(lon, extent[0] + 0.03 * (extent[1] - extent[0])),
                  extent[1] - 0.07 * (extent[1] - extent[0]))
        lat = min(max(lat, extent[2] + 0.04 * (extent[3] - extent[2])),
                  extent[3] - 0.05 * (extent[3] - extent[2]))
        poly = W[W["country"] == key]
        tip = (poly.geometry.representative_point().iloc[0].x,
               poly.geometry.representative_point().iloc[0].y) if len(poly) else (lon, lat)
        far = abs(tip[0] - lon) > 0.045 * (extent[1] - extent[0]) or \
              abs(tip[1] - lat) > 0.055 * (extent[3] - extent[2])
        ax.annotate(f"{r.pos_rate_pct:.0f}%  n={r.n_total:,}", xy=tip, xytext=(lon, lat),
                    ha="center", va="center", fontsize=FS_ANNOT, zorder=5,
                    color=C["text"],
                    arrowprops=dict(arrowstyle="-", color=C["rule"], lw=0.6,
                                    shrinkA=1, shrinkB=1) if far else None,
                    bbox=dict(boxstyle="round,pad=0.18", fc="white", ec="none",
                              alpha=0.82))


fig = plt.figure(figsize=(12.2, 4.2))
gs = fig.add_gridspec(1, 2, width_ratios=[1.45, 1], wspace=0.04,
                      left=0.015, right=0.985, top=0.90, bottom=0.21)
ax1 = fig.add_subplot(gs[0, 0])
ax2 = fig.add_subplot(gs[0, 1])
draw(ax1, WORLD, LABEL_WORLD, "Detection by country of record, worldwide", 0.035)
draw(ax2, EUROPE, LABEL_EUROPE, "Europe", 0.055)

# shared colour bar and outline key, below the maps
cax = fig.add_axes([0.35, 0.10, 0.32, 0.034])
sm = plt.cm.ScalarMappable(cmap=SEQ, norm=plt.Normalize(0, VMAX))
cb = fig.colorbar(sm, cax=cax, orientation="horizontal")
cb.set_label("biosamples ArLV1-positive (%)", fontsize=FS_ANNOT)
cb.ax.tick_params(labelsize=FS_ANNOT)

fig.legend(handles=[
    Line2D([], [], color=C["rule"], lw=1.0, label="\u22652 positive BioProjects"),
    Line2D([], [], color=C["rule"], lw=1.0, ls=(0, (2.5, 1.5)),
           label="single positive BioProject"),
    Line2D([], [], color="#EFEFEF", lw=6, label="data present, no detection")],
    loc="lower left", bbox_to_anchor=(0.015, 0.015), frameon=False,
    fontsize=FS_ANNOT, ncol=1)

map_panel_letter(fig, ax1, "a")
map_panel_letter(fig, ax2, "b")
finish(fig, "Fig5a_detection_by_submitter_country")
```
