## Supplementary Material 1 for "The whole-archive footprint of Arabidopsis latent virus 1": fig05b_detection_by_accession_origin.py

```
#!/usr/bin/env python3
"""
Figure 5b - ArLV1-positive accessions mapped by wild collection origin.

Panel a: world map of the wild collection sites of the ArLV1-positive
         1001-Genomes accessions.
Panel b: the European part of the same distribution.
Colour: percentage of that accession's libraries positive. Marker area:
number of positive libraries.

Inputs:
    02_derived_data/biogeography_host/acc_positive_origins.csv  (study data)
    03_figures/assets/world_110m.geojson  (Natural Earth 1:110m outlines)

Defects fixed relative to the previous version:
  * "lp2-6"/"lp-0" and "an1"/"ang-0" overprinted; labels are now repelled with
    leader lines;
  * the methods sentence printed under the panels ("Wild 1001-Genomes
    accessions only ...") is removed - it belongs in the figure legend.
"""
import numpy as np
import pandas as pd
import matplotlib.pyplot as plt
from matplotlib.lines import Line2D

from style import (C, SEQ, FS_ANNOT, derived, finish, map_panel_letter,
                   world_basemap)

acc = pd.read_csv(derived("biogeography_host", "acc_positive_origins.csv"))
print(f"  {len(acc)} positive wild accessions from {acc['country'].nunique()} countries")

world = world_basemap()
WORLD = (-170, 180, -58, 84)
EUROPE = (-12, 44, 33, 65)

area = 22 + 26.0 * acc["n_pos"]


def draw(ax, extent, title, title_x, label):
    world.plot(ax=ax, color="#EFEFEF", edgecolor="white", linewidth=0.3, zorder=1)
    sc = ax.scatter(acc["lon"], acc["lat"], s=area, c=acc["pos_rate_pct"],
                    cmap=SEQ, vmin=0, vmax=100, edgecolor=C["rule"],
                    linewidth=0.5, alpha=0.92, zorder=3)
    ax.set_xlim(extent[0], extent[1])
    ax.set_ylim(extent[2], extent[3])
    ax.set_axis_off()
    ax.set_title(title, fontsize=11.5, loc="left", pad=6, x=title_x)

    if label:
        inside = acc[(acc["lon"].between(extent[0], extent[1]))
                     & (acc["lat"].between(extent[2], extent[3]))]
        named = inside.sort_values("n_pos", ascending=False).head(10)
        texts = [ax.annotate(r.accession, (r.lon, r.lat), fontsize=FS_ANNOT,
                             color=C["text"], zorder=6,
                             bbox=dict(boxstyle="round,pad=0.1", fc="white",
                                       ec="none", alpha=0.75))
                 for r in named.itertuples()]
        try:
            from adjustText import adjust_text
            adjust_text(texts, ax=ax, expand=(1.6, 1.9),
                        arrowprops=dict(arrowstyle="-", color=C["rule"],
                                        lw=0.5, alpha=0.9))
        except ImportError:
            for i, t in enumerate(texts):
                x, y = t.get_position()
                t.set_position((x + (2.0 if i % 2 == 0 else -2.0),
                                y + (1.6 if i % 2 == 0 else -1.6)))
    return sc


fig = plt.figure(figsize=(12.2, 4.6))
gs = fig.add_gridspec(1, 2, width_ratios=[1.42, 1], wspace=0.04,
                      left=0.015, right=0.985, top=0.90, bottom=0.20)
ax1 = fig.add_subplot(gs[0, 0])
ax2 = fig.add_subplot(gs[0, 1])
sc = draw(ax1, WORLD, "Collection origin of ArLV1-positive accessions", 0.035, False)
draw(ax2, EUROPE, "Europe", 0.055, True)

cax = fig.add_axes([0.35, 0.095, 0.32, 0.032])
cb = fig.colorbar(sc, cax=cax, orientation="horizontal")
cb.set_label("libraries of that accession positive (%)", fontsize=FS_ANNOT)
cb.ax.tick_params(labelsize=FS_ANNOT)

fig.legend(handles=[Line2D([], [], marker="o", ls="", markersize=np.sqrt(22 + 26.0 * n),
                           markerfacecolor=C["negative"], markeredgecolor=C["rule"],
                           label=f"{n} positive librar" + ("y" if n == 1 else "ies"))
                    for n in (1, 5, 15)],
           loc="lower left", bbox_to_anchor=(0.02, 0.01), frameon=False,
           fontsize=FS_ANNOT, labelspacing=1.1)

map_panel_letter(fig, ax1, "a")
map_panel_letter(fig, ax2, "b")
finish(fig, "Fig5b_detection_by_accession_origin")
```
