## Supplementary Material 1 for "The whole-archive footprint of Arabidopsis latent virus 1": fig06_genome_breadth_titre.py

```
#!/usr/bin/env python3
"""
Figure 6 - Genome-recovery breadth among ArLV1-positive libraries.

Panel a: cumulative distribution of minimum-segment genome breadth across all
         positive A. thaliana RNA-seq libraries, with the fragmentary
         (breadth < 0.4) and near-complete (breadth >= 0.8) ranges shaded.
Panel b: median breadth by controlled-vocabulary tissue.

Inputs (shipped):
    02_derived_data/footprint/ArLV1_master.tsv
    02_derived_data/biogeography_host/BIG_titre_by_tissue.csv

Defects fixed relative to the previous version:
  * the red / green shading pair carried meaning and is unreadable under
    red-green colour-vision deficiency; the ranges are now a CVD-safe
    orange / blue pair and each also carries a distinct hatch;
  * the in-plot callouts "fragmentary 15%" and "near-complete 61%" are removed;
    those values belong in the legend;
  * the title no longer narrates the analysis.
"""
import numpy as np
import pandas as pd
import matplotlib.pyplot as plt
from matplotlib.patches import Patch

from style import C, FS_ANNOT, derived, finish, panel_letter, style_axes

master = pd.read_csv(derived("footprint", "ArLV1_master.tsv"), sep="\t", low_memory=False)
pos = master[(master["both_segments"] == 1)
             & (master["organism"] == "Arabidopsis thaliana")
             & (master["assay_type"] == "RNA-Seq")]
breadth = pos[["rna1_maxkc", "rna2_maxkc"]].min(axis=1).sort_values().values
ecdf = 100.0 * np.arange(1, len(breadth) + 1) / len(breadth)

FRAG, NEAR = 0.4, 0.8
print(f"  n={len(breadth)}  <0.4: {100*(breadth < FRAG).mean():.1f}%  "
      f">=0.8: {100*(breadth >= NEAR).mean():.1f}%")

tissue = pd.read_csv(derived("biogeography_host", "BIG_titre_by_tissue.csv"))
tissue = tissue.sort_values("median_breadth")

fig, axes = plt.subplots(1, 2, figsize=(10.8, 4.2),
                         gridspec_kw=dict(width_ratios=[1.15, 1], wspace=0.34))

# ------------------------------------------------------------------ panel a
ax = axes[0]
ax.axvspan(0, FRAG, facecolor=C["band_low"], alpha=0.16, hatch="//",
           edgecolor=C["band_low"], lw=0, zorder=0)
ax.axvspan(NEAR, 1.0, facecolor=C["band_high"], alpha=0.16, hatch="\\\\",
           edgecolor=C["band_high"], lw=0, zorder=0)
ax.plot(breadth, ecdf, color=C["positive"], lw=2.2, zorder=3)
ax.set_xlim(0, 1.0)
ax.set_ylim(0, 102)
style_axes(ax, xlabel="minimum-segment genome breadth",
           ylabel="cumulative share of positive libraries (%)",
           title="Most positives recover a near-complete genome", grid="y")
ax.legend(handles=[Patch(facecolor=C["band_low"], alpha=0.3, hatch="//",
                         edgecolor=C["band_low"], label="fragmentary (<0.4)"),
                   Patch(facecolor=C["band_high"], alpha=0.3, hatch="\\\\",
                         edgecolor=C["band_high"], label="near-complete (\u22650.8)")],
          loc="upper left", frameon=False)
panel_letter(ax, "a")

# ------------------------------------------------------------------ panel b
ax = axes[1]
y = np.arange(len(tissue))
ax.barh(y, tissue["median_breadth"], height=0.68, color=C["positive"], zorder=3)
ax.set_yticks(y)
ax.set_yticklabels(tissue["tissue_cv"])
for yi, r in zip(y, tissue.itertuples()):
    ax.text(r.median_breadth + 0.015, yi, f"n={r.n:,}", va="center", ha="left",
            fontsize=FS_ANNOT, color=C["text"])
ax.set_xlim(0, 1.18)
ax.set_xticks([0, 0.2, 0.4, 0.6, 0.8, 1.0])
style_axes(ax, xlabel="median genome breadth",
           title="Breadth is similar across tissues", grid="x")
panel_letter(ax, "b", x=-0.36)

fig.subplots_adjust(left=0.085, right=0.985, top=0.87, bottom=0.145)
finish(fig, "Fig6_genome_breadth_titre")
```
