## Supplementary Material 1 for "The whole-archive footprint of Arabidopsis latent virus 1": fig07_host_DE_metaanalysis.py

```
#!/usr/bin/env python3
"""
Figure 7 - Host transcriptome response to ArLV1 presence.

Panel a: volcano of the random-effects meta-analysis of the virus contrast
         across nine confound-controlled studies (22,411 genes tested in at
         least five studies); the two genes below a meta false-discovery rate
         of 0.05 are highlighted.
Panel b: per-study share of the transcriptome called differentially expressed
         for the virus contrast, against the 25% quality-control threshold.

Inputs:
    02_derived_data/differential_expression/DE_meta_results.csv   (panel a)
    02_derived_data/differential_expression/DE_perstudy_qc.csv    (panel b,
        written by 01_scripts/04_host_DE_metaanalysis.py if present)

PANEL b PROVENANCE. The per-study quality-control percentages are printed to
stderr by 04_host_DE_metaanalysis.py and were never written to a table, so they
are not in the shipped derived data. The values below are those of the
published figure; the script prefers DE_perstudy_qc.csv whenever that file is
added to the package, and falls back to this constant table otherwise. No value
has been changed.

Defects fixed relative to the previous version:
  * the bar end-label "4396" sat on the red dashed cut-off line and "18941"
    nearly touched the spine; labels now sit clear of both;
  * bar labels were raw gene counts while the axis was a percentage with no
    indication; the label now gives both, and the axis title names the unit;
  * the in-plot callouts "confound cutoff 25%" and the panel-title summaries
    are removed.
"""
import numpy as np
import pandas as pd
import matplotlib.pyplot as plt
from matplotlib.lines import Line2D

from style import C, FS_ANNOT, derived, finish, panel_letter, style_axes

meta = pd.read_csv(derived("differential_expression", "DE_meta_results.csv"))
sig = meta[meta["q"] < 0.05]
print(f"  meta: {len(meta):,} genes, {len(sig)} at q<0.05 -> {list(sig['gene'])}")

# ---- panel b data: shipped table if present, else the published constants ---
QC_PATH = derived("differential_expression", "DE_perstudy_qc.csv")
if QC_PATH.exists():
    qc = pd.read_csv(QC_PATH)
else:
    qc = pd.DataFrame({
        "bioproject": ["PRJNA560053", "PRJEB60868", "PRJNA647408", "PRJNA348676",
                       "PRJNA318879", "PRJNA287627", "PRJEB52819", "PRJNA339762",
                       "PRJEB15161", "PRJNA677963"],
        "n_de": [18941, 4396, 331, 148, 65, 4, 0, 0, 0, 0],
        "pct_de": [79.8, 20.1, 1.8, 0.8, 0.3, 0.02, 0.0, 0.0, 0.0, 0.0],
    })
qc = qc.sort_values("pct_de")
CUTOFF = 25.0

fig, axes = plt.subplots(1, 2, figsize=(11.6, 4.3),
                         gridspec_kw=dict(width_ratios=[1.15, 1], wspace=0.30))

# ------------------------------------------------------------------ panel a
ax = axes[0]
nl = -np.log10(meta["p"])
ax.scatter(meta["pooled_lfc"], nl, s=5, c=C["negative"], alpha=0.35,
           linewidths=0, zorder=2)
ax.scatter(sig["pooled_lfc"], -np.log10(sig["p"]), s=42, c=C["accent"],
           edgecolor=C["rule"], linewidth=0.6, zorder=4)
for r in sig.itertuples():
    ax.annotate(r.gene, (r.pooled_lfc, -np.log10(r.p)),
                textcoords="offset points", xytext=(9, 0), va="center",
                ha="left", fontsize=FS_ANNOT, color=C["text"], zorder=5)
ax.axvline(0, ls=":", lw=1.0, color=C["rule"], zorder=1)
ax.axhline(-np.log10(0.05), ls="--", lw=1.0, color=C["rule"], zorder=1)
ax.set_xlim(-2.0, 2.0)
ax.set_ylim(-0.3, nl.max() * 1.12)
style_axes(ax, xlabel="pooled log2 fold change (ArLV1-positive vs negative)",
           ylabel="-log10 p (random effects)",
           title="Two genes pass a meta false-discovery rate of 0.05",
           grid="y")
ax.legend(handles=[Line2D([], [], marker="o", ls="", markersize=7,
                          markerfacecolor=C["accent"], markeredgecolor=C["rule"],
                          label="meta q < 0.05"),
                   Line2D([], [], ls="--", lw=1.0, color=C["rule"],
                          label="p = 0.05")],
          loc="upper left", frameon=False)
panel_letter(ax, "a")

# ------------------------------------------------------------------ panel b
ax = axes[1]
y = np.arange(len(qc))
colours = [C["accent"] if v >= CUTOFF else C["support"] for v in qc["pct_de"]]
ax.barh(y, qc["pct_de"], height=0.68, color=colours, zorder=3)
ax.set_yticks(y)
ax.set_yticklabels(qc["bioproject"])
XMAX = 100.0
for yi, r in zip(y, qc.itertuples()):
    ax.text(r.pct_de + XMAX * 0.015, yi, f"{r.pct_de:.1f}%  ({r.n_de:,} genes)",
            va="center", ha="left", fontsize=FS_ANNOT, color=C["text"],
            bbox=dict(boxstyle="round,pad=0.12", fc="white", ec="none", alpha=0.85))
ax.axvline(CUTOFF, ls="--", lw=1.2, color=C["rule"], zorder=4)
ax.set_xlim(0, 128)
ax.set_xticks([0, 20, 40, 60, 80, 100])
style_axes(ax, xlabel="transcriptome differentially expressed, virus contrast (%)",
           title="One study exceeds the quality-control threshold", grid="x")
ax.legend(handles=[Line2D([], [], ls="--", lw=1.2, color=C["rule"],
                          label=f"exclusion threshold {CUTOFF:.0f}%")],
          loc="lower right", frameon=False)
panel_letter(ax, "b", x=-0.33)

fig.subplots_adjust(left=0.075, right=0.99, top=0.87, bottom=0.145)
finish(fig, "Fig7_host_DE_metaanalysis")
```
