## Supplementary Material 1 for "The whole-archive footprint of Arabidopsis latent virus 1": figS1_tropism_anatomy.py

```
#!/usr/bin/env python3
"""
Figure S1 - ArLV1 tissue tropism drawn on Arabidopsis anatomy.

A schematic rosette plant whose organs are shaded by detection enrichment
relative to the archive baseline (diverging scale, log2-spaced); organs with no
detection are grey. An alternative rendering of Figure 3, built from the same
table.

Input (shipped): 02_derived_data/biogeography_host/BIO_tissue_cv.csv

Defects fixed relative to the previous version:
  * the "Flower / inflorescence absent (0 hits)" box floated free of any drawn
    element; every label now has a leader line to its organ, and the
    inflorescence is drawn so that it can be pointed at;
  * the colour bar was labelled "log2 enrichment" while its ticks were linear
    fold-change; the bar is now explicitly a log2 axis whose tick labels give
    both the log2 value and the fold change it corresponds to.
"""
import numpy as np
import pandas as pd
import matplotlib.pyplot as plt
from matplotlib.patches import Ellipse, Rectangle, Circle

from style import C, DIV, FS_ANNOT, derived, finish

tis = pd.read_csv(derived("biogeography_host", "BIO_tissue_cv.csv")).set_index("level")

ORGANS = {                      # organ -> controlled-vocabulary term
    "shoot apex / meristem": "shoot apex/meristem",
    "leaf / rosette": "leaf/rosette",
    "silique / seed": "seed/silique",
    "stem / hypocotyl": "stem/hypocotyl",
    "root": "root",
    "flower / inflorescence": "flower/inflorescence",
}
VLIM = 4.0                       # log2 colour limits (1/16x .. 16x)
cmap = plt.get_cmap(DIV)
norm = plt.Normalize(-VLIM, VLIM)


def organ_colour(term):
    r = tis.loc[term]
    if r["enrichment"] == 0:
        return C["absent"], None
    return cmap(norm(np.log2(r["enrichment"]))), np.log2(r["enrichment"])


fig = plt.figure(figsize=(8.6, 6.4))
ax = fig.add_axes([0.03, 0.04, 0.70, 0.90])
ax.set_xlim(0, 10)
ax.set_ylim(0, 10)
ax.set_aspect("equal")
ax.axis("off")

# ---------------------------------------------------------------- the plant
# root system
root_col, _ = organ_colour("root")
for dx in (-1.0, 0.0, 1.0):
    ax.plot([5, 5 + dx], [3.0, 0.8], color=C["rule"], lw=4.0,
            solid_capstyle="round", zorder=1)
    ax.plot([5, 5 + dx], [3.0, 0.8], color=root_col, lw=3.0,
            solid_capstyle="round", zorder=2)
root_anchor = (5.66, 1.55)

# rosette leaves
leaf_col, _ = organ_colour("leaf/rosette")
for ang in range(0, 360, 45):
    ax.add_patch(Ellipse((5 + 0.95 * np.cos(np.radians(ang)),
                          3.30 + 0.42 * np.sin(np.radians(ang))),
                         2.05, 0.78, angle=ang * 0.35, facecolor=leaf_col,
                         edgecolor=C["rule"], lw=0.6, zorder=3))
leaf_anchor = (3.35, 2.95)

# stem / hypocotyl
stem_col, _ = organ_colour("stem/hypocotyl")
ax.add_patch(Rectangle((4.88, 3.3), 0.24, 4.4, facecolor=stem_col,
                       edgecolor=C["rule"], lw=0.6, zorder=4))
stem_anchor = (5.12, 5.0)

# siliques on the stem
sil_col, _ = organ_colour("seed/silique")
for (sx, sy, a) in [(4.35, 5.6, 28), (5.70, 6.2, -28), (4.30, 6.8, 24)]:
    ax.add_patch(Ellipse((sx, sy), 0.34, 1.25, angle=a, facecolor=sil_col,
                         edgecolor=C["rule"], lw=0.6, zorder=5))
sil_anchor = (5.78, 6.3)

# inflorescence: four small flowers at the top of the stem
flo_col, _ = organ_colour("flower/inflorescence")
flower_centres = [(4.25, 8.55), (5.80, 8.70), (4.70, 9.25), (5.45, 9.35)]
for fx, fy in flower_centres:
    for ang in range(0, 360, 72):
        ax.add_patch(Circle((fx + 0.19 * np.cos(np.radians(ang)),
                             fy + 0.19 * np.sin(np.radians(ang))), 0.16,
                            facecolor=flo_col, edgecolor=C["rule"], lw=0.5,
                            zorder=6))
    ax.plot([fx, 5.0], [fy - 0.2, 7.7], color=stem_col, lw=1.0, zorder=5)
flo_anchor = (4.05, 8.75)

# shoot apex / meristem
apex_col, _ = organ_colour("shoot apex/meristem")
ax.add_patch(Ellipse((5.0, 7.75), 0.75, 0.55, facecolor=apex_col,
                     edgecolor=C["rule"], lw=0.7, zorder=7))
apex_anchor = (5.38, 7.85)

# ------------------------------------------------------------------- labels
LAB = [
    ("shoot apex / meristem", apex_anchor, (8.0, 7.6), "left"),
    ("flower / inflorescence", flo_anchor, (0.35, 9.35), "left"),
    ("silique / seed", sil_anchor, (8.0, 6.0), "left"),
    ("stem / hypocotyl", stem_anchor, (8.0, 4.8), "left"),
    ("leaf / rosette", leaf_anchor, (0.5, 3.9), "left"),
    ("root", root_anchor, (7.4, 1.3), "left"),
]
for name, anchor, xytext, ha in LAB:
    term = ORGANS[name]
    r = tis.loc[term]
    if r["enrichment"] == 0:
        val = f"no detection (0 of {int(r['n_total']):,})"
    else:
        val = f"{r['enrichment']:.2f}\u00d7 \u00b7 {int(r['n_pos_projects'])} proj"
    ax.annotate(f"{name}\n{val}", xy=anchor, xytext=xytext, ha=ha, va="center",
                fontsize=FS_ANNOT, color=C["text"],
                arrowprops=dict(arrowstyle="-", color=C["rule"], lw=0.7,
                                shrinkA=2, shrinkB=3),
                bbox=dict(boxstyle="round,pad=0.26", fc="white",
                          ec=C["grid"], lw=0.7))

# ---------------------------------------------------------------- colour bar
cax = fig.add_axes([0.80, 0.18, 0.025, 0.64])
sm = plt.cm.ScalarMappable(cmap=DIV, norm=norm)
cb = fig.colorbar(sm, cax=cax)
ticks = [-4, -2, 0, 2, 4]
cb.set_ticks(ticks)
cb.set_ticklabels([f"{t:+d}  ({2.0**t:g}\u00d7)".replace("+0  ", " 0  ")
                   for t in ticks])
cb.set_label("log2 detection enrichment vs archive baseline", fontsize=FS_ANNOT)
cb.ax.tick_params(labelsize=FS_ANNOT)
kax = fig.add_axes([0.80, 0.085, 0.022, 0.022])
kax.add_patch(Rectangle((0, 0), 1, 1, facecolor=C["absent"], edgecolor=C["rule"],
                        lw=0.6))
kax.set_xlim(0, 1); kax.set_ylim(0, 1); kax.axis("off")
fig.text(0.832, 0.096, "no positive library", fontsize=FS_ANNOT,
         color=C["rule"], va="center")

finish(fig, "FigS1_tropism_anatomy")
```
