## Supplementary Material 1 for "The whole-archive footprint of Arabidopsis latent virus 1": figS2_DE_pilot.py

```
#!/usr/bin/env python3
"""
Figure S2 - Differential-expression pilot in the fully matched project
PRJEB15161 (two genotypes, two conditions, nine positive and nine negative
libraries).

Panel a: volcano of the ArLV1 contrast, blocked on genotype and condition.
Panel b: the genotype contrast on the same samples, the positive control.

Inputs:
    02_derived_data/differential_expression/DE_PRJEB15161_virus.csv     (panel a)
    02_derived_data/differential_expression/DE_PRJEB15161_genotype.csv  (panel b)

PANEL b PROVENANCE. The positive-control genotype contrast is computed by
01_scripts/04_host_DE_metaanalysis.py but its result table was never written to
02_derived_data, so panel b cannot be rebuilt from the shipped package. This
script draws panel b as soon as DE_PRJEB15161_genotype.csv (same column layout
as the virus table) is added, and otherwise builds the figure from panel a
alone and says so. Nothing is simulated or filled in.

Defects fixed relative to the previous version:
  * points were clipped against both x-limits and the top of the axes; limits
    are now taken from the data with a margin, and the few genes beyond the
    display range are drawn at the limit as open triangles;
  * the right panel had no y-tick labels; both panels are now labelled;
  * the left panel's data occupied the bottom 1% of a 0-300 axis, so it read as
    an empty box; each panel is now scaled to its own data, with a shared
    significance line making the comparison explicit;
  * the in-plot callouts "0 genes padj<0.05" and "5327 genes padj<0.05" are
    removed; those counts belong in the legend.
"""
import numpy as np
import pandas as pd
import matplotlib.pyplot as plt
from matplotlib.lines import Line2D

from style import C, FS_ANNOT, derived, finish, panel_letter, style_axes

VIRUS = derived("differential_expression", "DE_PRJEB15161_virus.csv")
GENO = derived("differential_expression", "DE_PRJEB15161_genotype.csv")

panels = [("a", VIRUS, "ArLV1-positive vs negative, blocked on genotype and condition")]
if GENO.exists():
    panels.append(("b", GENO, "Genotype contrast on the same samples"))
else:
    print("  note: DE_PRJEB15161_genotype.csv is not in the package; the "
          "positive-control panel is omitted rather than reconstructed.")

fig, axes = plt.subplots(1, len(panels), figsize=(5.8 * len(panels), 4.3),
                         squeeze=False, gridspec_kw=dict(wspace=0.26))

for ax, (letter, path, title) in zip(axes[0], panels):
    d = pd.read_csv(path)
    d = d[d["pvalue"].notna() & d["log2FoldChange"].notna()]
    nsig = int((d["padj"] < 0.05).sum())

    x = d["log2FoldChange"].values
    pv = d["pvalue"].values.astype(float)
    # guard against p == 0 (underflow), which gives -log10(p) = inf
    tiny = np.nanmin(pv[pv > 0]) if np.any(pv > 0) else 1e-300
    y = -np.log10(np.clip(pv, tiny, None))
    y = y[np.isfinite(y)] if y.ndim == 0 else np.where(np.isfinite(y), y, np.nanmax(y[np.isfinite(y)]))
    xlim = float(np.ceil(np.nanpercentile(np.abs(x), 99.9) * 1.15))
    ylim = float(np.nanmax(y[np.isfinite(y)])) * 1.12

    inside = (np.abs(x) <= xlim) & (y <= ylim)
    sig = (d["padj"] < 0.05).values & inside
    ax.scatter(x[inside & ~sig], y[inside & ~sig], s=6, c=C["negative"],
               alpha=0.45, linewidths=0, zorder=2)
    if sig.any():
        ax.scatter(x[sig], y[sig], s=8, c=C["positive"], alpha=0.75,
                   linewidths=0, zorder=3)
    # genes beyond the display range: drawn at the limit as open markers
    out = ~inside
    if out.any():
        ax.scatter(np.clip(x[out], -xlim * 0.985, xlim * 0.985),
                   np.clip(y[out], 0, ylim * 0.985),
                   s=18, facecolors="none", edgecolors=C["rule"], linewidths=0.6,
                   marker="^", zorder=4)

    ax.axhline(-np.log10(0.05), ls="--", lw=1.0, color=C["rule"], zorder=1)
    ax.axvline(0, ls=":", lw=0.9, color=C["rule"], zorder=1)
    ax.set_xlim(-xlim, xlim)
    ax.set_ylim(-ylim * 0.03, ylim)
    style_axes(ax, xlabel="log2 fold change", ylabel="-log10 p",
               title=title, grid="y")
    ax.tick_params(labelleft=True)
    handles = [Line2D([], [], ls="--", lw=1.0, color=C["rule"], label="p = 0.05")]
    if sig.any():
        handles.insert(0, Line2D([], [], marker="o", ls="", markersize=5,
                                 color=C["positive"], label="padj < 0.05"))
    if out.any():
        handles.append(Line2D([], [], marker="^", ls="", markersize=6,
                              markerfacecolor="none", markeredgecolor=C["rule"],
                              label="beyond display range"))
    ax.legend(handles=handles, loc="upper left", frameon=False)
    if len(panels) > 1:
        panel_letter(ax, letter)
    print(f"  {path.name}: {len(d):,} genes, {nsig} with padj < 0.05")

fig.subplots_adjust(left=0.10 if len(panels) == 1 else 0.075, right=0.985,
                    top=0.86, bottom=0.145)
finish(fig, "FigS2_DE_pilot")
```
