## Supplementary Material 1 for "The whole-archive footprint of Arabidopsis latent virus 1": style.py

```
"""
Shared house style for the ArLV1 whole-archive figure set.

Design rules enforced here (applied identically by every figure script):

  * Titles describe the finding or the plotted variables. They never narrate the
    analysis, and they never explain why an analytical choice was made: that
    belongs in the Methods, and summary numbers belong in the figure legend.
  * No in-plot callouts, headline numbers or explanatory sentences. Text inside
    an axes only identifies a plotted element (a bar, a point, a region).
  * Bold lower-case panel letters (a, b, c ...) are placed outside the axes, at
    one fixed size and offset across the whole set.
  * One named colour dictionary (``C``) and one sequential map (``SEQ``) are
    used by every figure, so the same entity is the same colour everywhere.
    The categorical colours are an Okabe-Ito-derived set that stays separable
    under deuteranopia, protanopia and tritanopia; paired "high / low" shadings
    additionally carry a hatch so that they do not rely on hue alone.
  * Bar charts start at zero; logarithmic axes are marked "(log)" in the axis
    title; data labels follow one rule per panel (always outside the marker or
    bar end, on a consistent side, never overprinting a tick label).
  * Figures are written as PNG at 400 dpi and as vector PDF under the same stem.

All paths are resolved relative to this file, so the scripts run from anywhere:

    HERE  = this directory (03_figures/)
    ROOT  = the package root (study1_arlv1/)
    DER   = ROOT/02_derived_data
"""

from pathlib import Path

import matplotlib
matplotlib.use("Agg")
import matplotlib.pyplot as plt
import numpy as np

# --------------------------------------------------------------------- paths
HERE = Path(__file__).resolve().parent
ROOT = HERE.parent
DER = ROOT / "02_derived_data"
ASSETS = HERE / "assets"


def derived(*parts) -> Path:
    """Path to a shipped derived table, e.g. derived('footprint', 'T2.csv')."""
    return DER.joinpath(*parts)


# ------------------------------------------------------------------- palette
# Categorical colours: Okabe-Ito, chosen for colour-vision-deficiency safety.
C = {
    "positive":   "#0072B2",   # ArLV1-positive / primary series
    "negative":   "#999999",   # non-significant or background points
    "accent":     "#D55E00",   # highlighted subset (e.g. source stocks)
    "accent2":    "#CC79A7",   # second highlight
    "support":    "#009E73",   # secondary series
    "warm":       "#E69F00",   # tertiary series
    "deep":       "#56B4E9",   # light blue
    "rule":       "#333333",   # reference lines, spines
    "grid":       "#C8C8C8",
    "absent":     "#BDBDBD",   # categories with no detection
    "text":       "#1A1A1A",
    # paired shadings used where a region carries meaning (Fig 6).
    # CVD-safe blue/orange pair, each also marked with a hatch.
    "band_low":   "#E69F00",
    "band_high":  "#0072B2",
}

SEQ = "viridis"       # sequential (counts, rates, robustness)
DIV = "PuOr_r"        # diverging (log2 enrichment around 1x): orange = enriched

# ----------------------------------------------------------------- typography
FS_TITLE = 11.5
FS_LABEL = 10.0
FS_TICK = 9.0
FS_ANNOT = 8.2
FS_LETTER = 13.0

plt.rcParams.update({
    "figure.facecolor": "white",
    "axes.facecolor": "white",
    "savefig.facecolor": "white",
    "font.family": "DejaVu Sans",
    "axes.titlesize": FS_TITLE,
    "axes.labelsize": FS_LABEL,
    "xtick.labelsize": FS_TICK,
    "ytick.labelsize": FS_TICK,
    "legend.fontsize": FS_ANNOT,
    "axes.linewidth": 0.8,
    "axes.edgecolor": C["rule"],
    "xtick.color": C["rule"],
    "ytick.color": C["rule"],
    "text.color": C["text"],
    "axes.labelcolor": C["text"],
    "pdf.fonttype": 42,     # editable text in the vector output
    "ps.fonttype": 42,
})


# -------------------------------------------------------------------- helpers
def style_axes(ax, xlabel=None, ylabel=None, title=None, grid=None):
    """Apply the house axis style. ``grid`` is None, 'x', 'y' or 'both'."""
    if xlabel:
        ax.set_xlabel(xlabel, fontsize=FS_LABEL)
    if ylabel:
        ax.set_ylabel(ylabel, fontsize=FS_LABEL)
    if title:
        ax.set_title(title, fontsize=FS_TITLE, loc="left", pad=8)
    ax.tick_params(labelsize=FS_TICK)
    if grid in ("y", "both"):
        ax.grid(axis="y", color=C["grid"], alpha=0.5, lw=0.6, zorder=0)
    if grid in ("x", "both"):
        ax.grid(axis="x", color=C["grid"], alpha=0.5, lw=0.6, zorder=0)
    ax.set_axisbelow(True)
    for s in ("top", "right"):
        ax.spines[s].set_visible(False)
    return ax


def panel_letter(ax, letter, x=-0.14, y=1.07):
    """Bold lower-case panel letter, outside the axes, fixed size across the set."""
    ax.text(x, y, letter, transform=ax.transAxes, fontsize=FS_LETTER,
            fontweight="bold", va="bottom", ha="left", color=C["text"])
    return ax


def map_panel_letter(fig, ax, letter, dx=0.004, dy=0.012):
    """Panel letter for an axes with no frame (maps), placed in figure coords."""
    bb = ax.get_position()
    fig.text(bb.x0 + dx, bb.y1 + dy, letter, fontsize=FS_LETTER,
             fontweight="bold", va="bottom", ha="left", color=C["text"])


def finish(fig, stem, dpi=400):
    """Write <stem>.png (>=400 dpi) and <stem>.pdf into this directory."""
    png = HERE / f"{stem}.png"
    pdf = HERE / f"{stem}.pdf"
    fig.savefig(png, dpi=dpi, facecolor="white")
    fig.savefig(pdf, facecolor="white")
    plt.close(fig)
    print(f"  wrote {png.name} ({dpi} dpi) and {pdf.name}")


def world_basemap():
    """Country polygons for the two map figures.

    Geometry only: no study data. Natural Earth 1:110m admin-0 countries,
    public domain, vendored at 03_figures/assets/world_110m.geojson.
    """
    import geopandas as gpd
    w = gpd.read_file(ASSETS / "world_110m.geojson")
    return w[w["ADMIN"] != "Antarctica"].copy()


def repel(ax, xs, ys, labels, **kw):
    """Label points with repulsion; falls back to fixed offsets without adjustText."""
    texts = [ax.annotate(t, (x, y), fontsize=FS_ANNOT, color=C["text"], **kw)
             for x, y, t in zip(xs, ys, labels)]
    try:
        from adjustText import adjust_text
        adjust_text(texts, ax=ax, expand=(1.25, 1.5),
                    arrowprops=dict(arrowstyle="-", color=C["rule"], lw=0.5, alpha=0.7))
        return True
    except Exception:
        # deterministic fallback: fan the labels alternately above / below
        for i, t in enumerate(texts):
            t.set_position((t.get_position()[0], t.get_position()[1]))
            t.set_ha("left" if i % 2 == 0 else "right")
            t.set_va("bottom" if i % 2 == 0 else "top")
        return False
```
