## Supplementary Material 1 for "The whole-archive footprint of Arabidopsis latent virus 1": DATA_AVAILABILITY.md

# Data and code availability statement (draft for the manuscript)

All data underlying this study are derived from public repositories. ArLV1 was detected across
the public Sequence Read Archive using Logan-Search (https://logan-search.org; 2023 SRA snapshot)
with the ArLV1 reference genome (GenBank MH899120.1, RNA1; MH899121.1, RNA2) partitioned into six
overlapping query blocks. The denominator population and all library metadata were obtained from
the European Nucleotide Archive portal API (https://www.ebi.ac.uk/ena/portal/api). Precomputed
gene-level expression counts for the differential-expression analysis were obtained from the
Digital Expression Explorer 2 (DEE2; https://dee2.io). Accession collection coordinates for the
biogeographic analysis were taken from the 1001 Genomes resource.

The complete reproducibility package — query blocks, Logan hit tables, the run-level master table
and strain-resolved footprint, all derived comparison and differential-expression tables, the
analysis scripts (Python 3.12; numpy, pandas, scipy, pydeseq2, matplotlib, geopandas), and the
figure sources — is provided as Supplementary Material 1 accompanying the preprint. No new sequencing data were generated.
