## Supplementary Material 1 for "The whole-archive footprint of Arabidopsis latent virus 1": README.md

# Reproducibility package — whole-archive analysis of Arabidopsis latent virus 1 (ArLV1)

This package contains the data, code, derived tables, and figures underlying the manuscript
*"The whole-archive footprint of Arabidopsis latent virus 1: prevalence, host and tissue
distribution, and transcriptomic latency across public RNA-sequencing."*

The analysis mines the assembled public Sequence Read Archive (SRA) via Logan-Search for the
ArLV1 reference strain, quantifies its prevalence and metadata correlates with explicit
pseudoreplication control, resolves its biogeography by accession origin, evaluates candidate
non-Arabidopsis hosts against a contamination baseline, and tests for a host transcriptomic
effect by a confound-controlled differential-expression meta-analysis.

## Directory layout

```
00_inputs/                         Primary inputs (as used; nothing recomputed upstream)
  ArLV1_logan_blocks.md            Six query blocks (RNA1 x3, RNA2 x3) + strategy notes
  rna{1,2}-{1,2,3}.tsv             Logan-Search hit tables, reference strain (one per block)
  strain2_divergent/               Logan hit tables for the ~75% divergent lineage (6 blocks)
  ENA_athaliana_rnaseq_2023snapshot.tsv   Denominator population metadata (ENA portal, see below)
01_scripts/                        Analysis code (Python 3.10+)
  logan_pipeline.py                Consolidate block hits -> run-level master + tiering; combine strains
  02_prevalence_and_detection_model.py   Denominator, Wilson-CI prevalence, clustered logistic model
  04_host_DE_metaanalysis.py       Within-genotype DESeq2 per project + random-effects meta-analysis
02_derived_data/                   All tables produced by the analysis (CSV/TSV)
  footprint/                       Run-level master, tier counts, strain-resolved footprint
  prevalence_detection/            Prevalence by year, detection-model tables, chemistry tables
  posneg_comparison/               Positive-vs-negative enrichment per metadata field (CMP_*)
  biogeography_host/               Biosample-level comparisons, accession origins, host dossiers
  differential_expression/         Eligible-project roster, per-project and meta-analysis results
03_figures/                        Final manuscript figures (PNG + vector PDF), Fig1-7 + FigS1-2
04_manuscript/                     Manuscript (.docx), full markdown, references + legends,
                                   and the Figure-2 chemistry-correction change log
```

## Software environment

- Python 3.10+ with: numpy, pandas, scipy, pydeseq2, matplotlib, geopandas.
- Logan-Search (https://logan-search.org), 2023 SRA snapshot, group "All", k=31, default
  k-mer-coverage threshold 0.25. Queries were the six blocks in `00_inputs/ArLV1_logan_blocks.md`.
- External data services: ENA portal API (https://www.ebi.ac.uk/ena/portal/api) for the
  denominator population and accession metadata; DEE2 (https://dee2.io) for precomputed
  A. thaliana STAR gene counts used in the differential-expression analysis.
- World basemap for Fig. 5: Natural Earth 1:110m admin-0 countries.
- Accession collection coordinates for Fig. 5b: 1001 Genomes accession table.

Exact package versions are not pinned here because the derived outputs are shipped; re-running
only requires the libraries above and network access to ENA/DEE2. The Logan-Search index is a
fixed 2023 snapshot, so block searches are reproducible against that version.

## How the pipeline fits together

1. **Block consolidation (`logan_pipeline.py`).** Reads the six reference-strain hit tables,
   consolidates to one row per SRA run, records per-segment block counts and maximum k-mer
   coverage, assigns the confidence tier, and writes the run-level master
   (`02_derived_data/footprint/S1_ref_master.tsv`). The same script processes the divergent
   strain and builds the strain-resolved footprint. The primary positive set is both-segments
   (tiers A1+A2); the A. thaliana RNA-Seq subset of it drives all downstream prevalence work.

2. **Prevalence and detection predictors (`02_prevalence_and_detection_model.py`).** Labels the
   ENA population positive/negative by the master, computes Wilson-CI prevalence overall and by
   release year, tabulates detection by raw and aggregated library chemistry, and fits the
   BioProject-clustered logistic model. Run:
   `python3 -I 01_scripts/02_prevalence_and_detection_model.py --root . \
        --population 00_inputs/ENA_athaliana_rnaseq_2023snapshot.tsv --out out_prev`

3. **Positive-vs-negative comparison and biogeography.** The `CMP_*` and `BIO_*` tables compare
   every metadata field between positive and negative libraries (Fisher tests, BH q-values,
   per-level BioProject counts); `acc_positive_origins.csv` links positive accessions to wild
   collection coordinates for Fig. 5b; the host dossiers score candidate non-Arabidopsis hosts
   against the impossible-host contamination baseline.

4. **Host differential expression (`04_host_DE_metaanalysis.py`).** Within-genotype DESeq2 per
   eligible project on DEE2 counts, per-study QC to exclude global batch confounds, then
   DerSimonian-Laird random-effects meta-analysis across studies. Outputs the per-project and
   meta tables in `02_derived_data/differential_expression/`.

## Mapping of manuscript items to files

| Manuscript item | Figure file | Underlying table(s) |
|---|---|---|
| Prevalence + concentration | Fig1_prevalence_concentration | prevalence_detection/P1,P2; footprint/T2_bioproject_sizes |
| Library chemistry (corrected) | Fig2_library_chemistry | prevalence_detection/Table_chemistry_{raw,aggregated}, Table2_detection_model_aggregated |
| Tissue + developmental tropism | Fig3_tissue_developmental_tropism | biogeography_host/BIO_tissue_cv, BIO_stage_cv |
| Accession seed-stock marker | Fig4_accession_seedstock | biogeography_host/BIO_ecotype |
| Detection by submitter country | Fig5a_detection_by_submitter_country | biogeography_host/BIG_country_biosample |
| Detection by accession origin | Fig5b_detection_by_accession_origin | biogeography_host/acc_positive_origins |
| Genome breadth (titre proxy) | Fig6_genome_breadth_titre | biogeography_host/BIG_titre_by_tissue; footprint master |
| Host DE meta-analysis | Fig7_host_DE_metaanalysis | differential_expression/DE_meta_results, DE_eligible_projects |
| Tropism on plant anatomy | FigS1_tropism_anatomy | biogeography_host/BIO_tissue_cv |
| DE pilot + genotype control | FigS2_DE_pilot | differential_expression/DE_PRJEB15161_virus |

See `04_manuscript/CHANGES_old_to_new.md` for the Figure-2 chemistry-aggregation correction
(the earlier split of `library_selection` codes overstated a random-vs-poly-A effect; pooling by
strategy removes it). `04_manuscript/refs_legends.md` holds the figure legends and the verified
reference list with DOIs.

## Primary data provenance and licensing

All primary sequence data are public SRA/ENA records; this study analyses derived assemblies and
metadata only and generates no new sequencing. The ArLV1 reference genome is GenBank
MH899120.1 (RNA1) and MH899121.1 (RNA2). The divergent-lineage query derives from the published
RefSeq/isolate sequences cited in the manuscript. Redistribution of the Logan/ENA/DEE2-derived
tables here follows the open terms of those resources.
