## Supplementary figures and images for "The whole-archive footprint of Arabidopsis latent virus 1"

### Fig1_prevalence_concentration.pdf

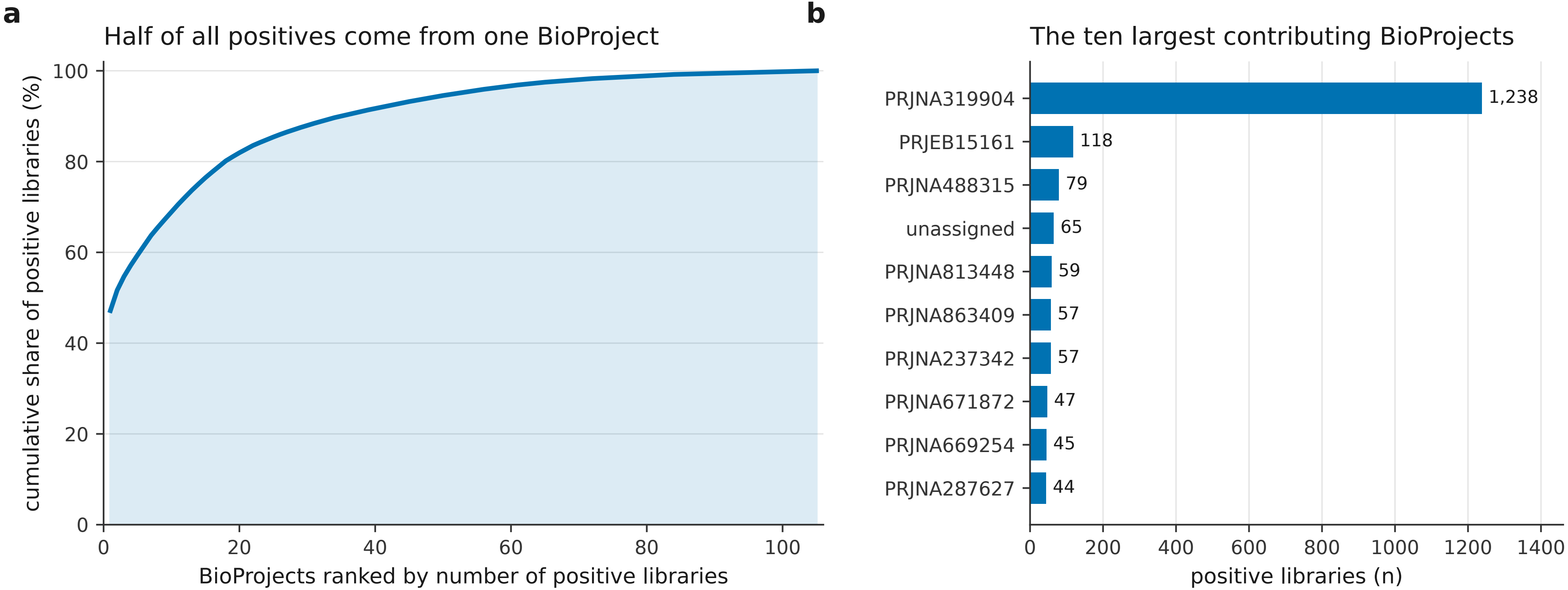

a
Half of all positives come from one BioProject
cumulative share of positive libraries (%)
0
20
40
60
80
100
0
20
40
60
80
100
BioProjects ranked by number of positive libraries
b
The ten largest contributing BioProjects
PRJNA319904 1,238
PRJEB15161 118
PRJNA488315 79
unassigned 65
PRJNA813448 59
PRJNA863409 57
PRJNA237342 57
PRJNA671872 47
PRJNA669254 45
PRJNA287627 44
0
200
400
600
800
1000
1200
1400
positive libraries (n)

### Fig1_prevalence_concentration.png

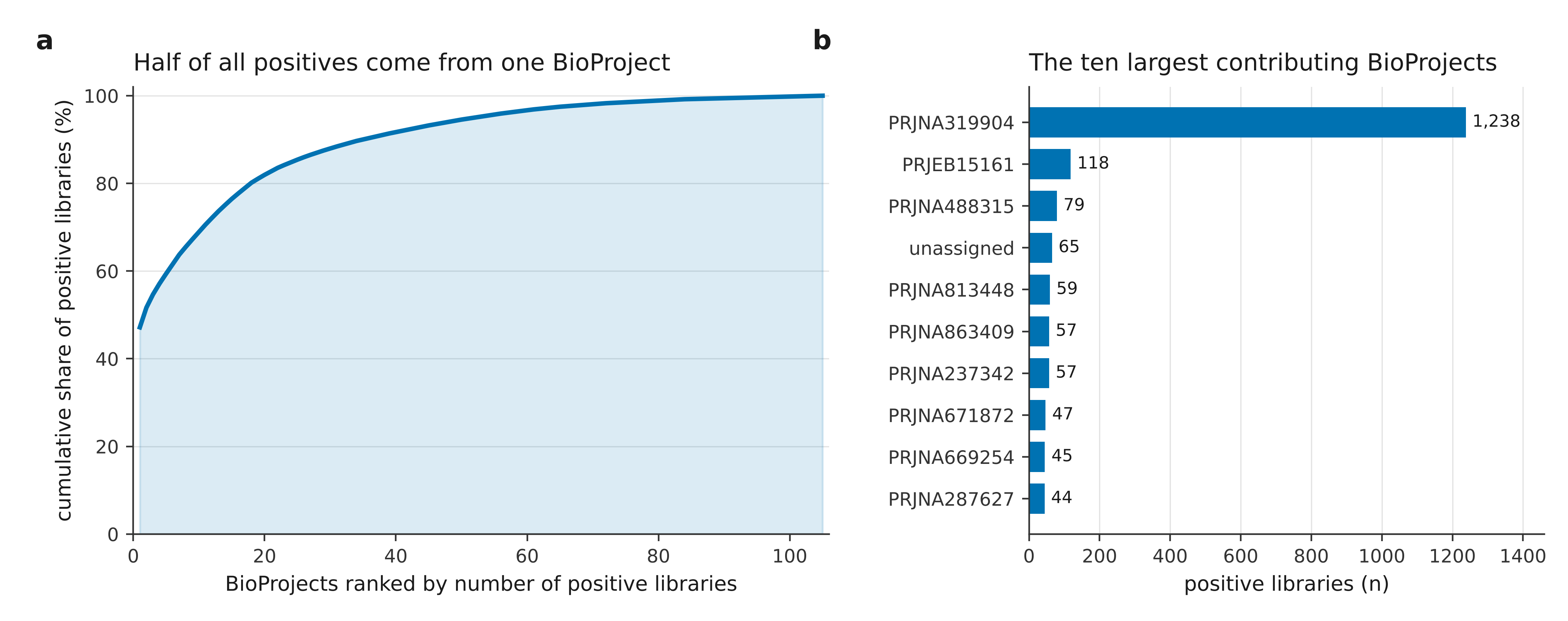

### Fig2_library_chemistry.pdf

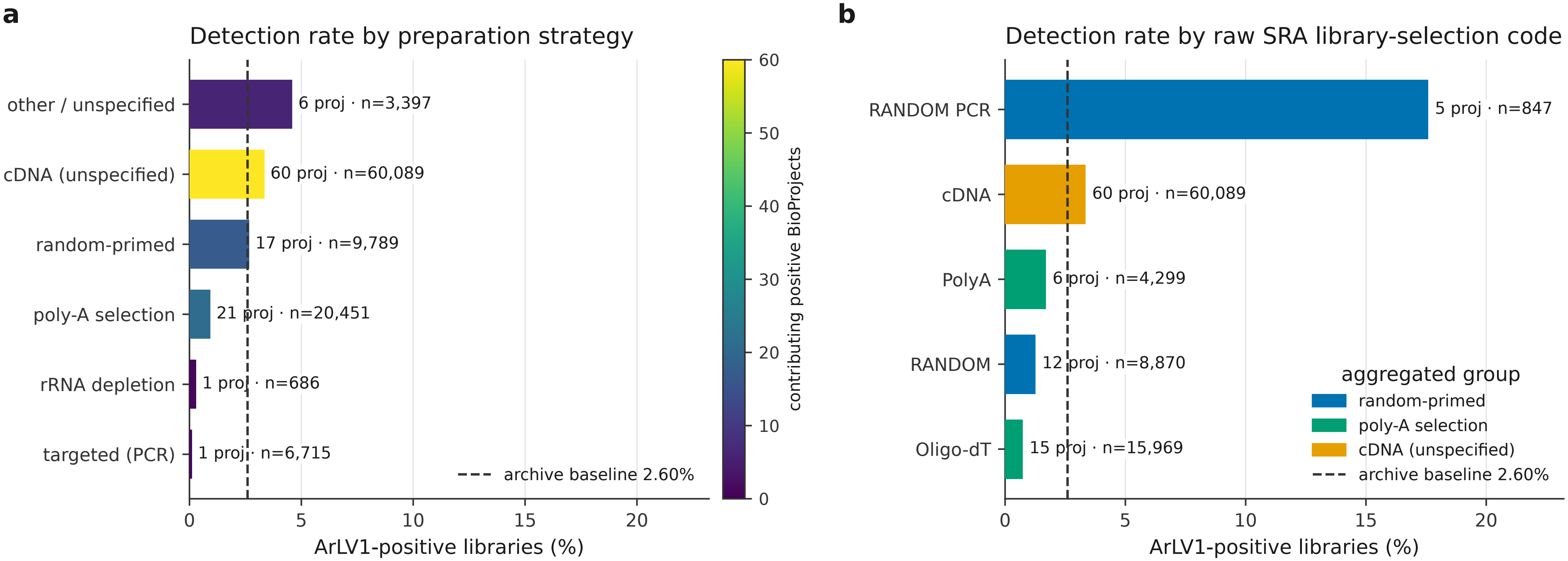

a
Detection rate by preparation strategy
other / unspecified
6 proj · n=3,397
cDNA (unspecified)
60 proj · n=60,089
random-primed
17 proj · n=9,789
poly-A selection
21 proj · n=20,451
rRNA depletion
1 proj · n=686
targeted (PCR)
1 proj · n=6,715
archive baseline 2.60%
0 5 10 15 20
ArLV1-positive libraries (%)
0 10 20 30 40 50 60
contributing positive BioProjects
b
Detection rate by raw SRA library-selection code
RANDOM PCR
5 proj · n=847
cDNA
60 proj · n=60,089
PolyA
6 proj · n=4,299
RANDOM
12 proj · n=8,870
Oligo-dT
15 proj · n=15,969
aggregated group
random-primed
poly-A selection
cDNA (unspecified)
archive baseline 2.60%
0 5 10 15 20
ArLV1-positive libraries (%)

### Fig2_library_chemistry.png

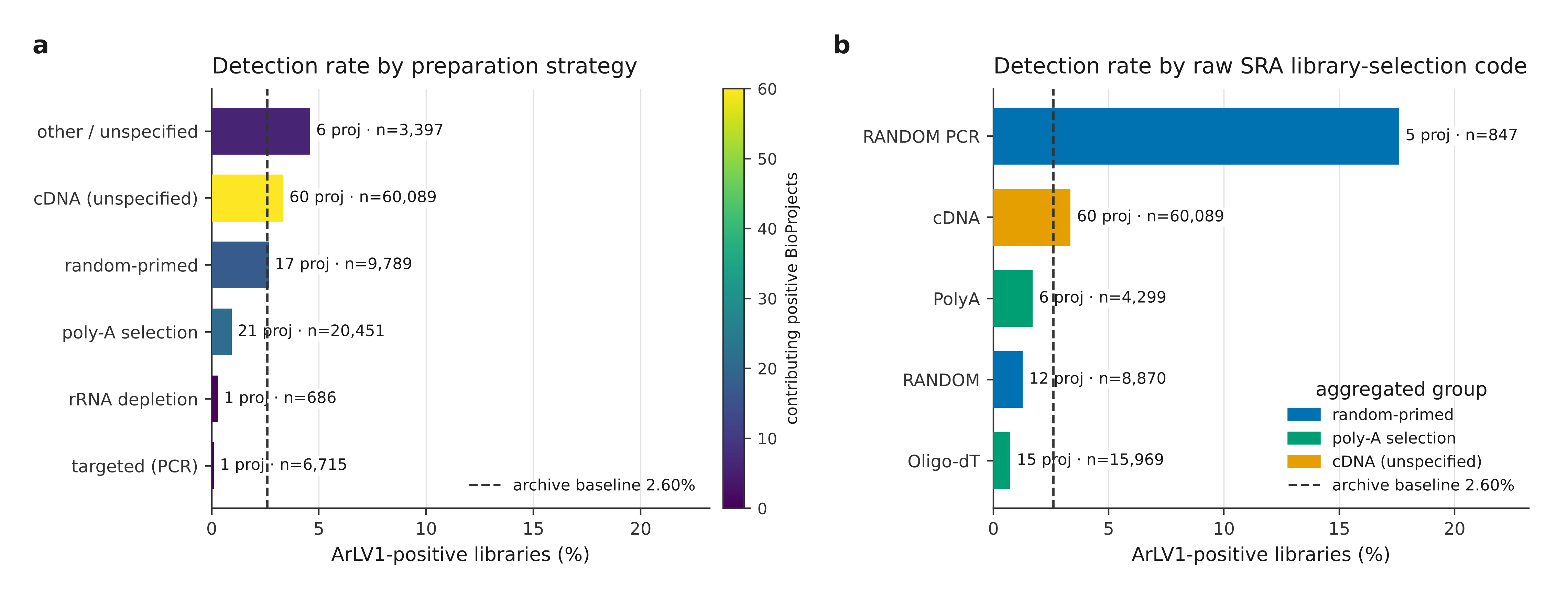

### Fig3_tissue_developmental_tropism.pdf

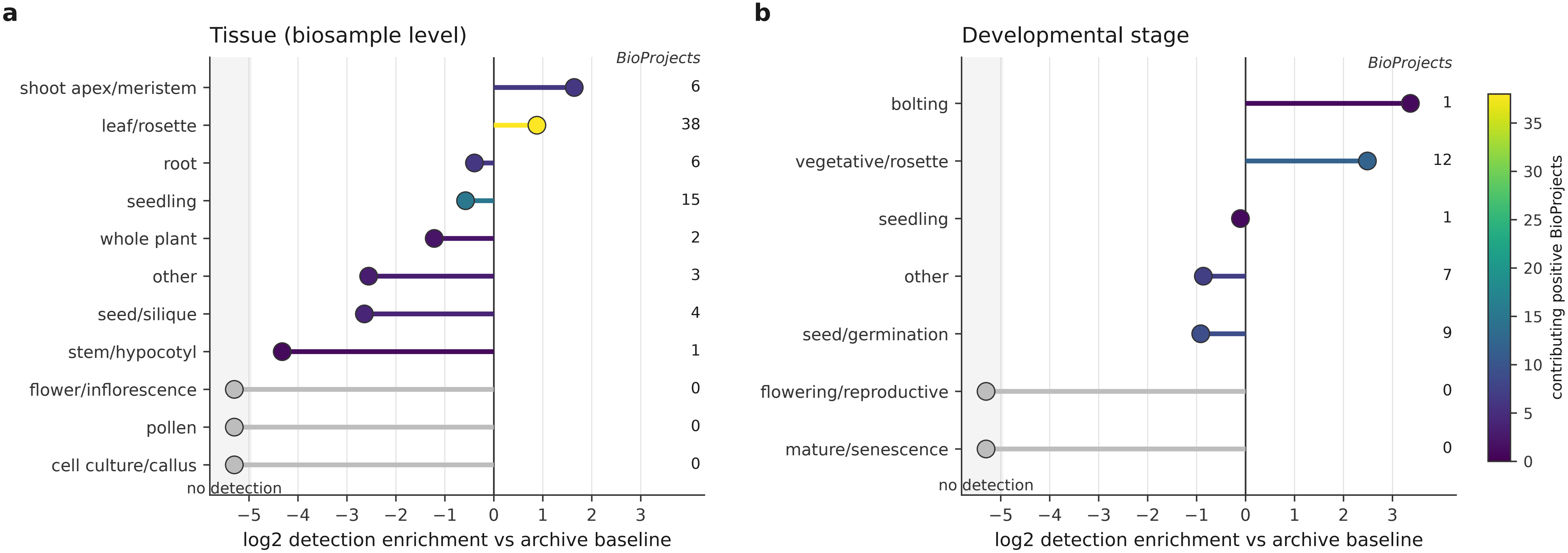

a
Tissue (biosample level)
BioProjects
shoot apex/meristem 6
leaf/rosette 38
root 6
seedling 15
whole plant 2
other 3
seed/silique 4
stem/hypocotyl 1
flower/inflorescence 0
pollen 0
cell culture/callus 0
no detection
−5 −4 −3 −2 −1 0 1 2 3
log2 detection enrichment vs archive baseline
b
Developmental stage
BioProjects
bolting 1
vegetative/rosette 12
seedling 1
other 7
seed/germination 9
flowering/reproductive 0
mature/senescence 0
no detection
−5 −4 −3 −2 −1 0 1 2 3
log2 detection enrichment vs archive baseline
35
30
25
20
15
10
5
0
contributing positive BioProjects

### Fig3_tissue_developmental_tropism.png

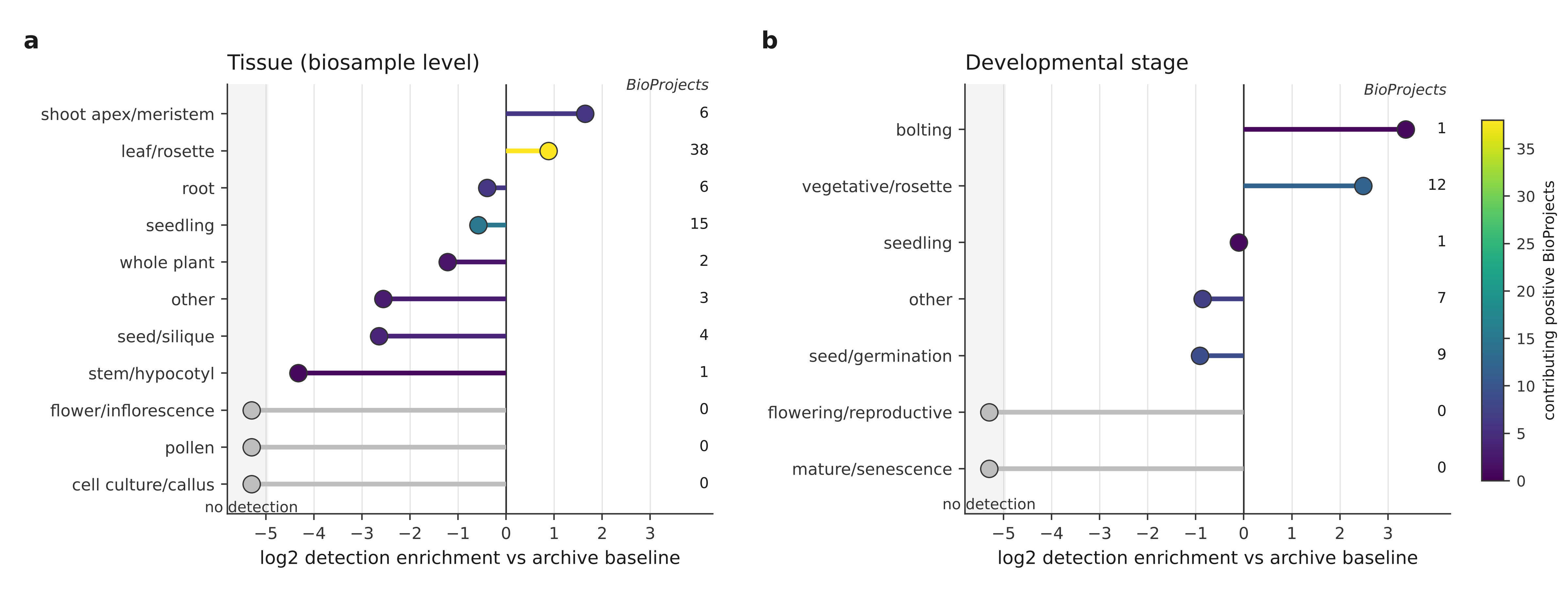

### Fig4_accession_seedstock.pdf

#### Positivity tracks the accession, not the amount of sequencing

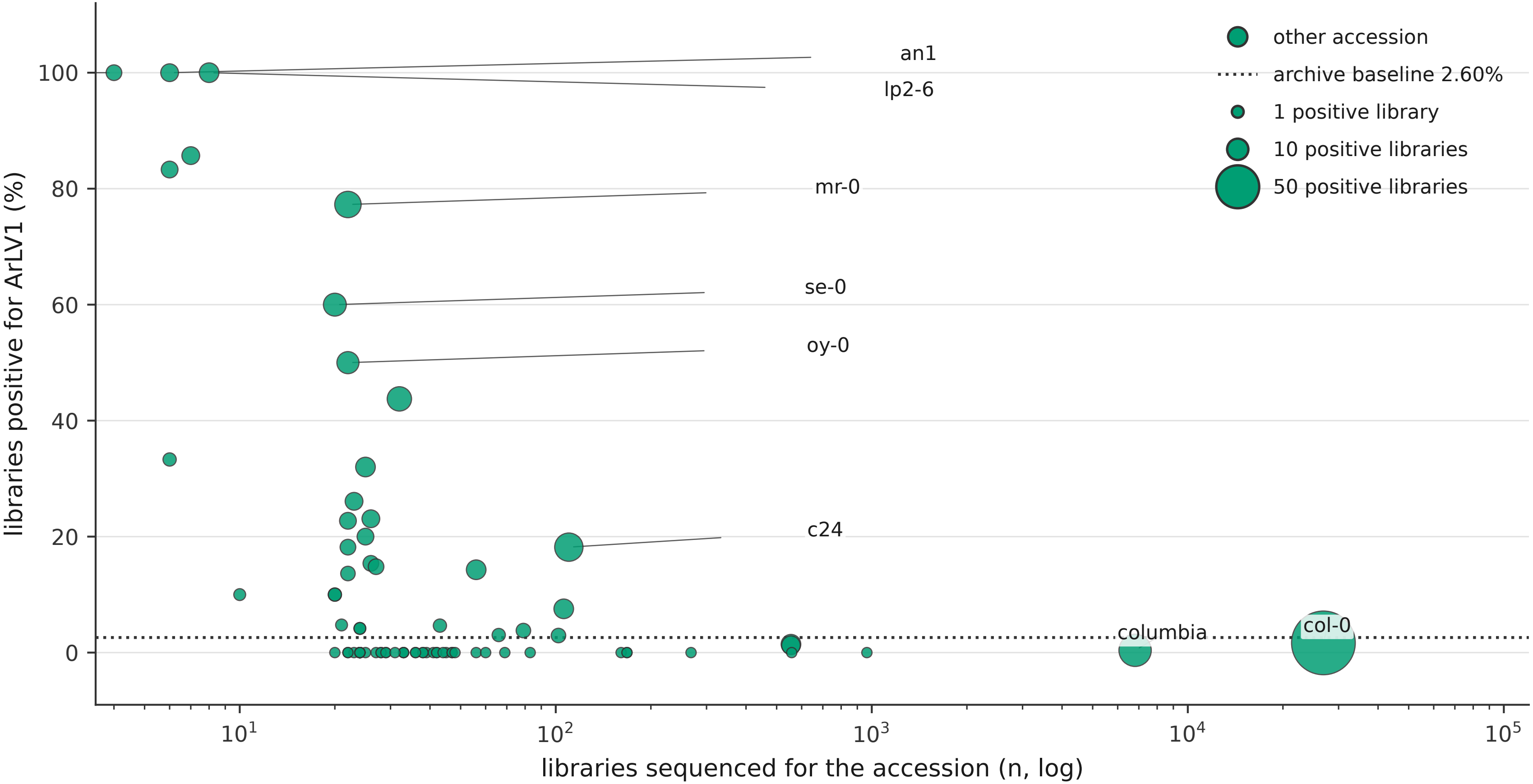

### Fig4_accession_seedstock.png

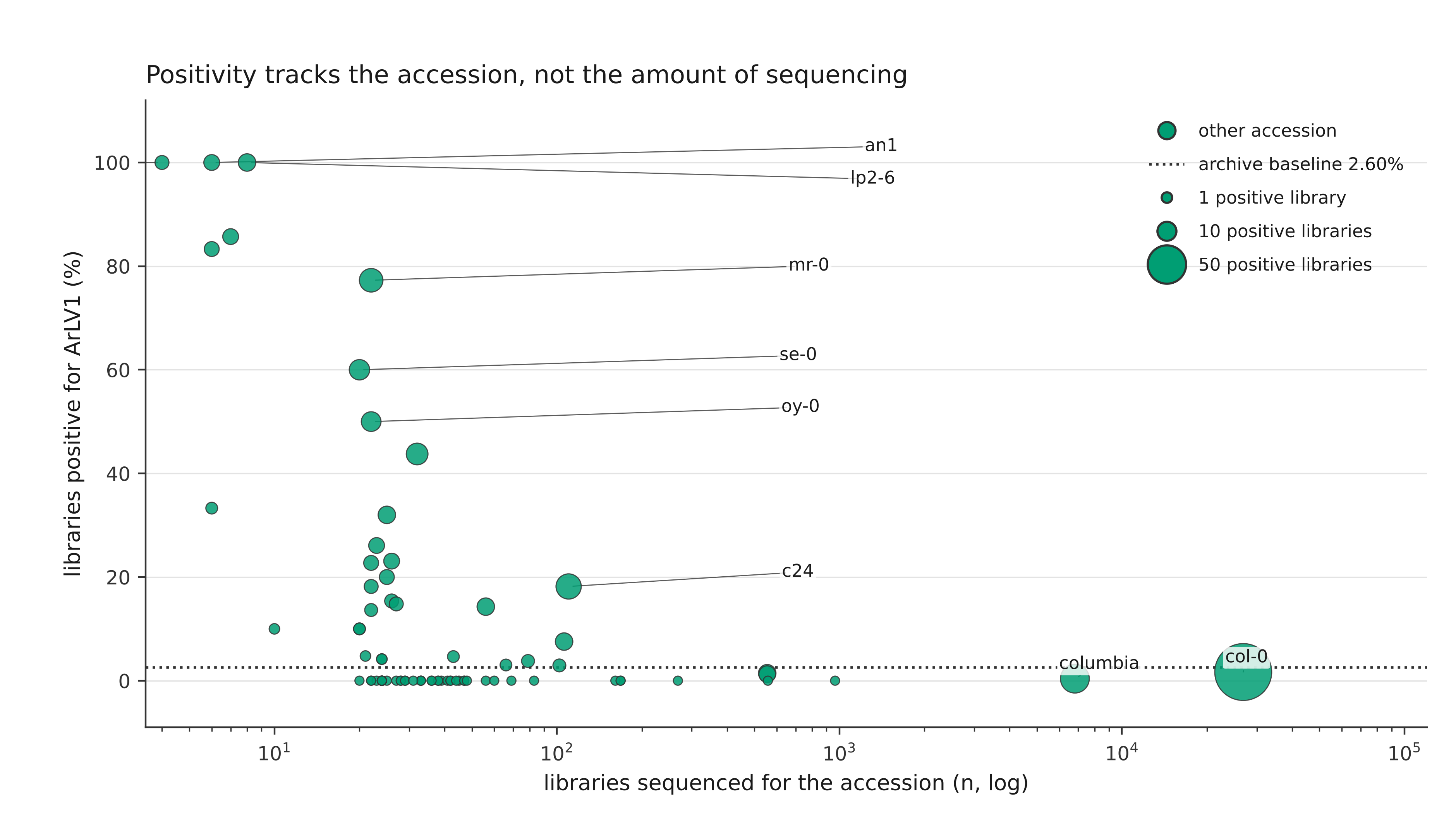

### Fig5a_detection_by_submitter_country.pdf

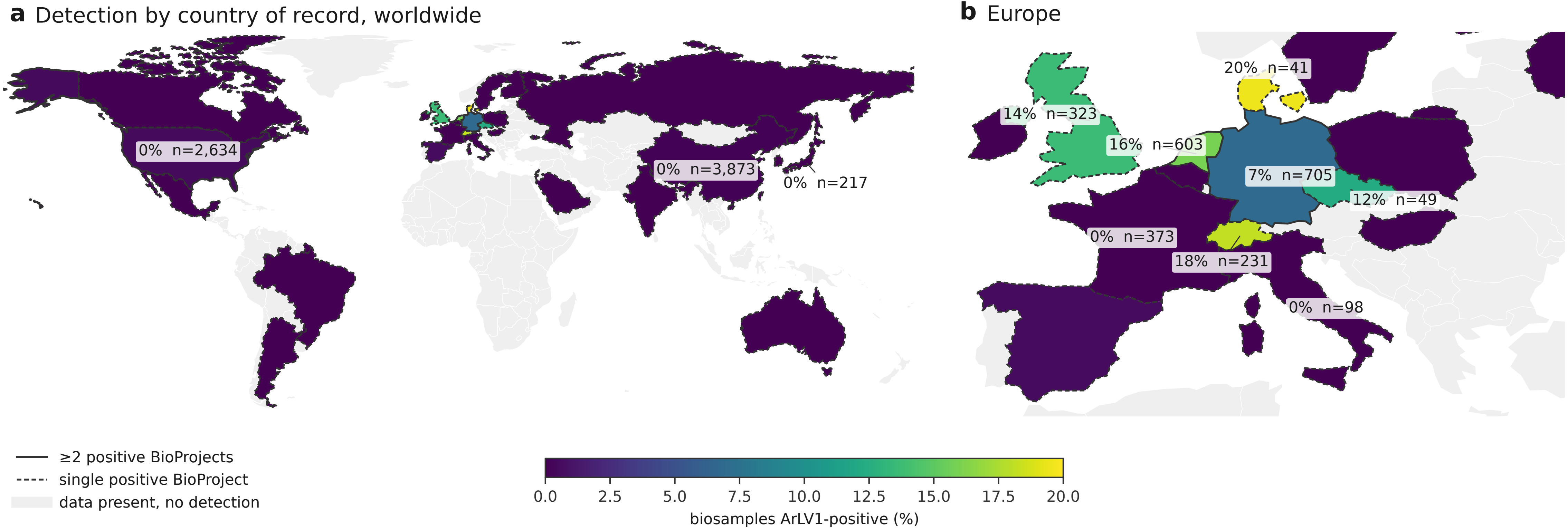

a Detection by country of record, worldwide
0% n=2,634
0% n=3,873
0% n=217
b Europe
20% n=41
14% n=323
16% n=603
7% n=705
12% n=49
0% n=373
18% n=231
0% n=98
≥2 positive BioProjects
single positive BioProject
data present, no detection
0.0 2.5 5.0 7.5 10.0 12.5 15.0 17.5 20.0
biosamples ArLV1-positive (%)

### Fig5a_detection_by_submitter_country.png

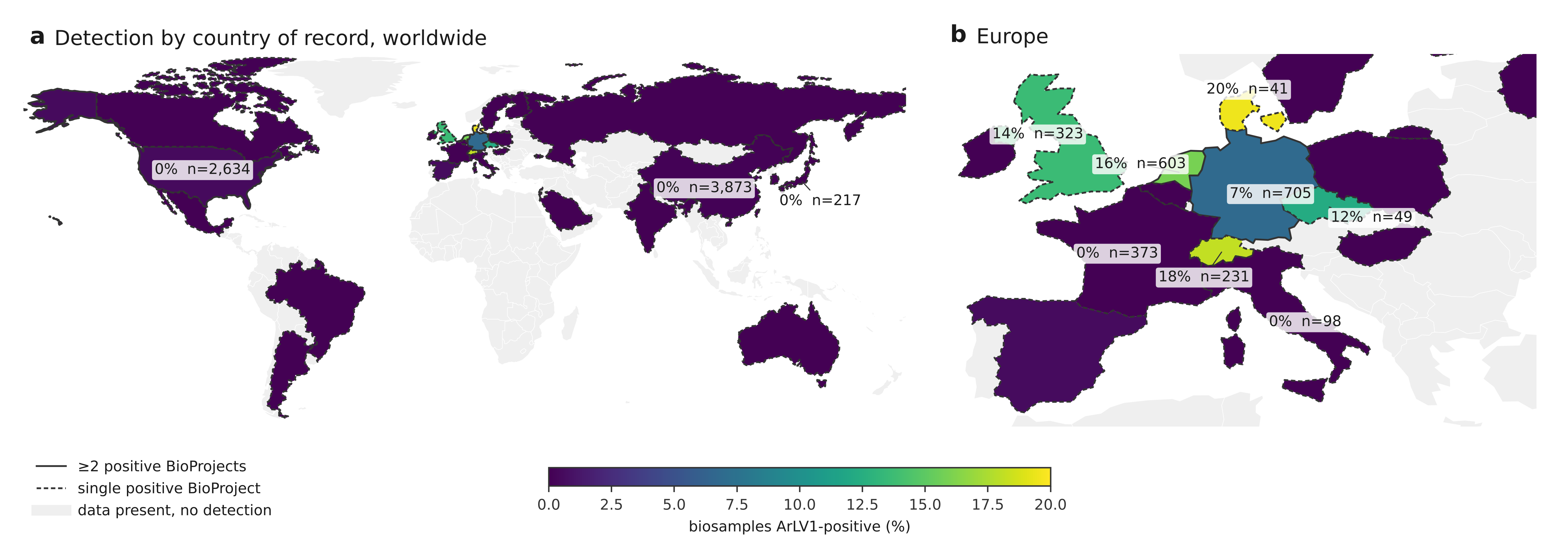

### Fig5b_detection_by_accession_origin.pdf

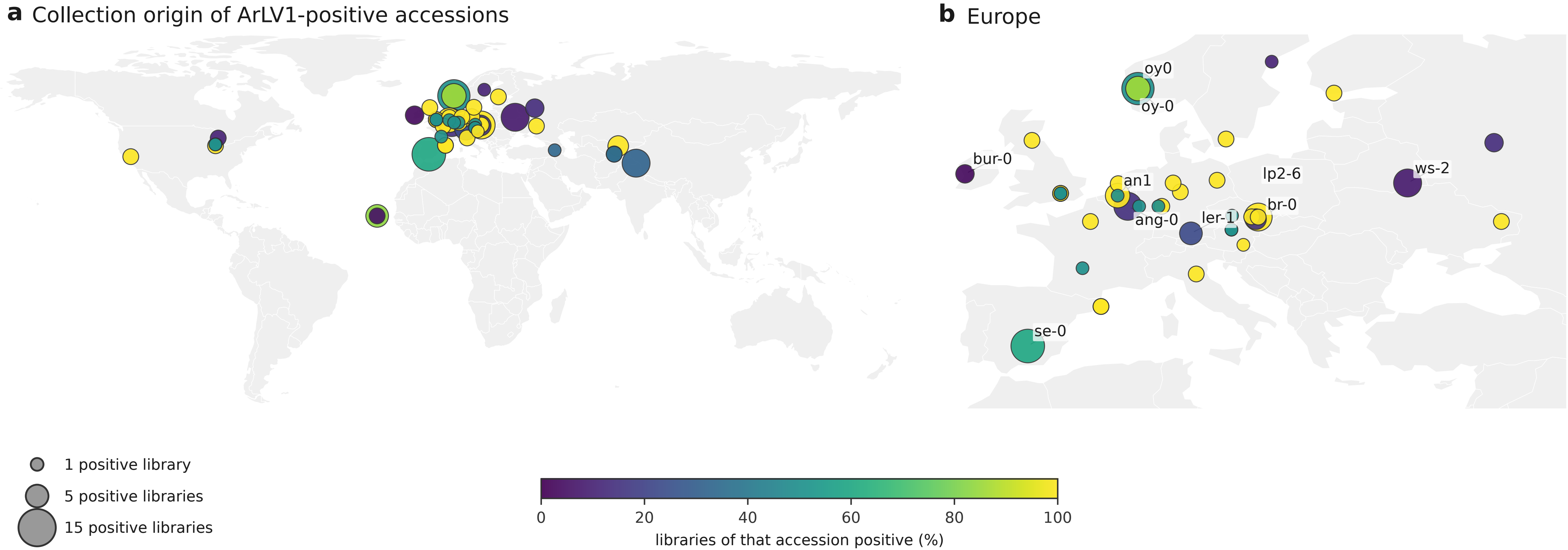

a Collection origin of ArLV1-positive accessions
b Europe
oy0
oy-0
bur-0
an1
ang-0
ler-1
lp2-6
br-0
ws-2
se-0
1 positive library
5 positive libraries
15 positive libraries
0
20
40
60
80
100
libraries of that accession positive (%)

### Fig5b_detection_by_accession_origin.png

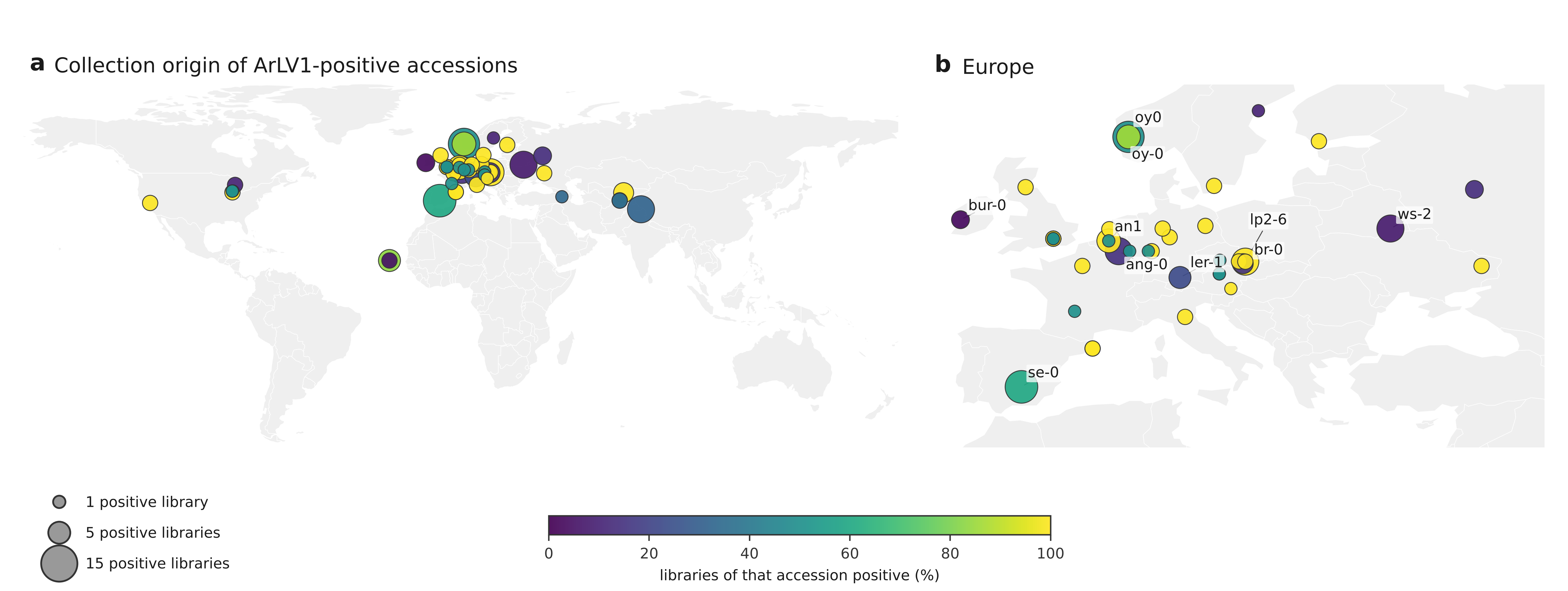

### Fig6_genome_breadth_titre.pdf

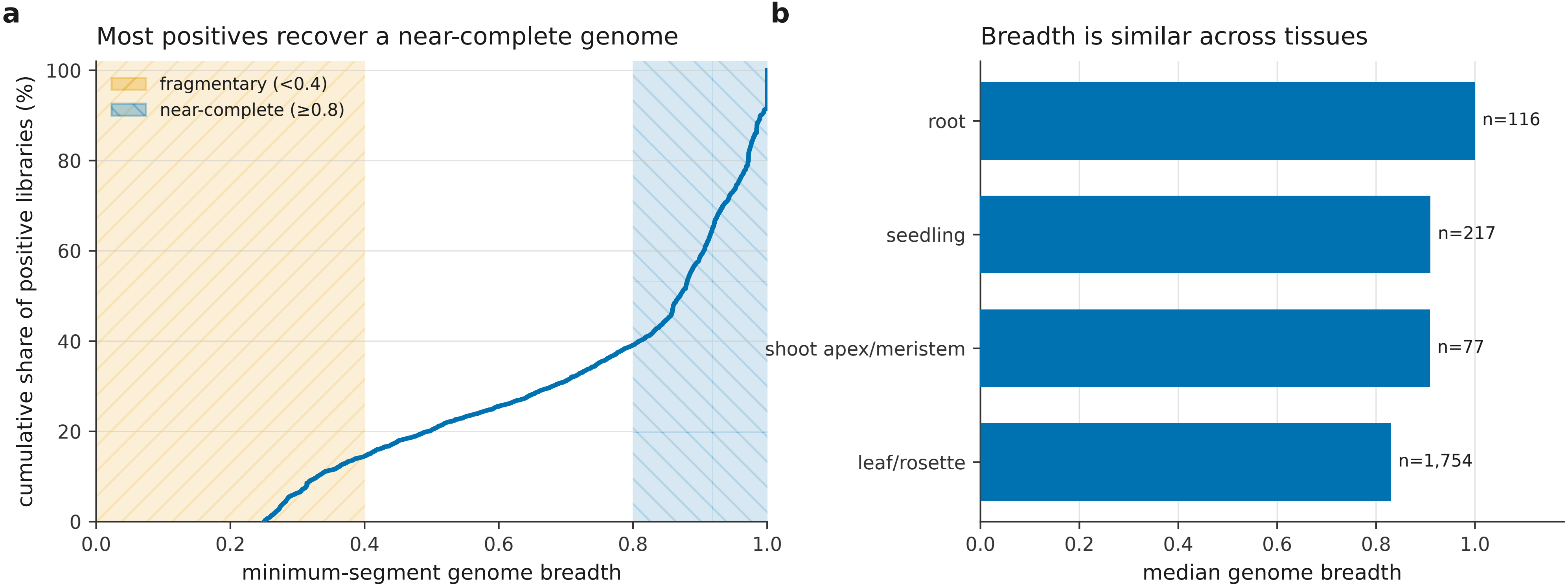

a
Most positives recover a near-complete genome
cumulative share of positive libraries (%)
100
80
60
40
20
0
fragmentary (<0.4)
near-complete (≥0.8)
0.0 0.2 0.4 0.6 0.8 1.0
minimum-segment genome breadth
b
Breadth is similar across tissues
root n=116
seedling n=217
shoot apex/meristem n=77
leaf/rosette n=1,754
0.0 0.2 0.4 0.6 0.8 1.0
median genome breadth

### Fig6_genome_breadth_titre.png

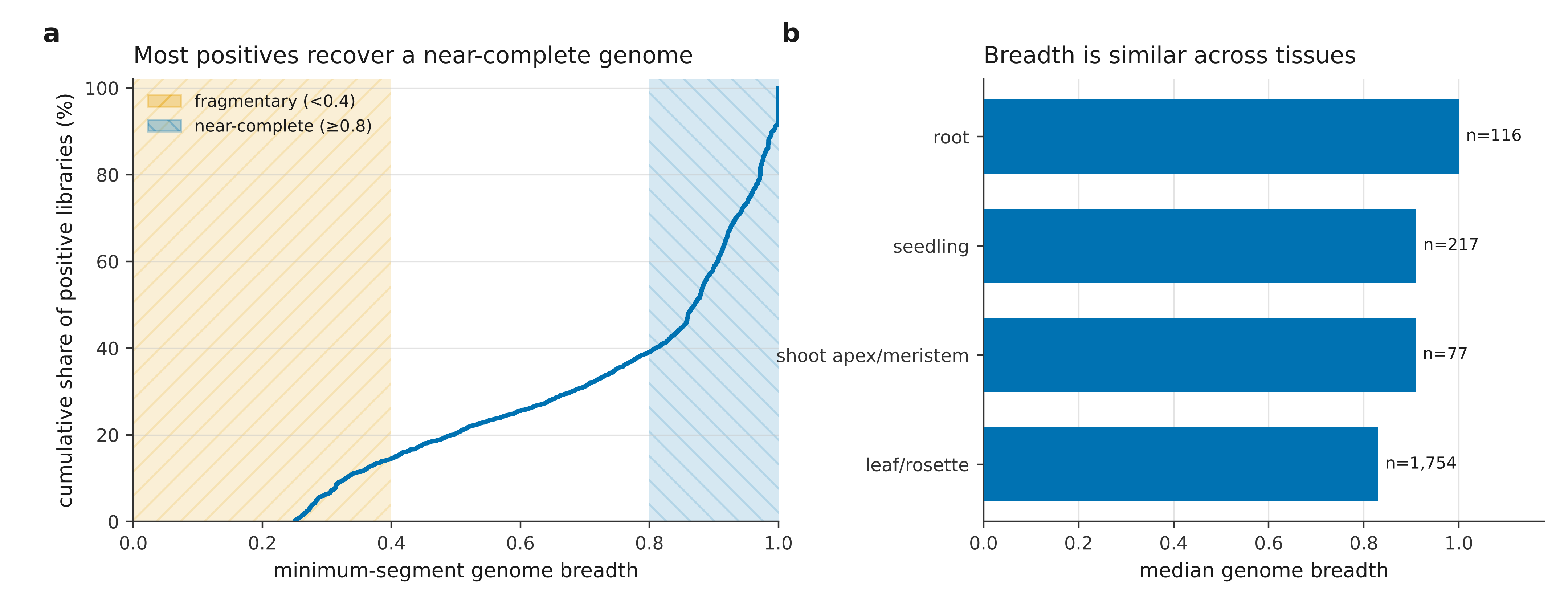

### Fig7_host_DE_metaanalysis.pdf

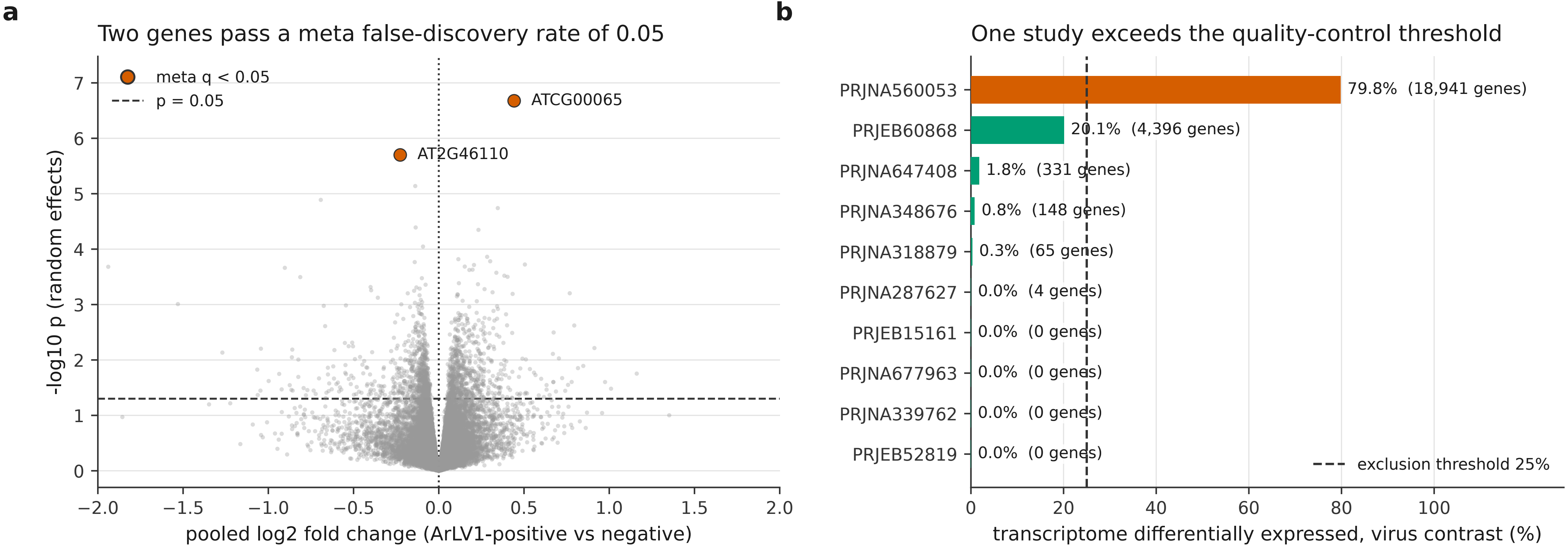

a
Two genes pass a meta false-discovery rate of 0.05
meta q < 0.05
p = 0.05
ATCG00065
AT2G46110
-log10 p (random effects)
7
6
5
4
3
2
1
0
−2.0
−1.5
−1.0
−0.5
0.0
0.5
1.0
1.5
2.0
pooled log2 fold change (ArLV1-positive vs negative)
b
One study exceeds the quality-control threshold
PRJNA560053 79.8% (18,941 genes)
PRJEB60868 20.1% (4,396 genes)
PRJNA647408 1.8% (331 genes)
PRJNA348676 0.8% (148 genes)
PRJNA318879 0.3% (65 genes)
PRJNA287627 0.0% (4 genes)
PRJEB15161 0.0% (0 genes)
PRJNA677963 0.0% (0 genes)
PRJNA339762 0.0% (0 genes)
PRJEB52819 0.0% (0 genes)
exclusion threshold 25%
0
20
40
60
80
100
transcriptome differentially expressed, virus contrast (%)

### Fig7_host_DE_metaanalysis.png

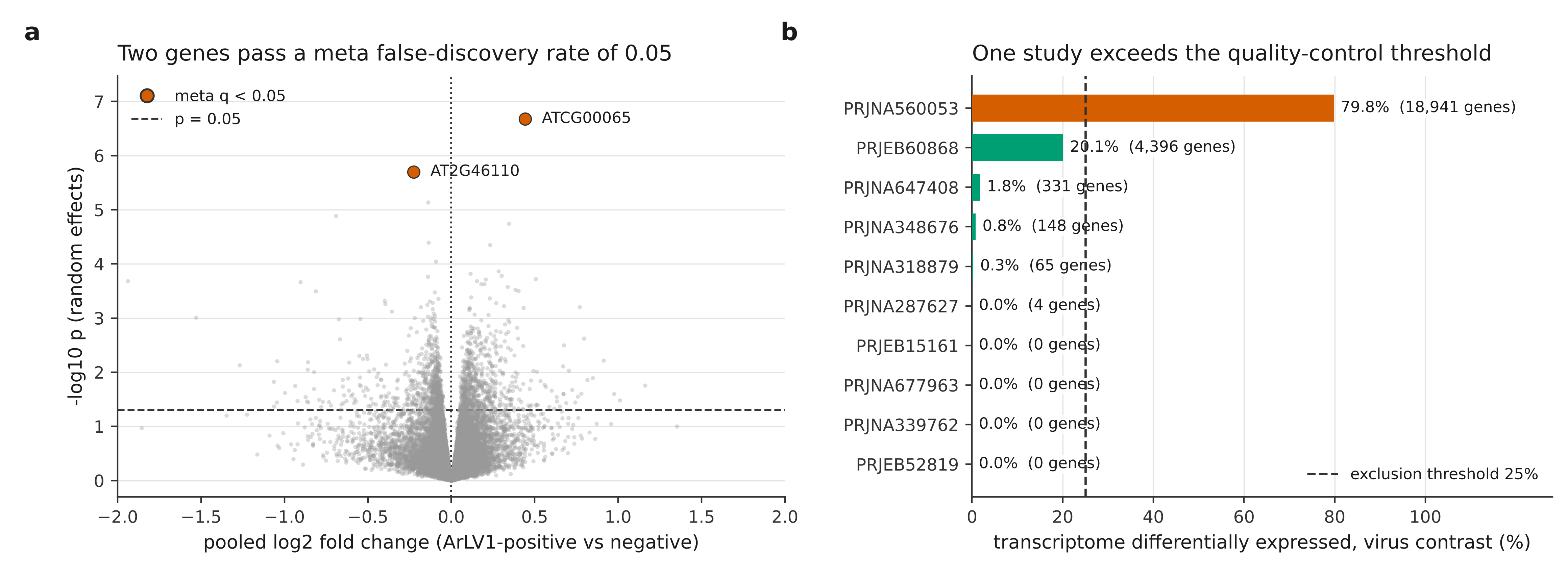

### FigS1_tropism_anatomy.pdf

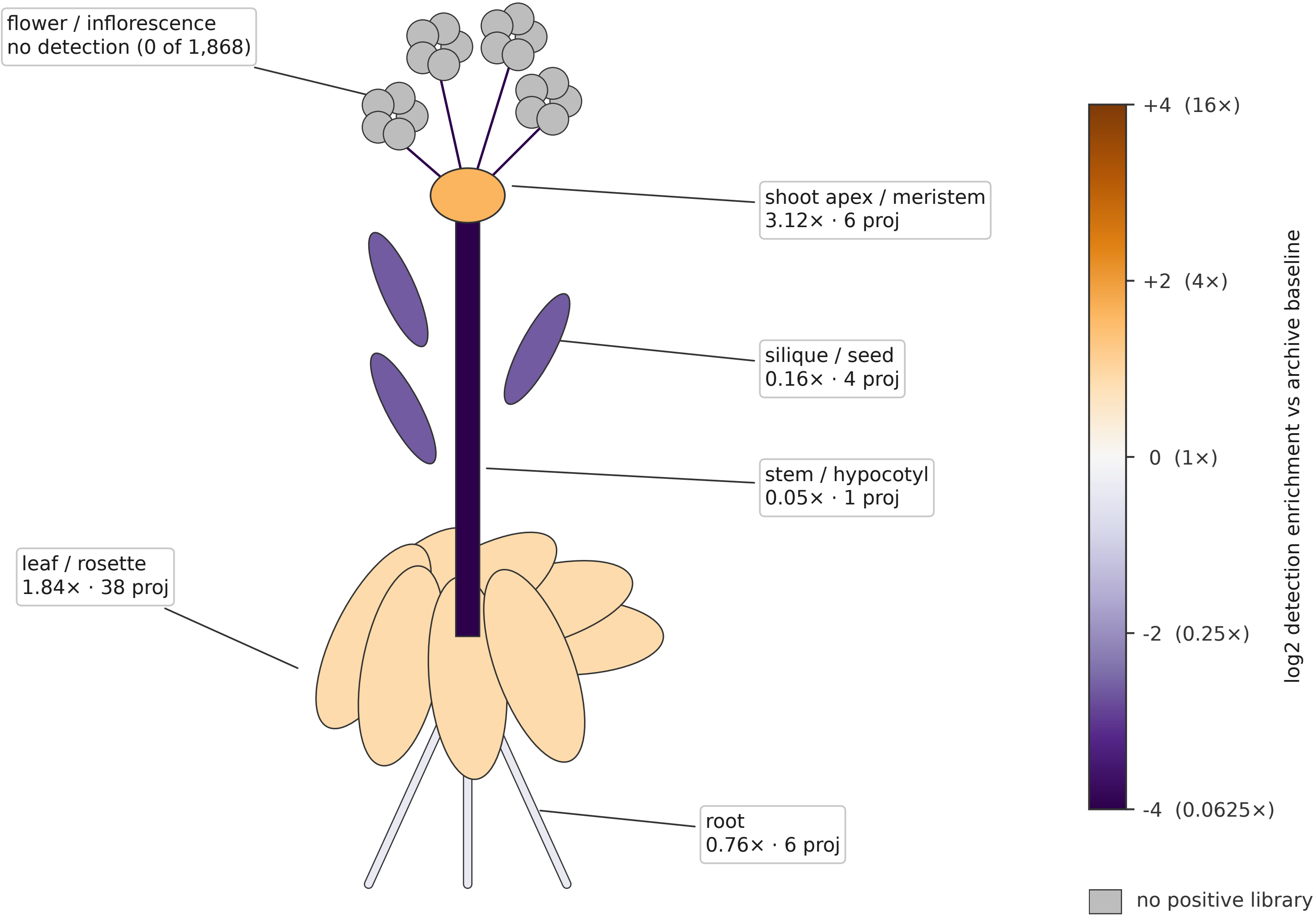

flower / inflorescence
no detection (0 of 1,868)
shoot apex / meristem
3.12× · 6 proj
silique / seed
0.16× · 4 proj
stem / hypocotyl
0.05× · 1 proj
leaf / rosette
1.84× · 38 proj
root
0.76× · 6 proj
+4 (16×)
+2 (4×)
0 (1×)
-2 (0.25×)
-4 (0.0625×)
log2 detection enrichment vs archive baseline
no positive library

### FigS1_tropism_anatomy.png

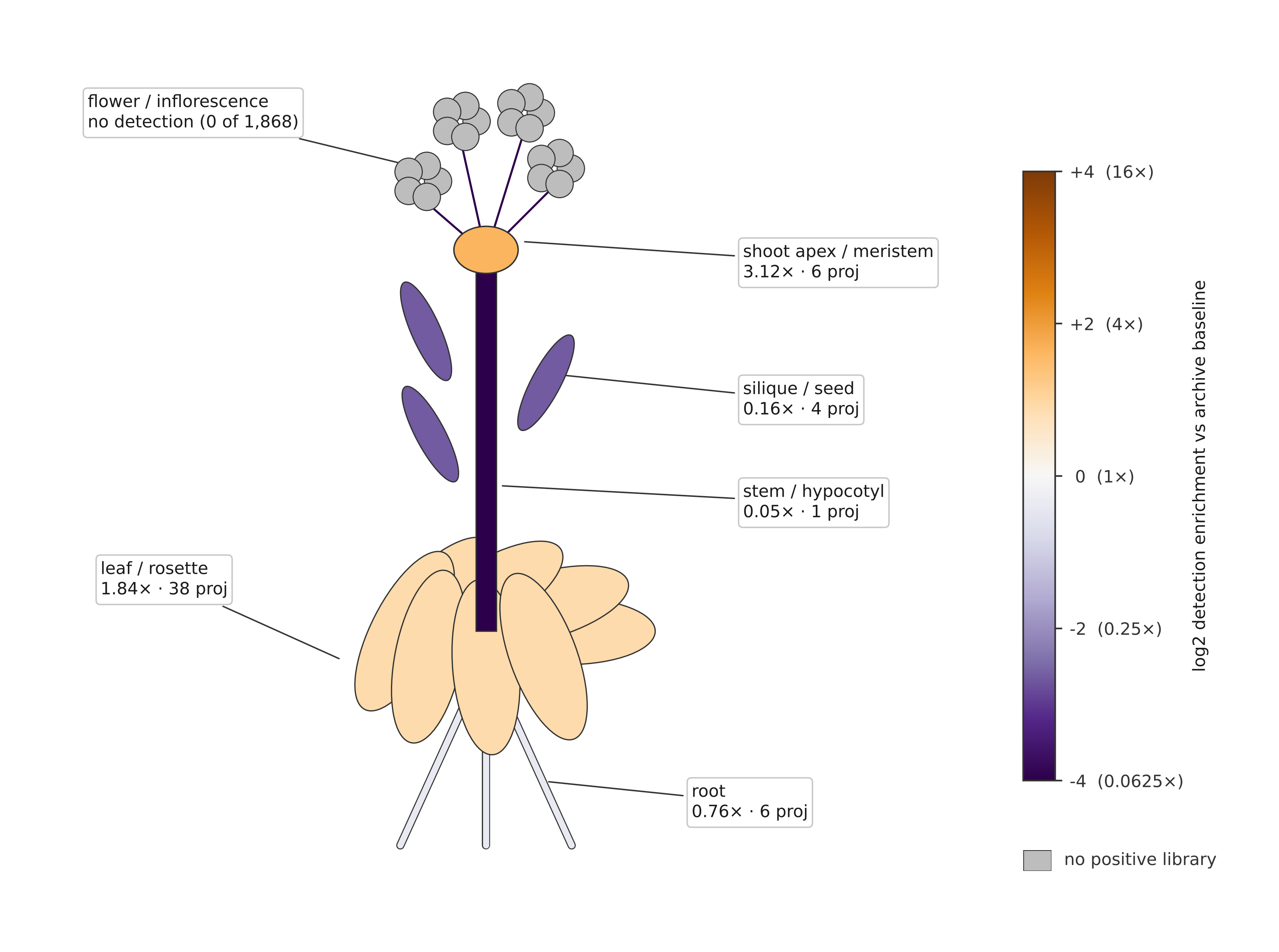

### FigS2_DE_pilot.pdf

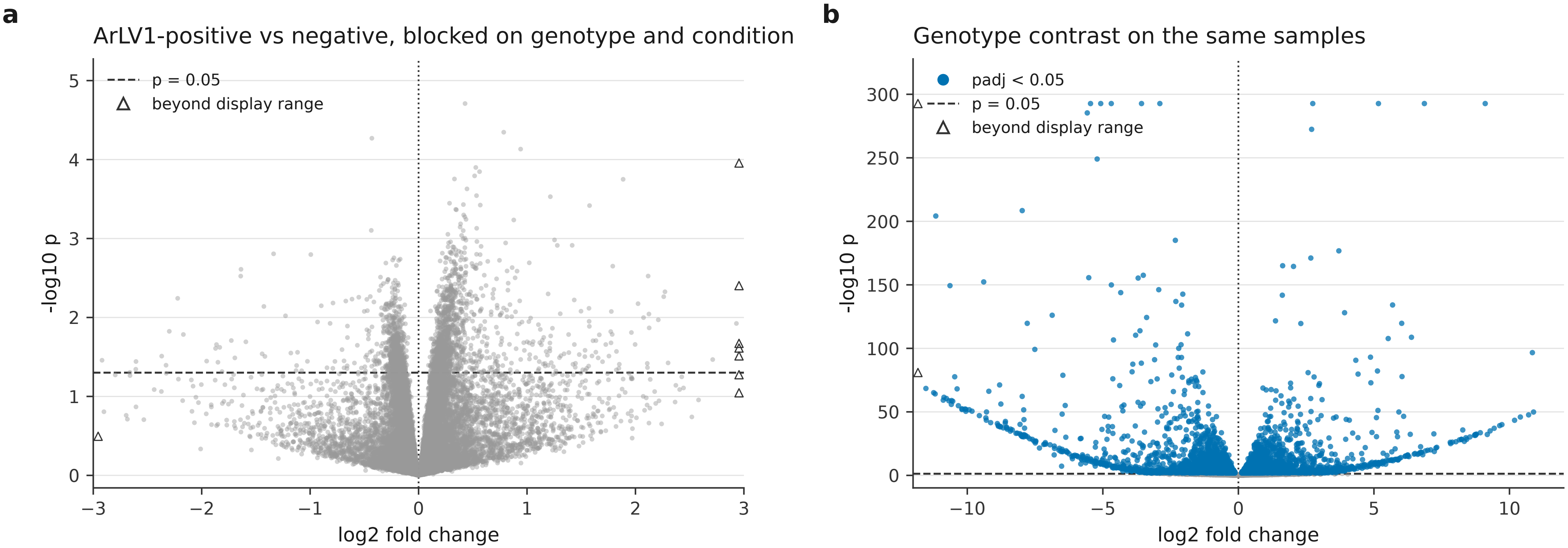

a
ArLV1-positive vs negative, blocked on genotype and condition
p = 0.05
beyond display range
-log10 p
5
4
3
2
1
0
−3
−2
−1
0
1
2
3
log2 fold change
b
Genotype contrast on the same samples
padj < 0.05
p = 0.05
beyond display range
-log10 p
300
250
200
150
100
50
0
−10
−5
0
5
10
log2 fold change

### FigS2_DE_pilot.png

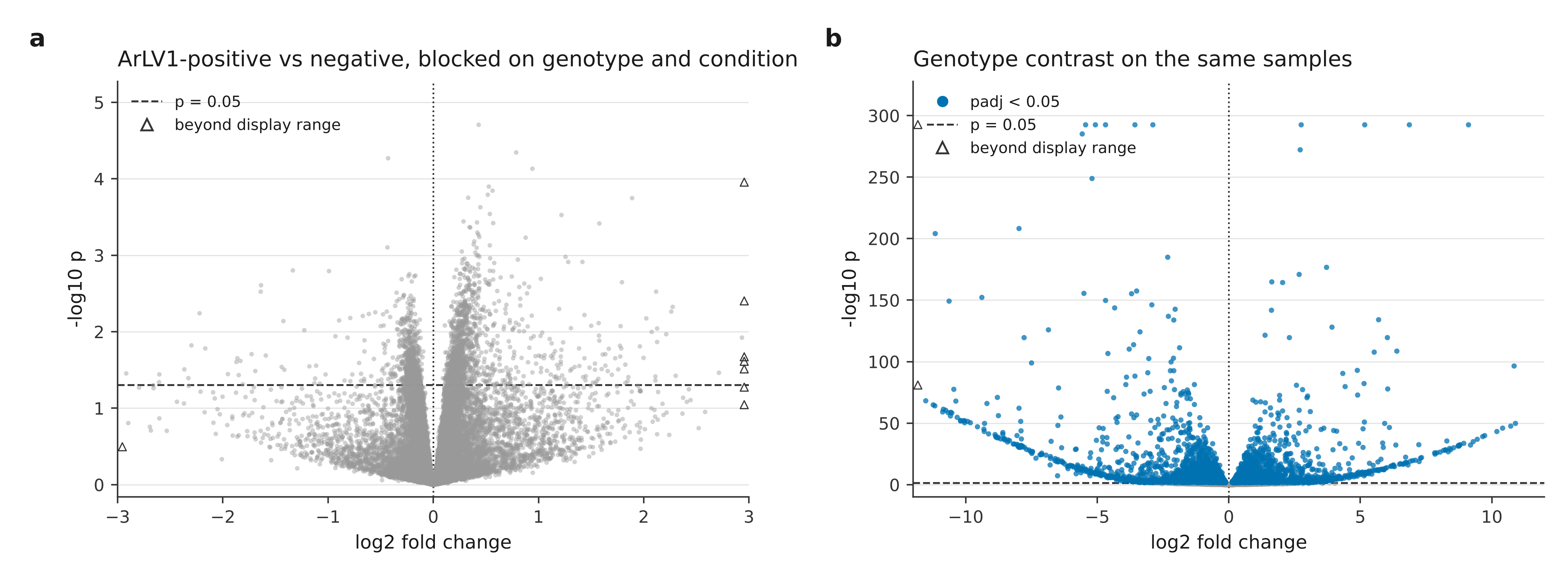
